# Transient whole-brain neural dynamics during auditory processing are associated with externalising behaviour in childhood

**DOI:** 10.64898/2026.12.29.777328

**Authors:** Jai Matharu, Duncan E. Astle, Natalia Zdorovtsova

## Abstract

1.

**Background:** Transient whole-brain dynamics can be characterised at the millisecond timescale with magnetoencephalography (MEG) as a sequence of brief, recurring brain states, yet it remains unclear how they relate to individual differences in behaviour during childhood.

**Methods:** We applied a seven-state hidden Markov model (HMM) to source-reconstructed MEG data recorded from 39 children aged 8 to 13 years during a passive auditory oddball paradigm. For each child, we measured the time spent in each state, the rate of transitions into it, the duration of its visits and the interval between them, together with the entropy rate of the state sequence. We then related these measures to externalising behaviour, our primary question, and to internalising behaviour and fluid reasoning.

**Results:** Children with higher externalising scores spent less time in, and entered less often, states defined by regionally specific patterns of activity, including left frontotemporal and occipital configurations. They spent more time in, and entered more often, two states defined by a global shift in amplitude: a globally low-amplitude state, in which they also remained for longer, and a globally high-amplitude state. In contrast, entropy rate was not associated with externalising behaviour, and no state measure was associated with internalising behaviour or fluid reasoning. Late event-related responses distinguished deviant from standard stimuli, but their amplitudes were not associated with the state measures.

**Conclusion:** These findings indicate that externalising behaviour in childhood is expressed in how time is distributed across specific whole-brain configurations, information that averaged evoked responses do not capture.

## 2. Introduction

### 2.1 Transient neural dynamics and individual differences in childhood

Whole-brain imaging methods have revealed that cognition and behaviour are supported by dynamic interactions between distributed neural networks, characterised by rapid fluctuations and oscillatory bursting (Vidaurre et al., 2017; Seedat et al., 2020). Where methods allow, these dynamics can be observed at millisecond timescales (Baker et al., 2014; Gohil et al., 2024). However, much of our understanding of brain function has relied on static or time-averaged representations, which do not capture the rapid fluctuations that may support ongoing cognition and behaviour.

This limitation is particularly relevant when investigating individual differences in childhood. Cognitive performance and behavioural regulation vary substantially between children, and these differences may relate not only to which large-scale neural systems are engaged, but also to how rapidly and flexibly activity moves between them. Functional interactions between default mode, frontoparietal and task-positive networks have been implicated in cognitive and behavioural functioning. Disruptions to coordination across these systems are also observed in neurodevelopmental conditions. For example, functional overconnectivity between default mode and task-positive networks has been reported in children with attention-deficit hyperactivity disorder (ADHD; Cortese et al., 2012). However, most of this evidence is based on time-averaged measures of functional connectivity. Characterising the temporal organisation of these systems may therefore reveal additional information about individual differences in cognition and behaviour during childhood.

### 2.2 Hidden Markov Models as measures of temporal neural organisation

Hidden Markov Modelling (HMM) provides a data-driven approach for characterising rapid changes in neural activity at a finer temporal resolution than static representations (Baker et 2 al., 2014; Vidaurre et al., 2016; Vidaurre et al., 2017; Vidaurre et al., 2018). HMMs segment observed time-series data into a dynamic sequence of discrete latent states, each characterised by a distinct pattern of brain activity and functional connectivity. Previous studies have shown that HMMs can identify spectrally distinct transient states in both resting and task MEG data (Vidaurre et al., 2016; Vidaurre et al., 2018; Quinn et al., 2018; Becker et al., 2020). Their time courses therefore provide a temporally embedded representation of how whole-brain neural configurations recur and transition over time.

The time courses of these states yield several measures of each individual’s neural dynamics. **Fractional occupancy** quantifies the proportion of time spent in each state, and the rate of **transitions** into a state indicates how often it is entered from other states. The **lifetime** of a state measures how long each visit lasts, and its **interval** measures how long elapses before it recurs. Across all states, the **entropy rate** of the state sequence summarises how predictable transitions between states are overall. In adults, the proportion of time spent in groups of states is a stable, heritable property of the individual that relates to cognitive traits (Vidaurre et al., 2017). The timely engagement of transient states also predicts performance during demanding tasks (Taghia et al., 2018). In development, the temporal stability of transient attentional networks increases between childhood and early adulthood (Brookes et al., 2018). More broadly, neural entropy has been associated with cognitive performance across several imaging modalities, although the direction of the association differs between studies (Saxe et al., 2018; Wang, 2021; Thiele et al., 2023).

These measures describe the dynamics at two levels. The entropy rate is a single summary of the whole state sequence, whereas the state-specific measures show which configurations an individual occupies, how often they enter them and how long they remain. A difference between individuals could appear at either level. A global change in the stability of dynamics would alter the entropy rate, whereas a reallocation of time from some states to others could alter the state-specific measures and leave the entropy rate largely unchanged. Measuring both allows us to test whether individual differences in behaviour and cognition relate to the overall predictability of the state sequence, to the time spent in particular states, or to both.

### 2.3 Cognition and behavioural difficulties as complementary individual-difference questions

Externalising difficulties, including hyperactivity and conduct problems, involve behaviours related to attentional and behavioural regulation, and vary continuously across children in mainstream education. Neuroimaging studies have linked these difficulties to the coordination of large-scale networks. For example, functional overconnectivity between the default mode network and task-positive networks has been reported in children with ADHD (Cortese et al., 2012). Time-resolved analyses suggest that such differences lie in the dynamics of these networks rather than in their average connectivity. Children with ADHD spend less time in states in which the default mode network is anticorrelated with task-relevant networks, and leave these states more quickly (Shappell et al., 2021). Likewise, reductions in the fluidity of dynamic connectivity in youth with ADHD are localised to the default mode network (de Lacy & Calhoun, 2019). Developmental accounts add that cortical maturation in ADHD follows the typical regional sequence but is delayed, most prominently in prefrontal cortex (Shaw et al., 2007). Other accounts emphasise unstable regulation of arousal (Hegerl & Hensch, 2014), or periodic lapses of attention when activity typical of rest intrudes upon task-related processing (Sonuga-Barke & Castellanos, 2007). Both predict differences in how activity moves between whole-brain configurations over time. Most of this evidence, however, comes from fMRI, which resolves dynamics over seconds; whether comparable differences appear at the millisecond timescale of electrophysiology, and in a dimensional rather than clinical sample, remains to be established.

Two further individual-difference measures allow us to test the specificity of any association. Internalising difficulties, which comprise emotional and peer-related problems, share variance with externalising difficulties through a general psychopathology factor (Caspi et al., 2014). A neural measure that indexed this shared liability would therefore relate to both composites, whereas one that indexed processes specific to externalising behaviour would not. Fluid reasoning provides a test of whether any association reflects general cognitive ability, given previous reports linking state dynamics and neural entropy to cognitive performance (Vidaurre et al., 2017; Taghia et al., 2018; Saxe et al., 2018).

### 2.4 Auditory oddball processing and conventional event-related measures

The present study investigates these questions during a passive auditory oddball paradigm in children aged 8 to 13 years. Auditory oddball paradigms consist of repetitive standard stimuli interrupted by infrequent deviant stimuli. Although participants are not required to respond, the paradigm evokes rapid neural responses to changes in the auditory sequence, and is therefore well suited to the temporal resolution of MEG. Because the HMM can be inferred from continuous recordings without reference to stimulus timing (Quinn et al., 2018), the same data also permit characterisation of transient whole-brain dynamics across the entire recording. Compared with rest, the passive task also provides a more constrained and engaging experimental context, which may reduce variability in arousal and movement between children.

The auditory oddball paradigm permits comparison with established event-related measures. Mismatch negativity and P3 effects are commonly observed when neural responses to standard and deviant stimuli are compared. The mismatch negativity is elicited by violations of acoustic regularities, and has been interpreted as a marker of sensory change detection or prediction error within a perceptual model (Sussman & Winkler, 2001; Näätänen et al., 2007; Garrido et al., 2009). The P3 is a later component, associated with attentional processing, working memory updating and semantic processing (Donchin & Coles, 1988; Nieuwenhuis et al., 2011; Kenemans & Kähkönen, 2011). Both have been investigated as markers of individual differences. Attenuated mismatch effects have been reported in developmental language disorders and in individuals at increased risk of psychosis, and reduced P3 effects have been associated with externalising difficulties and ADHD (Aleksandrov et al., 2005; Kujala et al., 2007; Näätänen et al., 2019; Polich, 2012). However, differences in mismatch responses between children with and without ADHD have been small and inconsistent across studies (Cheng et al., 2016). In the present paradigm, the three stimuli were acoustically identical until their final phoneme. Responses distinguishing standards from deviants were therefore expected late relative to stimulus onset, and we characterised them by contrast and latency rather than assuming the timing of particular components.

Evoked responses and HMM states describe different aspects of the same recording. Evoked responses average activity time-locked to stimuli, whereas much of the trial-to-trial variability in sensory responses arises from ongoing activity (Arieli et al., 1996), which the HMM retains. Relating the two allows us to test whether averaged event-related responses and transient whole-brain dynamics capture overlapping individual differences or distinct information.

### 2.5 The current study

In the present study, we applied an HMM to passive auditory oddball MEG data from children aged 8 to 13 years to characterise transient whole-brain states and their temporal organisation. We measured the time spent in each state, the rate of transitions into it, the duration of its visits and the interval between them, together with the entropy rate of the state sequence. We then addressed three questions. First, as our primary question, we tested whether these measures were associated with externalising behaviour. Second, to test specificity, we asked whether the same measures were associated with internalising behaviour and with fluid reasoning. Third, we identified the event-related responses that distinguished standard from deviant stimuli, and tested whether their amplitudes were associated with the same state measures. This design allowed us to examine whether individual differences in externalising behaviour relate to the overall predictability of whole-brain dynamics or to the time spent in particular states, and whether this information is shared with conventional event-related responses.

## 3. Methods

All analysis code is available at https://github.com/jai-matharu/HMM-Oddball-Dynamics.

### 3.1 Participant sample

Fifty-two children aged 8 to 13 years completed an identical MEG protocol at the MRC Cognition and Brain Sciences Unit. All of them took part in one of two ongoing studies at the Unit: the Resilience in Education and Development (RED) study (n = 46) or the Centre for Attention, Learning, and Memory (CALM) cohort (n = 6). The Cambridge Psychology Research Ethics Committee approved the RED study (PRE.2017.102), and an NHS Research Ethics Committee approved the CALM study (22/WM/0082). We analysed anonymised, de-identified data only.

We excluded participants at two points in the analysis. During preprocessing, we excluded 11 children because more than 60% of their recording was classified as bad segments. We set this threshold ourselves; it was not taken from prior work. We excluded one further child because the co-registration of their MEG and structural data failed. This left 40 children with fully preprocessed data. Before fitting the HMM reported here, we excluded one more child. In a preliminary model fitted to all 40 participants, this child spent 65.1% of their recording in a single state and supplied 50.0% of that state’s occupancy across the whole sample. The final sample thus comprised 39 children (mean age = 10.1 years, SD = 1.2; 18 boys). We used these same 39 children for every HMM, event-related and individual-difference analysis. See Supplementary Section S1 for a sample attrition chart representing this process of exclusion.

### 3.2 Cognitive and behavioural measures

#### 3.2.1 Fluid reasoning

Fluid reasoning ability was assessed using the Matrix Reasoning subtest of the Wechsler Abbreviated Scale of Intelligence, Second Edition (WASI-II; Wechsler, 2011). Participants were presented with incomplete matrices of images and asked to select, from four response options, the image that completed the matrix. Items increased progressively in difficulty and testing was discontinued following three consecutive incorrect responses. Raw scores were converted to age-standardised T-scores.

#### 3.2.2 Internalising and externalising behaviours

We derived measures of internalising and externalising behaviours using the parent-reported Strengths and Difficulties Questionnaire (SDQ; Goodman, 1997). The SDQ contains 25 items rated as “Not True”, “Somewhat True” or “Certainly True”, based on the child’s behaviour during the preceding six months. These items generate five scales measuring Hyperactivity, Conduct Problems, Emotional Symptoms, Peer Problems and Prosocial Behaviour.

Four of these scales are combined to form the standard Internalising and Externalising composite scores. Hyperactivity and Conduct Problems are summed to derive the Externalising score, while Emotional Symptoms and Peer Problems are summed to derive the Internalising score. These two composite measures were used as the primary behavioural outcomes in the present study.

#### 3.2.3 Sample characteristics

Summary statistics for the cognitive and behavioural measures are shown in Table 1.

**Table 1.**
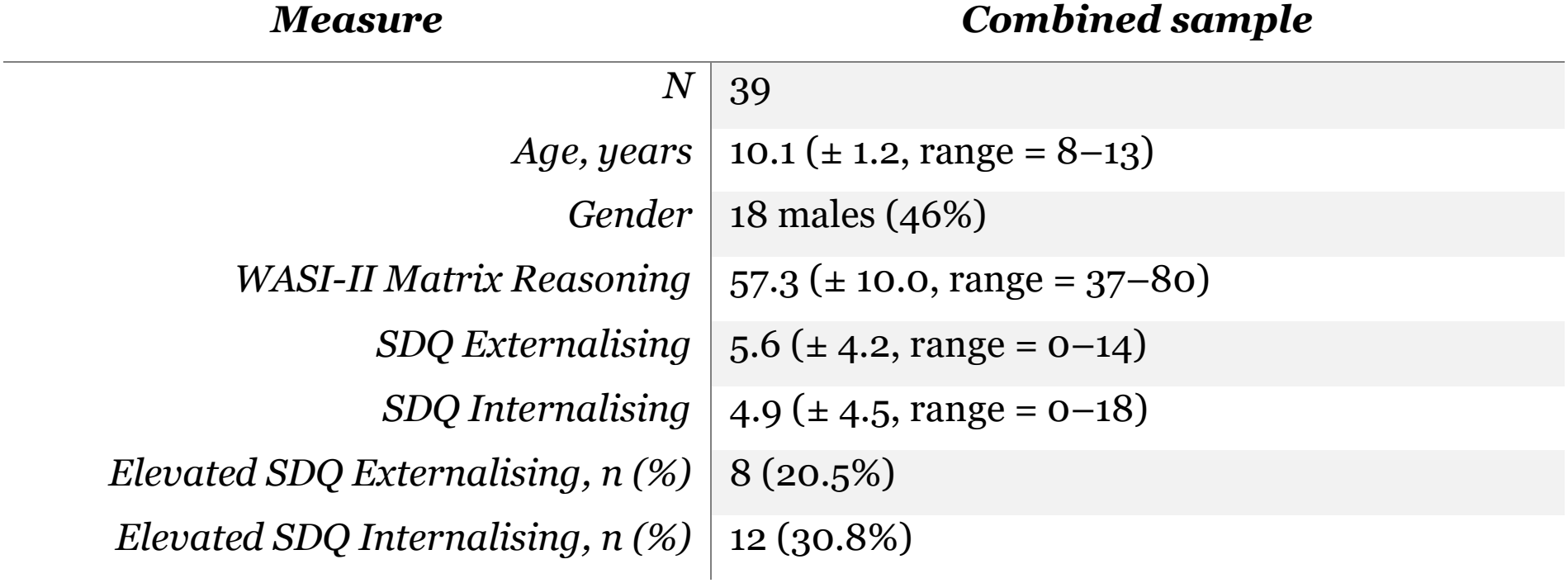
Summary statistics for participant characteristics and cognitive and behavioural measures.

| ***Measure*** | ***Combined sample*** |
|---|---|
| *N* | 39 |
| *Age, years* | 10.1 (± 1.2, range = 8–13) |
| *Gender* | 18 males (46%) |
| *WASI-II Matrix Reasoning* | 57.3 (± 10.0, range = 37–80) |
| *SDQ Externalising* | 5.6 (± 4.2, range = 0–14) |
| *SDQ Internalising* | 4.9 (± 4.5, range = 0–18) |
| *Elevated SDQ Externalising, n (%)* | 8 (20.5%) |
| *Elevated SDQ Internalising, n (%)* | 12 (30.8%) |

### 3.3 MEG data acquisition

MEG data were acquired using a 306-channel whole-head VectorView MEG system (Elekta Neuromag, Helsinki, Finland), comprising 102 magnetometers and 204 orthogonal planar gradiometers. Data were sampled at 1 kHz. Before acquisition, a three-dimensional digitiser recorded the positions of five head-position indicator coils and approximately 200 additional scalp points. These measurements were used to monitor head position and support subsequent co-registration with structural MRI data. Cardiac activity was recorded using electrocardiogram electrodes attached to the wrists, while horizontal and vertical electrooculograms recorded eye movements.

Auditory stimuli were delivered through in-ear earpieces connected by plastic tubing to a speaker and amplifier located outside the magnetically shielded room. This minimised electrical interference from audio production and amplification.

### 3.4 Passive auditory oddball paradigm

During the MEG recording, participants underwent a passive auditory oddball paradigm containing three auditory stimuli: a frequent pseudoword standard, “boak”; a real-word deviant, “boat”; and a pseudoword deviant, “boap”. Stimuli were presented in a ratio of 6:1:1. The paradigm began with 10 consecutive standard stimuli to establish the frequent auditory regularity. There were 1,200 trials in total, comprising 900 standard trials, 150 word-deviant trials and 150 pseudoword-deviant trials. The interstimulus interval was 800 ms from the offset of one stimulus to the onset of the next. Stimuli were adapted from Hawkins et al. (2015). All three stimuli contained the identical initial sequence /boʊ/, which was cross-spliced onto the final stop consonants /k/, /t/ or /p/. This ensured that the stimuli remained acoustically identical until the final phoneme, which formed the disambiguation point. Participants watched a silent cartoon without visible speech movements during the recording to reduce movement and maintain engagement without introducing visual speech information (Sams et al., 1991). Participants were not required to make an explicit behavioural response to the auditory stimuli.

### 3.5 Structural MRI acquisition

Structural T1-weighted MRI data were available for 33 participants and were acquired using a Siemens 3T Prisma scanner. Images were collected using a magnetisation-prepared rapid acquisition gradient echo sequence with 1 mm isotropic resolution, an echo time of 2.98 ms and a repetition time of 2,250 ms.

For the six participants without structural MRI data, an asymmetric NIHPD Objective 1 anatomical template designed for children aged 7.5 to 13.5 years was used (Fonov et al., 2011).

### 3.6 MEG preprocessing

We applied the same sensor-space preprocessing to every recording before the hidden Markov model (HMM) and event-related analyses diverged (Figure 1). To suppress environmental interference and compensate for head movement, we first applied temporal signal space separation (tSSS; Taulu & Simola, 2006). We ran tSSS with MaxFilter 2.2.12 (Elekta Neuromag), called through RED Tools, a set of Python functions for processing these recordings (https://github.com/u01ai11/RED_Rest). Specifically, we used a 10 s buffer with a subspace correlation limit of 0.98, an expansion origin of (0, 0, 45) mm in head coordinates, internal and external expansion orders of 8 and 3, automatic detection of bad channels, and movement compensation based on the head position indicator coils. MaxFilter also transformed each recording to a common default head position; this aligned the sensor arrays across participants.

**Figure 1.**
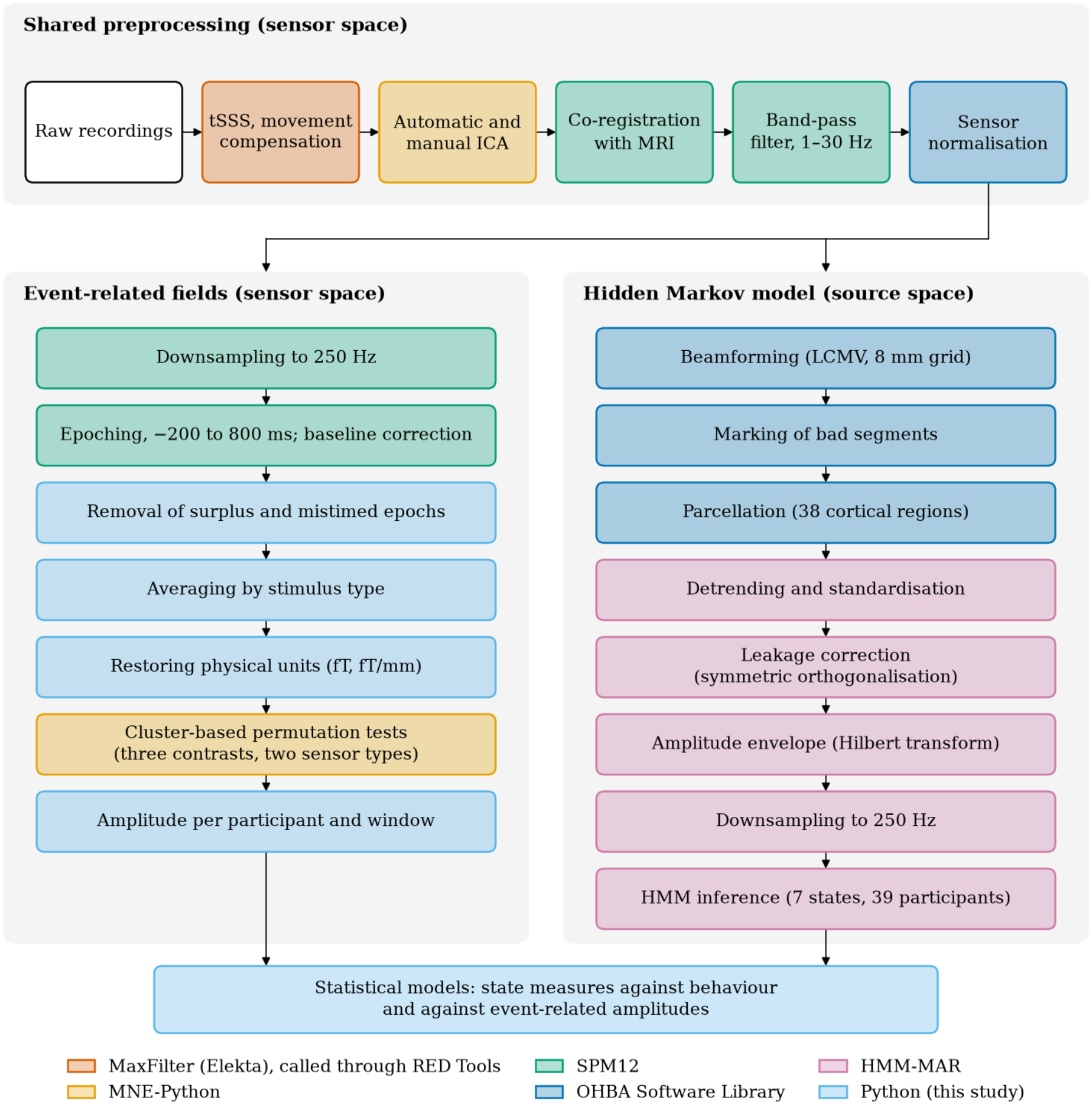
MEG preprocessing and analysis pipeline. Both analyses shared the sensor-space preprocessing: tSSS with movement compensation (MaxFilter, called through RED Tools), automatic and manual ICA (MNE-Python), band-pass filtering at 1-30 Hz (SPM12) and sensor normalisation (OHBA Software Library). The HMM branch proceeded through co-registration (SPM12), beamforming, marking of bad segments and parcellation into 38 cortical regions (OHBA Software Library), and amplitude envelopes and HMM inference (HMM-MAR; Vidaurre et al., 2016). The event-related branch remained in sensor space: epoching (SPM12), removal of surplus and mistimed epochs, averaging and restoration of physical units (Python), cluster-based permutation tests (MNE-Python; Maris & Oostenveld, 2007), and each participant’s amplitude in each window. Both branches fed the statistical models. Colours indicate the software used at each stage.

We then removed ocular and cardiac artefacts with independent component analysis (ICA) in MNE-Python (Gramfort et al., 2013), in two passes. In the first, automatic pass, we high-pass filtered each recording at 0.1 Hz and applied a 50 Hz notch filter. We then decomposed the data into 25 components with FastICA (Hyvärinen, 1999). Finally, we removed up to three components that correlated with the electrooculogram (absolute correlation of at least 0.2) and up to three components that MNE’s automatic procedure identified as cardiac. In the second, manual pass, we decomposed the cleaned recording into 25 further components and inspected the topography, time course and spectrum of each. We removed any remaining ocular and cardiac components, together with components dominated by 50 Hz line noise.

Finally, we converted the cleaned recordings to SPM12 format (Penny et al., 2011) and band-pass filtered them between 1 and 30 Hz, the frequency range used in both analyses. We marked segments that still contained artefacts by visual inspection of the continuous recordings in OSLview, part of the OHBA Software Library. We excluded recordings in which more than 60% of the data had been marked as bad. From this point, the two analyses followed separate pipelines. For the HMM, we co-registered each recording to the participant’s anatomy and reconstructed activity in source space. For the event-related fields, we remained in sensor space, where we epoched and averaged the data by stimulus type.

### 3.7 HMM preprocessing and source reconstruction

To estimate the cortical sources of the recorded fields, we first co-registered each participant’s MEG data to their structural MRI in SPM12 (Penny et al., 2011). We aligned the digitised scalp points to the scalp surface with an iterative closest-point algorithm. For the six participants without a structural scan, we used the age-appropriate NIHPD template. We then modelled the head as a single homogeneous sphere (Mosher et al., 1999).

We estimated source activity with a linearly constrained minimum variance (LCMV) beamformer (Van Veen et al., 1997; Woolrich et al., 2011), implemented in the OHBA Software Library. Because magnetometers and gradiometers measure in different units, we first normalised each sensor type by the square root of the mean eigenvalue of its covariance matrix, which allowed the beamformer to combine both types. We computed the data covariance over the whole recording and regularised it by keeping its first 50 principal components. We then estimated scalar, weight-normalised activity at 3,559 locations on an 8 mm grid in MNI space.

We then reduced these estimates to 38 cortical regions, using a binarised parcellation in which each voxel belongs to one region (Quinn et al., 2018). This reduction was needed because the effective rank of source-space MEG data is approximately 60-70 dimensions. Leakage correction requires the number of regions to stay below that rank (Quinn et al., 2018; Farahibozorg et al., 2018). We summarised each region by the first principal component of the time courses of its voxels.

Finally, we prepared the 38 regional time courses with the HMM-MAR toolbox (Vidaurre et al., 2016). We removed linear trends and standardised each participant’s time courses to zero mean and unit variance. We then corrected signal leakage between regions with symmetric multivariate orthogonalisation (Colclough et al., 2015). We computed the amplitude envelope of each time course as the magnitude of its analytic signal, obtained by the Hilbert transform, and downsampled the envelopes to 250 Hz. Before inference, we standardised each participant’s envelopes to zero mean and unit variance.

### 3.8 Hidden Markov Model

A multivariate Gaussian Hidden Markov Model was fitted to the concatenated MEG time courses using the HMM-MAR toolbox (Vidaurre et al., 2016). HMMs represent time-series data as a sequence of discrete, mutually exclusive latent states that recur throughout the recording. Each state was characterised by a distinct mean activation vector and covariance matrix.

For each state k, the mean vector μₖ represented the average activation across parcels, while the covariance matrix Σₖ represented relationships between parcels while that state was active. The multivariate Gaussian model can therefore be considered a multivariate autoregressive model of order zero, with state segmentation based on instantaneous patterns of activation and covariance.

The HMM was estimated at the group level using concatenated data from all participants. The state distributions were therefore shared across participants, while the probability of each state being active at each time point was estimated for each participant. Individual state time courses and temporal properties were subsequently derived from these probabilities.

The Markov property assumes that the probability of the state at time *t* depends only on the state active at time *t*-1. The model therefore estimated both state activation probabilities and transition probabilities between pairs of states.

### 3.9 Model specification and selection

The HMM requires the number of states, *K*, to be fixed before inference, and no criterion identifies a single correct value for neural data. Free energy, the quantity that variational inference minimises, balances the fit of the model against its complexity; in MEG data, however, free energy typically keeps improving as states are added (Baker et al., 2014). The choice of *K* therefore sets how finely the model divides brain activity, rather than recovering a ‘true’ number of states. To measure this dependence in the present data, we fitted the model with 4 to 14 states to the same 39 participants with identical options (Supplementary Table S2). We fixed *K* at seven in advance. This lies within the range used in previous amplitude-envelope HMMs of MEG data, which used eight states both for resting-state activity in adults (Baker et al., 2014) and for developmental change from childhood to early adulthood (Brookes et al., 2018). Variational inference can also reach different solutions from different starting points (Vidaurre et al., 2019; Alonso & Vidaurre, 2023). We therefore ran the seven-state inference six times with different random seeds and analysed the run with the lowest free energy, a rule we fixed before any fit was run; the Supplementary Materials report how consistently each state recurred across the six runs.

### 3.10 HMM temporal measures

From the fitted model, we derived measures of how each participant moved through the seven states. The model describes each participant’s sequence of states in two ways. The first is the posterior probability of each state at each time point, together with the joint probability of each pair of states at consecutive time points. The second is the Viterbi path, the single most probable sequence of states, which assigns every time point to one state. We derived the measures of time spent in and moving between states from the probabilities, and the measures of visit duration from the Viterbi path.

For each participant, we summed the joint probabilities of consecutive states over the whole recording and normalised each row of the resulting matrix. This gave a transition probability matrix P, whose entry Pᵢⱼ is the probability that state i at one time point is followed by state j at the next. Three measures came from this matrix. First, fractional occupancy, the proportion of time a participant spent in each state, was the stationary distribution π of P: the long-run proportion of time in each state that the matrix implies. It agreed closely with the proportion of time points assigned to each state on the Viterbi path (r > 0.999; largest absolute difference 0.004). Second, transitions into a state were the column sums of P, ∑ᵢ Pᵢⱼ: the total probability of entering state j from any state, including from j itself. This gives one measure per state rather than one for each of the 49 pairs of states, which our sample size of 39 participants cannot support estimating jointly. Because each row of P sums to one, the seven column sums total seven for every participant. Third, the entropy rate, H = −∑ᵢ πᵢ ∑ⱼ Pᵢⱼ log Pᵢⱼ, measures the average uncertainty about the next state given the current one (Cover & Thomas, 2006). We multiplied it by the sampling rate of 250 Hz to express it in nats per second. For this measure, higher values denote a less predictable sequence of states.

From the Viterbi path, we computed two durations. A lifetime is the time a participant remained in a state before leaving it. An interval is the time from the end of one visit to a state to the start of the next visit to the same state. We applied no minimum duration, so that no free parameter entered either definition, and converted durations to milliseconds, one sample being 4 ms. Each participant contributed the mean of their own lifetimes and intervals for each state. Every participant visited every state, so there were no missing values.

Two further measures were used to summarise the data. The switching rate, the number of changes of state per second on the Viterbi path, correlated almost perfectly with the entropy rate across participants (*r* = 0.996). We therefore only tested the entropy rate and report the switching rate as a consistency check. Maximum fractional occupancy, the largest of a participant’s seven occupancies, shows how far one state dominates a participant’s time course—we chose to report this descriptively without including it in any of our main analyses.

### 3.11 Event-related field analysis

To relate the HMM measures to conventional evoked responses, we analysed event-related fields in sensor space. We downsampled the filtered recordings to 250 Hz and epoched them in SPM12 from 200 ms before to 800 ms after stimulus onset, correcting each epoch to its mean over the 200 ms before onset.

We then tested where and when the responses to the three stimulus types differed. For each participant, we computed three difference waves: standard (“boak”) minus word deviant (“boat”), standard minus pseudoword deviant (“boap”), and word deviant minus pseudoword. We tested each difference wave against zero with a two-tailed cluster-based permutation test (Maris & Oostenveld, 2007) in MNE-Python (Gramfort et al., 2013), separately for magnetometers and gradiometers, which gave six tests. Each test spanned 0 to 800 ms and formed clusters from adjacent sensors and time points at which |*t*| was at least 2.0244, the two-tailed critical value at p = .05 with 38 degrees of freedom. The test summarised each cluster by its mass, the sum of its t values, and compared that mass with a null distribution built from 10,000 random sign flips of the participants’ difference waves. We corrected the smallest cluster p value of each test across the six tests by the Benjamini-Hochberg procedure (Benjamini & Hochberg, 1995). Within each test that survived correction, every cluster with *p* < .05 defined a response window, and we kept clusters of opposite polarity as separate windows. We fixed all of these choices before running any test.

Finally, we derived one amplitude per participant for each window: the mean of the participant’s difference wave over the sensors and time points of that window’s cluster. These amplitudes entered the statistical models in place of the behavioural measures.

### 3.12 Statistical analysis

We addressed three individual-difference questions with the same set of models. Our primary question was whether externalising behaviour was related to brain dynamics. Internalising behaviour’s relationship to the HMM measures served as a test of specificity, and fluid reasoning was included as a third question. For each question, the individual-difference measure was, respectively, the SDQ Externalising score, the SDQ Internalising score, or the WASI-II Matrix Reasoning *T*-score.

#### 3.12.1 Models of the state measures

The four state measures (fractional occupancy, transitions into a state, lifetime and interval) each take one value per state per participant, so each participant contributes seven related values to each measure. Rather than fitting a separate model to each state, we fitted one model per measure in which state is a within-participant factor and each state has its own slope on the individual-difference measure. For participant *p* in state *k*, the state measure y*ₚₖ* was modelled as

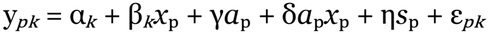

where *x*ₚ is the participant’s individual-difference score, *a*ₚ their age and *s*ₚ their sex. Each state has its own intercept α*ₖ* and its own slope β*ₖ*, which is the quantity of interest: the change in the state measure per unit of the individual-difference score. The age term γ, the sex term η and the interaction δ between age and the individual-difference score adjust every slope for age and sex. We mean-centred the individual-difference score and age before forming their product, so each β*ₖ* is the association at the sample’s mean age. We fitted each model by ordinary least squares with standard errors clustered by participant. This accounts for the correlation among a participant’s seven values without imposing a random-effects structure (Liang & Zeger, 1986; Cameron & Miller, 2015). The entropy rate takes one value per participant, so we modelled it with the same predictors in a single-level model. Its three terms of interest were the individual-difference score, age, and their interaction.

Two of the four measures are constrained by construction. A participant’s seven occupancies sum to one, and their seven transitions into a state sum to seven. For these two measures, the seven state slopes therefore sum to zero; time spent in one state is necessarily time not spent in another (Aitchison, 1986). Thus, we read the slopes for occupancy and transitions as a pattern across states, which shows where time shifts as the individual-difference score changes, rather than as seven independent effects.

#### 3.12.2 Differences between states

To compare the states with one another, we tested the state intercepts of the externalising models, which give each state’s mean at the sample’s mean externalising score and age. An omnibus Wald test with participant-clustered standard errors tested whether the seven intercepts were equal. Pairwise contrasts tested each of the 21 pairs of states, with Benjamini-Hochberg correction across the pairs of each measure. We based inference on 10,000 permutations, in each of which we shuffled every participant’s seven values among the states (Winkler et al., 2014).

#### 3.12.3 Permutation inference

The residuals of every model departed markedly from normality (Shapiro-Wilk *W* = 0.46 to 0.94; Shapiro & Wilk, 1965). We therefore based inference on permutation rather than on parametric distributions (Anderson & Robinson, 2001; Winkler et al., 2014). On each of 10,000 permutations, we shuffled the individual-difference scores across participants, kept each participant’s seven rows together, and refitted every model to the same shuffled data. This preserved the dependence among the terms under the null hypothesis. The test statistic was each term’s *t* value with clustered standard errors. The two-sided *p* value was the proportion of permutations in which |*t*| equalled or exceeded the observed value, counting the observed data as one permutation, so the smallest attainable *p* is 0.0001. For the age term of the entropy model, we permuted age instead.

#### 3.12.4 Correction for multiple comparisons

Each question formed one family of 31 terms: the 28 state slopes (four measures by seven states) and the three entropy rate terms. Within each family, we controlled the false discovery rate at .05 with the Benjamini-Hochberg procedure (Benjamini & Hochberg, 1995), and we report these adjusted *p* values as the primary result. Because the 31 statistics are strongly dependent, we also report Westfall-Young step-down adjusted *p* values, which take that dependence into account through the maximum |*t*| across terms in each permutation (Westfall & Young, 1993). These cover the 30 terms tested on the same permutations; the age term of the entropy model, tested on permutations of age, has a Benjamini-Hochberg value only. The switching rate and maximum fractional occupancy were reported outside every family.

#### 3.12.5 Event-related amplitudes and the state measures

To test whether the conventional evoked responses related to the state measures, we entered each participant’s amplitude in each response window in place of the individual-difference score, with the same models and permutation inference. The windows measure one response and together answer one question, so we corrected all 155 terms (five windows by 31 terms) as a single family (Luck & Gaspelin, 2017).

#### 3.12.6 Sensitivity analyses

We tested whether the conclusions depended on how the correction family was defined. To that end, we repeated the correction within each measure separately, with families of seven state terms and of three entropy rate terms, and across the three questions pooled, with a family of 93 terms. Before examining any results, we also specified a repetition of every analysis without the participant with the most extreme subject-level profile, whose maximum fractional occupancy (0.681) lay 4.72 SD above the sample mean.

#### 3.12.7 Exploratory analyses

We analysed equivalised household income, subjective socioeconomic status and the SDQ Prosocial Behaviour scale with the same models, each as its own family of 31 terms, and report them as exploratory. Household income was missing for 9 participants and subjective status for 7; in both cases, the sample median had replaced the missing values. Substituting a single median value reduces a predictor’s variance and attenuates its slope (Little & Rubin, 2019). We therefore accompanied each socioeconomic analysis with an analysis of complete cases only.

## 4. Results

### 4.1 Spatial and temporal properties of the seven-state HMM

We fitted a seven-state hidden Markov model (HMM) to the amplitude envelopes of 38 cortical parcels, pooled across all 39 participants. The HMM describes each recording as a sequence of visits to recurring states, each with its own mean envelope at every parcel; thus, all participants share one set of states. For each state, we subtracted the occupancy-weighted mean of the seven states at each parcel, giving a relative envelope in standard deviations (SD) of the standardised parcel time courses. We then split each relative envelope into an offset, its mean across parcels, and a spatial pattern, the remainder (see Figure 2).

**Figure 2.**
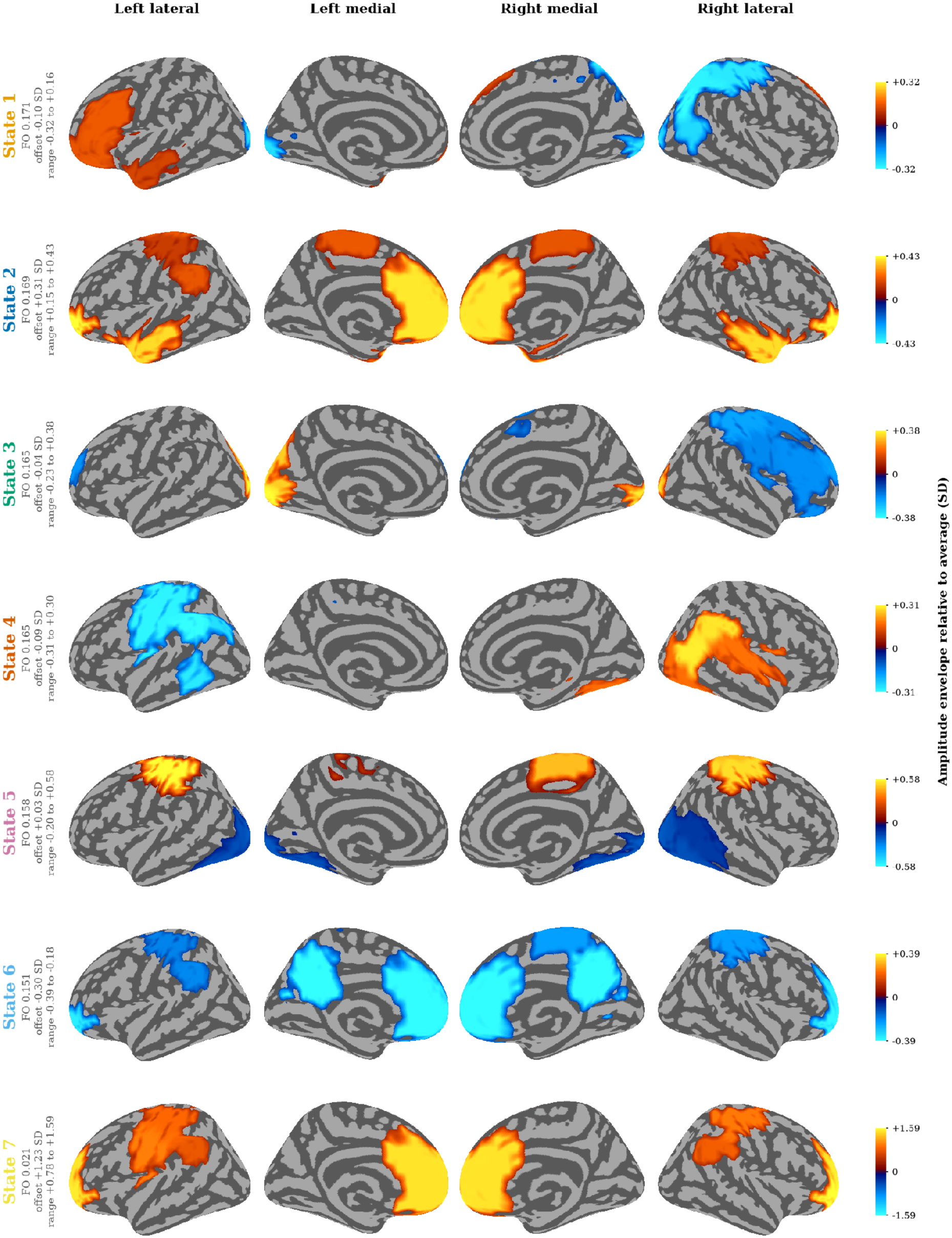
Spatial maps of the seven-state Hidden Markov Model. Each row shows one state’s spatial pattern: the amplitude envelope of each state relative to the occupancy-weighted average of all seven states. For each state, the parcels shown are the quarter most above and the quarter most below that state’s mean across parcels; colour gives each parcel’s envelope relative to the average, on a scale specific to the state and symmetric about zero, so that warm colours always indicate a higher envelope than average and cool colours a lower one.

Four states differed from the others mainly in their spatial pattern, with offsets between −0.10 and +0.03 SD. State 1 was highest in left inferior frontal, orbitofrontal and anterior temporal parcels and lowest in right parietal and bilateral occipital parcels. State 3 was highest in bilateral occipital and early visual parcels and lowest in right frontal, right parietal and medial prefrontal parcels. State 4 was highest in right lateral occipital, inferior parietal and lateral temporal parcels and lowest in left parietal and temporo-parietal parcels. State 5 was highest in bilateral superior parietal and right medial motor parcels and lowest in occipital and ventral visual parcels.

The other three states differed mainly in overall amplitude. Each had a relative envelope of one sign at all 38 parcels: positive for State 2 (offset +0.31 SD) and State 7 (+1.23 SD), and negative for State 6 (−0.30 SD). In all three, the departure from average was largest over orbital and medial prefrontal cortex and smallest over parietal cortex, so their spatial patterns lay along one frontal–parietal axis (|*r*| = 0.86 to 0.91 between the three patterns). State 7, for example, ranged from +1.59 SD in right orbital cortex to +0.78 SD in left inferior parietal cortex, and State 6 from −0.39 SD in posterior cingulate cortex to −0.18 SD in left superior parietal cortex. The elevation of State 2 was also large over the temporal poles, and the reduction in State 6 over the posterior cingulate cortex. State 7 also had the largest observation-model variance of the seven states (mean across parcels 3.89, against 0.48 to 1.27 for the others).

Fractional occupancy differed between states (Wald χ²(6) = 18,734.5, *p* = .0001). State 7 was rare, occupying 2.1% of the recording on average, and was less common than every other state. The remaining six states each occupied between 15.1% and 17.1%; among them, only States 1 and 5 differed significantly (17.1% and 15.8%; Supplementary Table S10).

Lifetimes and intervals also differed between states (Wald χ²(6) = 293.9 and 151.4; *p* = .0001 and .0004). Visits to State 7 lasted longest (69.2 ms on average), followed by State 6 (61.9 ms) and State 2 (60.0 ms), whereas visits to States 1, 3, 4 and 5 lasted 45.2 to 48.6 ms. Visits to States 2 and 7 were significantly longer than those to States 1, 3, 4 and 5. State 6, whose lifetimes varied most between participants, did not differ significantly from any other state. The interval between visits to State 7 averaged 4.7 s, against 252 to 418 ms for every other state (Figure 3).

**Figure 3.**
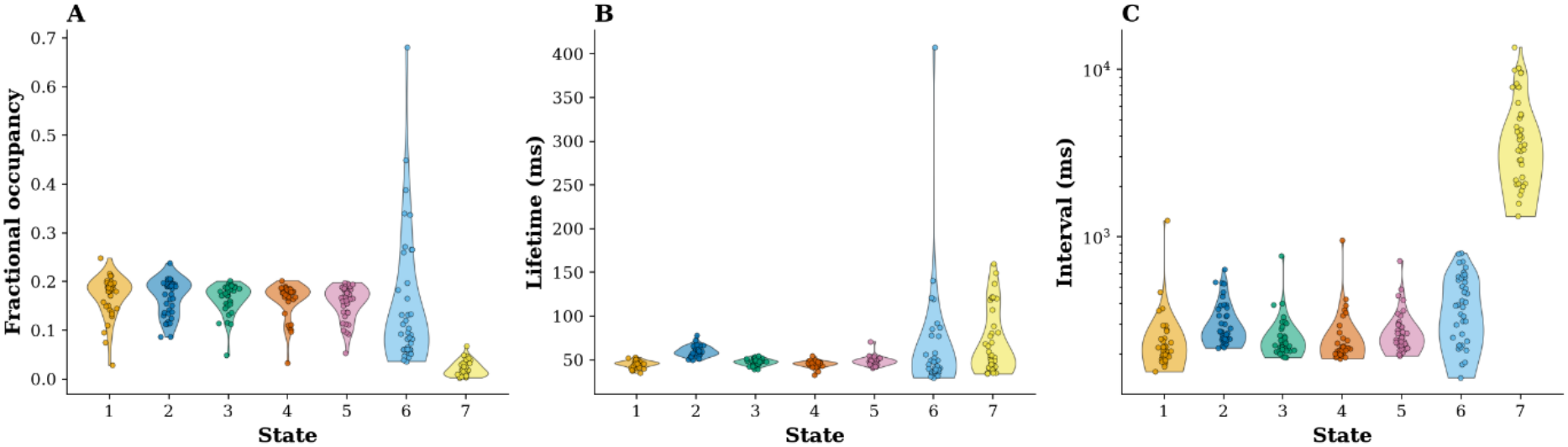
Temporal properties of the seven states. (A) Fractional occupancy, (B) mean lifetime and (C) mean interval of each state. Each point is one participant (*n* = 39), and violins show the distribution across participants. Panel C uses a logarithmic axis.

Visits to State 7 began and ended almost exclusively in State 2. The group-mean probability of moving from State 7 to State 2 at the next sample was 0.076, against less than 0.001 to any other state, and State 7 was entered only from State 2 (0.008). Transitions between States 2 and 6 had a probability below 0.001 in both directions (Figure 4).

**Figure 4.**
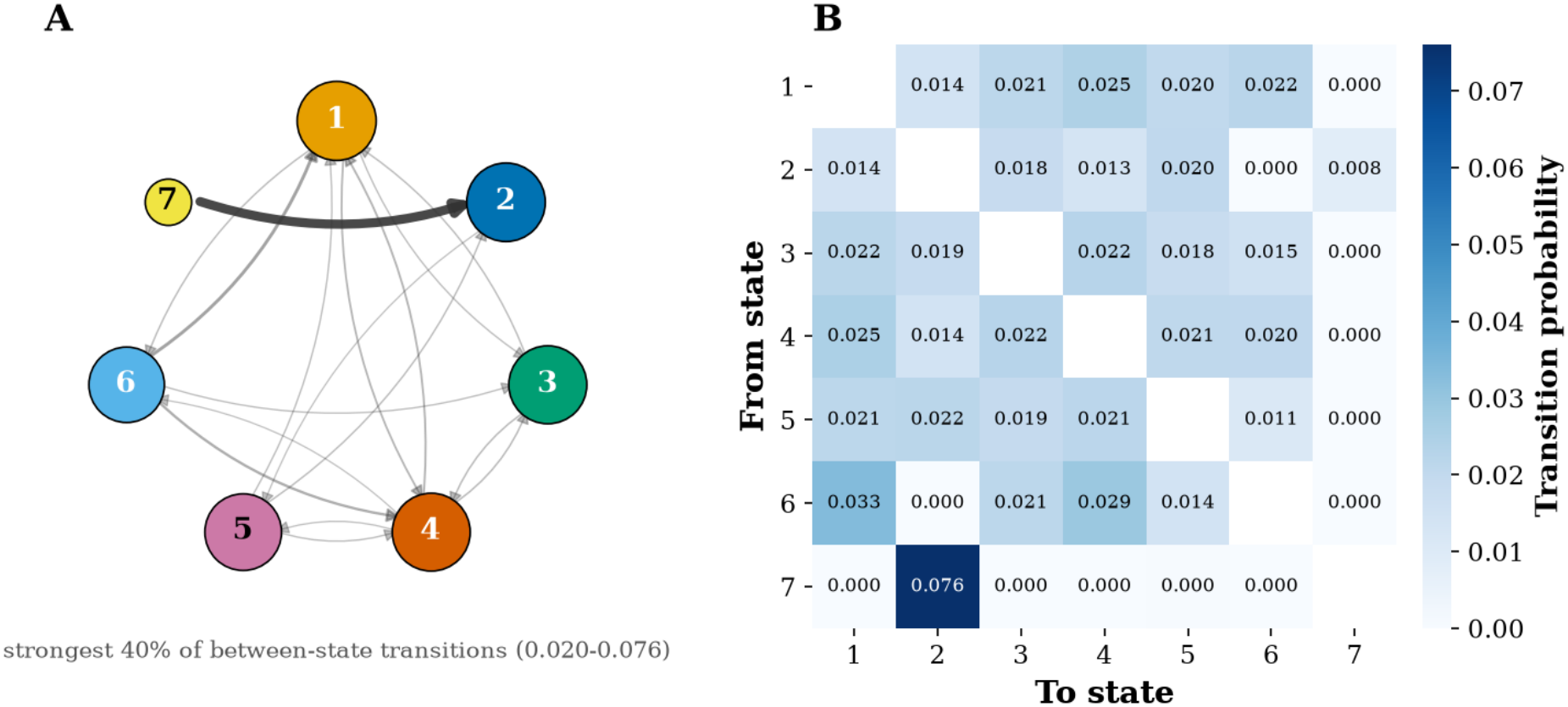
(A) The strongest 40% of transitions between states (probabilities 0.020 to 0.076); arrow width scales with probability and node size with group-mean fractional occupancy. (B) Group-mean probability of moving from each state (rows) to each other state (columns) at the next sample (4 ms). The diagonal, the probability of remaining in the same state, is omitted and accounts for the remainder of each row.

### 4.2 Externalising behaviour tracked occupancy of five states

We tested 31 associations with externalising behaviour: with the occupancy, transitions into, lifetime and interval of each of the seven states (28 terms), and three terms of the entropy rate model. Age and sex were covariates in every model, and Benjamini-Hochberg correction was applied across the 31 terms. Thirteen terms survived correction (Figure 5; Supplementary Table S14).

**Figure 5.**
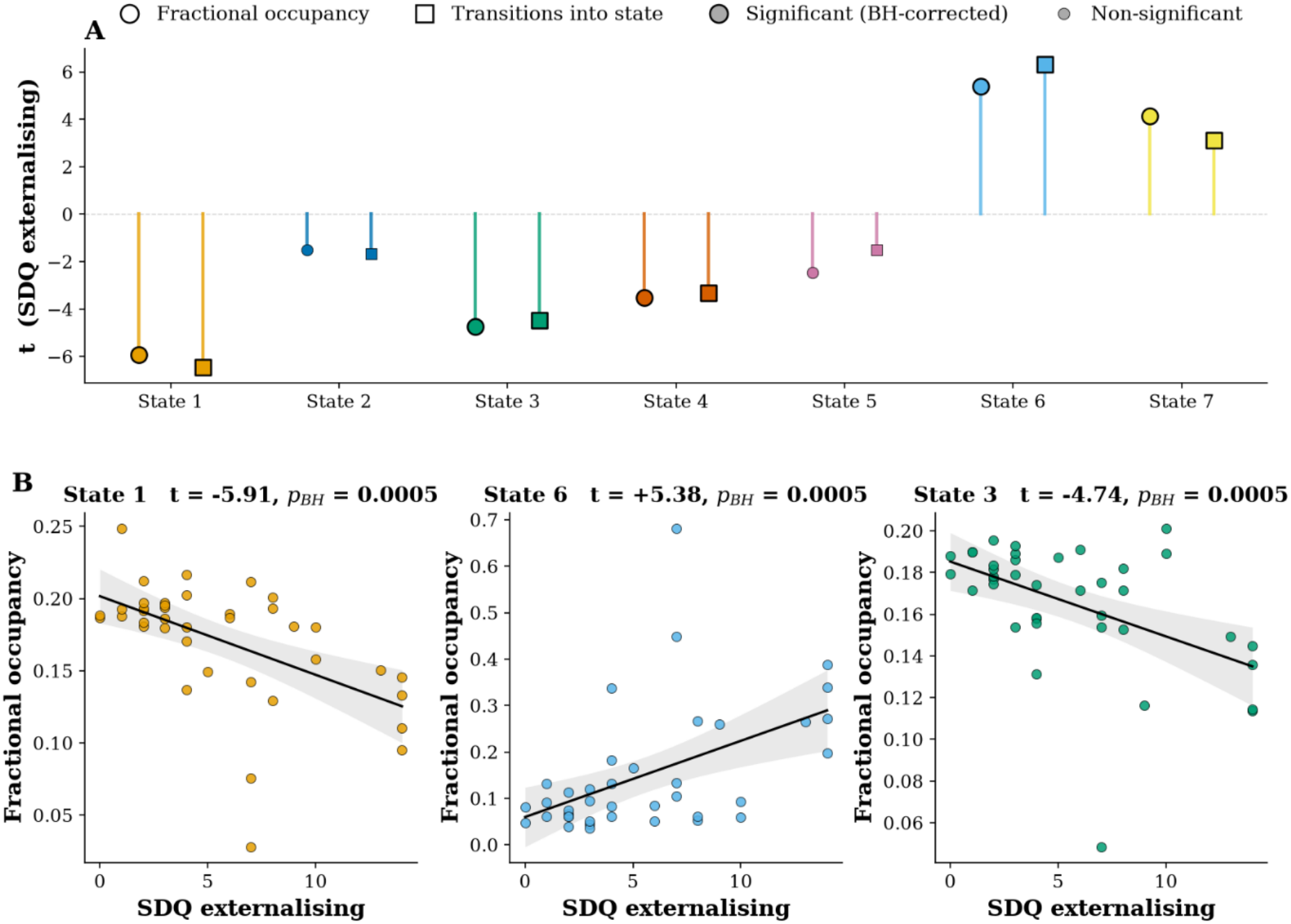
(A) *t* values for the association of the SDQ Externalising score with fractional occupancy (circles) and with transitions into each state (squares). The models were adjusted for age, sex, and the interaction between age and externalising score. Positive values denote more time in, or more frequent entry into, a state among children with higher externalising scores. Large outlined markers denote associations that survived Benjamini–Hochberg correction across the 31 terms. (B) Fractional occupancy against SDQ Externalising score for the three states with the strongest occupancy associations (States 1, 6 and 3). Each point is one participant. The line and shaded band show a least-squares fit and its 95% confidence interval, without adjustment for covariates. Panel titles give *t* and the Benjamini–Hochberg-adjusted *p* from the full model.

Children with higher externalising scores spent less time in three of the pattern states and entered them less often. These were State 1, highest in left frontal and anterior temporal parcels (occupancy *t* = −5.91; transitions into *t* = −6.46; each *p*_adj_ = .0005); State 3, highest in occipital and early visual parcels (*t* = −4.74, *p*_adj_ = .0005; *t* = −4.47, *p*_adj_ = .0009); and State 4, highest in right lateral posterior parcels (*t* = −3.51, *p*_adj_ = .0015; *t* = −3.32, *p*_adj_ = .0037).

State 6, whose envelope was lower than average at every parcel, showed the opposite association. Children with higher externalising scores spent more time in State 6 (*t* = 5.38) and entered it more often (*t* = 6.32; each *p*_adj_ = .0005). Their visits to it were also longer (*t* = 3.90, *p*_adj_ = .0005), and the intervals between visits shorter (*t* = −3.29, *p*_adj_ = .0082).

State 7, the rare state whose envelope was above average at every parcel, most over orbital and medial prefrontal cortex, also showed this opposite association. Children with higher externalising scores spent more time in it (*t* = 4.13, *p*_adj_ = .0031), entered it more often (*t* = 3.12, *p*_adj_ = .0225) and returned to it sooner (interval *t* = −2.87, *p*_adj_ = .0269). Entropy rate was not significantly associated with externalising behaviour (*p*_adj_ = .097).

Eleven of the 13 terms survived every alternative definition of the correction family. All 13 survived after excluding the participant with the most extreme state profile (Supplementary Section S5.2).

### 4.3 No state associations with internalising behaviour or fluid reasoning

To test whether the associations with externalising behaviour were specific to it, we repeated the 31 tests with two other individual-difference measures. The first was internalising difficulties (the sum of the SDQ Emotional Symptoms and Peer Problems scales), and the second was fluid reasoning (WASI-II Matrix Reasoning *T*-scores). In this sample, internalising scores correlated with externalising scores (*r* = .66), and fluid reasoning correlated negatively with both (*r* = -.51 in each case).

Internalising behaviour was not significantly associated with any of the 31 terms (smallest *p*_adj_ = .19), and neither was fluid reasoning (smallest *p*_adj_ = .19). Neither result changed under per-measure correction, pooled correction across the three questions, or Westfall-Young step-down correction, nor after excluding the participant with the most extreme state profile (Supplementary Sections S5.2-S5.4).

The terms most strongly associated with externalising behaviour were the occupancy of and transitions into States 1, 3 and 6. None of these terms was associated with internalising behaviour (|*t*| ≤ 2.32, *p*_adj_ ≥ .19) or with fluid reasoning (|*t*| ≤ 2.61, *p*_adj_ ≥ .19). Because each question formed its own family, we did not compare the strength of the associations between questions directly.

### 4.4 Late responses to deviants were unrelated to the state measures

To compare the state measures with conventional event-related responses, we averaged each participant’s response to each stimulus type and tested the differences between them by cluster-based permutation. Responses to the standards differed from responses to both deviants, and the two deviants differed from each other, in five clusters between 516 and 800 ms after stimulus onset (Figure 6; Supplementary Section S6.3).

**Figure 6.**
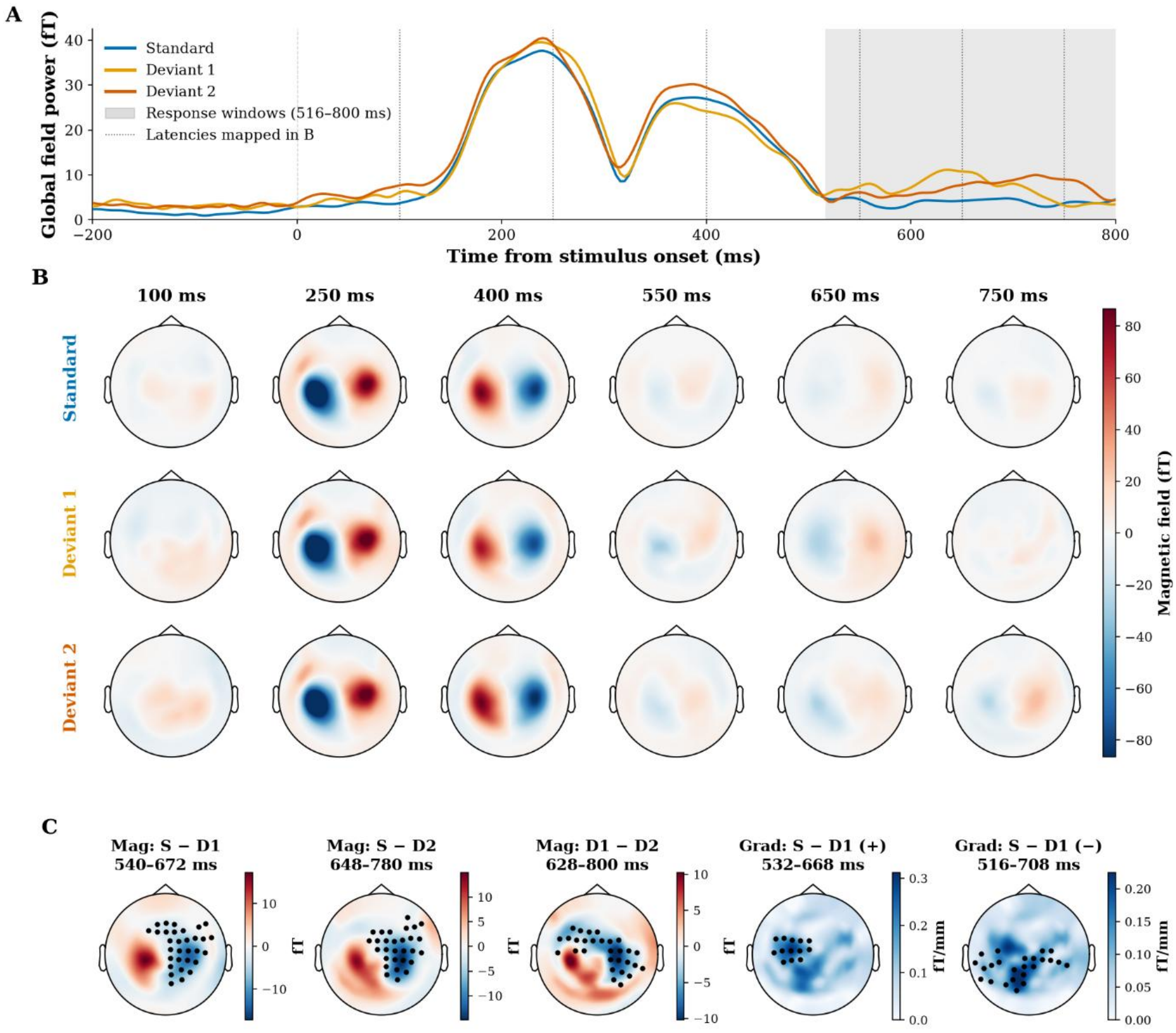
Evoked fields. (A) Global field power, the root mean square of the grand-average field across the 102 magnetometers, for standard, Deviant 1 and Deviant 2 stimuli. The grey band marks the span of the five response windows (516-800 ms), and dotted lines mark the latencies mapped in B. (B) Grand-average magnetometer field for each stimulus type at six latencies; each map is the mean over 20 ms centred on the latency, and all maps share one colour scale. (C) Difference field in each of the five response windows, averaged over the window, with black dots marking the sensors of the window’s cluster. Magnetometer maps show the signed difference (fT). Gradiometer maps show the root mean square of each sensor pair (fT/mm), so they are unsigned. S, standard; D1, Deviant 1; D2, Deviant 2; (+) and (-), positive and negative clusters.

We took each participant’s mean amplitude within each cluster and entered it into the same 31 tests used for the behavioural measures, correcting all 155 tests as one family. No amplitude was significantly associated with any state measure (smallest *p*_adj_ = .062; Supplementary Sections S6.5-S6.6).

Exploratory analyses of socioeconomic status and prosocial behaviour are reported in Supplementary Section S7.

## 5. Discussion

We inferred a seven-state HMM from MEG data recorded while children listened passively to an auditory oddball sequence, and related the temporal properties of its states to individual differences in behaviour and cognition. The states recurred on a timescale of tens of milliseconds. Four were defined by a regional pattern of amplitude, whereas three were defined by a global shift in amplitude, one below and two above the average. Externalising behaviour was associated with how children distributed their time across these states: children with higher externalising scores spent less time in three regionally defined states and entered them less often, and spent more time in both the globally low-amplitude state and the rare, globally high-amplitude state. In contrast, the entropy rate of the state sequence, a summary of its overall dynamical complexity, was not significantly associated with externalising behaviour. No state measure was associated with internalising behaviour or fluid reasoning, despite the strong correlation between internalising and externalising scores in this sample. The paradigm elicited robust late responses to deviant stimuli; however, the amplitudes of these responses were not associated with the state measures. Together, these findings suggest that individual differences in externalising behaviour during childhood are associated with the time spent in specific whole-brain configurations, and that this variation is not reflected in the amplitudes of averaged evoked responses recorded during the same task.

### 5.1 Externalising behaviour was related to specific states, but not to overall dynamical complexity

Summary measures of neural dynamics, such as entropy, switching rate and signal complexity, have been a principal means of relating fast brain dynamics to individual differences. In adults, the proportion of time spent in groups of large-scale states is a stable, heritable property of the individual that relates to cognitive traits (Vidaurre et al., 2017). Likewise, the timely engagement of transient brain states predicts performance and decision-making during demanding tasks (Taghia et al., 2018). These dynamics also change across development. The variability of brain signals increases between late childhood and adulthood, and this increase accompanies more accurate and less variable behaviour (McIntosh et al., 2008). In MEG data spanning mid-childhood to early adulthood, the temporal stability of transient attentional networks increases with age (Brookes et al., 2018). With respect to externalising difficulties specifically, children with ADHD have shown greater variability and lower multiscale entropy in resting EEG than typically developing children (Angulo-Ruiz et al., 2022), although the direction of such complexity differences has varied between studies. In light of this literature, one might expect externalising behaviour to relate to a global property of the state sequence, such as its entropy. We found no such association. The entropy rate was not significantly associated with externalising behaviour after correction, whereas 13 terms describing the occupancy of, entry into, and duration of particular states were.

This dissociation may follow as a result of what each HMM measure ultimately describes about the brain’s dynamics. The entropy rate summarises the uncertainty of the next state across the whole transition matrix, so a reallocation of time from some states to others can leave the overall predictability of the sequence largely unchanged. Because fractional occupancy sums to one within each participant, the externalising associations constitute a pattern across states rather than a set of independent effects. Children with higher externalising scores spent less time in some configurations and correspondingly more time in others. A single summary statistic averages over such a pattern, and it is unable to distinguish a reorganisation of time across states from a uniform change in dynamics. Studies using time-resolved functional connectivity in fMRI show similar effects. Children with ADHD spent less time in states in which the default mode network was anticorrelated with task-relevant networks, and left those states more quickly (Shappell et al., 2021). In a large sample of youth with and without ADHD, global measures of dynamism differed from those of controls, while reductions in fluidity and dynamic range were localised to the default mode network (de Lacy & Calhoun, 2019). The present results extend this state-specific perspective to the millisecond timescale of electrophysiological dynamics, and to a dimensional measure of externalising behaviour in a developmental sample.

### 5.2 Externalising behaviour was related to less time in spatially specific states and more time in a globally low-amplitude state

The states that children with higher externalising scores occupied less shared a common property: each was defined by a regional pattern of amplitude rather than by a shift across the whole cortex. State 1 was highest in left inferior frontal and anterior temporal cortex, regions within the networks proposed to map speech onto lexical and articulatory representations (Hickok & Poeppel, 2007). State 3 was highest in occipital cortex, while participants watched a silent cartoon. State 4 was highest in right lateral occipito-temporal and inferior parietal cortex, which overlaps the right-lateralised ventral network that reorients attention towards relevant stimuli (Corbetta & Shulman, 2002). However, these spatial profiles were estimated on a coarse parcellation, and States 1 and 4 recurred less consistently across repeated inferences. The most cautious reading is therefore that these children spent less time in regionally differentiated configurations of activity, rather than that any single functional system was affected.

Children with higher externalising scores spent more time in the two states defined by a global shift in amplitude. In State 6, amplitude was below average across the whole cortex, most markedly over the posterior cingulate and medial prefrontal cortex, the midline hubs of the default mode network, although these regional differences were small beside the global reduction. Children with higher externalising scores entered this state more often, remained in it for longer and returned to it sooner; unlike the regional states, it recurred in every repeated inference and in every solution from four to fourteen states. In State 7, amplitude was above average across the whole cortex. This state was rare, but children with higher externalising scores also spent more time in it, entered it more often and returned to it sooner, although their visits to it did not last longer. Its high variance and its entry and exit almost exclusively through a single other state are also characteristic of residual artefact, so this association warrants more caution than the association with State 6.

Two accounts of externalising difficulties could explain more time in a globally low-amplitude state. The vigilance regulation model proposes that children with ADHD show unstable regulation of arousal, with rapid declines to lower vigilance stages (Hegerl & Hensch, 2014). In line with this model, adults with ADHD show lower and less stable EEG-defined arousal at rest than controls (Strauß et al., 2018). The default-mode interference hypothesis proposes instead that activity typical of rest intrudes upon task-related processing, producing periodic lapses of attention (Sonuga-Barke & Castellanos, 2007). A meta-analysis of several large samples supports this account. It found weaker anticorrelation between the default-mode network and task-positive networks in ADHD, most clearly with the dorsal attention network, although the effects were small (Norman et al., 2023). In children, connectivity between the salience and default-mode networks predicts inattention, and more time in a task-optimal brain state predicts lower trial-to-trial response variability (Cai et al., 2021). The passive paradigm cannot distinguish between these accounts; doing so would require measures of arousal or attention recorded alongside the MEG, such as pupillometry, or an analysis of state occupancy relative to individual stimuli.

The balance between the two kinds of states may also bear on development. Typical development involves a shift from networks organised by anatomical proximity towards a distributed architecture organised by function (Fair et al., 2009; Grayson & Fair, 2017). In ADHD, cortical maturation follows the typical sequence but is delayed, most prominently in prefrontal cortex (Shaw et al., 2007). Functional networks show a similar delay: connections within the default-mode network, and between it and the frontoparietal and ventral attention networks, show a specific maturational lag (Sripada et al., 2014), and children with ADHD spend less time in states that segregate the default mode network from task-relevant networks (Shappell et al., 2021). Less time in regionally defined states and more time in globally shifted ones is consistent with this work, although whether it reflects delayed development of differentiated network dynamics would require longitudinal measurement of the same children.

These associations were specific to externalising behaviour. Neither internalising behaviour nor fluid reasoning was associated with any state measure, even though internalising and externalising scores were strongly correlated in this sample. Internalising and externalising difficulties share variance captured by a general psychopathology factor (Caspi et al., 2014); a state measure that indexed this shared liability, or overall severity of difficulties, would thus have related to both. Instead, the distribution of time across states related to the dimension of behaviour concerned with hyperactivity and conduct, rather than to difficulties or cognitive ability in general.

### 5.3 Relationship with conventional event-related responses

The paradigm elicited robust differences between responses to standards and to both deviants, and between the two deviants, late in the epoch. Because the three stimuli were acoustically identical until their final phoneme, these differences arose relative to that point of divergence rather than to stimulus onset, which accounts for their latency. We therefore described them by contrast and latency rather than as mismatch negativity or P3 components. Despite their reliability at the group level, the amplitudes of these responses were not associated with any state measure, nor with externalising behaviour.

Evoked responses average activity time-locked to stimuli, and thus discard activity that varies from trial to trial. Ongoing activity accounts for much of this trial-to-trial variability in sensory responses (Arieli et al., 1996). The HMM, in contrast, describes recurring whole-brain configurations across the entire recording, without reference to stimulus timing (Quinn et al., 2018). The individual differences that tracked externalising behaviour may therefore reside in ongoing dynamics that averaging removes. In line with this possibility, differences in auditory mismatch responses between children with and without ADHD have been small and inconsistent across studies (Cheng et al., 2016).

Future analyses could relate the two signals within individual trials. In particular, aligning state time courses to the final phoneme would establish whether particular states, or transitions between them, systematically precede or accompany the responses to deviants. Such an analysis would also test the attentional accounts considered above, for example by asking whether responses are weaker when a stimulus arrives during the low-amplitude state.

### 5.4 Limitations

The principal limitation of the present study is the modest sample size, which reduced power to detect smaller individual-difference effects. The original sample was reduced following exclusions for data quality, a common challenge in developmental MEG research, particularly in samples that include neurodivergent participants (Wehner et al., 2008). This may have contributed to the absence of significant associations with internalising behaviour, fluid reasoning and the event-related measures. Larger samples will be needed to establish the robustness of these findings, and to provide more precise estimates of the associations observed with externalising behaviour.

The relatively restricted age range and cross-sectional design also limit conclusions about development. Age was included as a covariate in every model, but the present design was not intended to characterise change across a broad developmental period. Longitudinal studies, or samples spanning a wider age range, would be required to determine how the distribution of time across states changes through childhood, and whether the associations with externalising behaviour reflect differences in the development of these dynamics.

A further limitation concerns spatial resolution. The HMM analyses used a 38-region parcellation in order to remain below the effective rank of the source-reconstructed MEG data and to permit correction for signal leakage (Colclough et al., 2015; Quinn et al., 2018; Farahibozorg et al., 2018). Although this enabled estimation of whole-brain state dynamics, it reduced the anatomical detail with which individual states could be interpreted. Functional interpretations of the state topographies should therefore remain cautious.

The number of states was specified before inference rather than estimated from the data, and other choices would partition the underlying dynamics differently; solutions with four to fourteen states are reported in the Supplementary Materials. Variational inference can also reach different solutions from different starting points (Vidaurre et al., 2019; Alonso & Vidaurre, 2023). Across repeated inferences, some states recurred consistently, including the low-amplitude state associated with externalising behaviour. Others recurred less consistently, including two of the spatially specific states, and their regional profiles should be read with this in mind.

One state may partly reflect residual artefact rather than neural activity. State 7 was rare, was highest over orbitofrontal cortex, had a variance several times that of any other state, and was entered and left almost exclusively through a single other state. These properties are characteristic of residual ocular or muscular artefact. Its positive association with externalising behaviour may therefore reflect greater movement during recording rather than differences in brain dynamics.

Finally, the auditory oddball paradigm was passive. This allowed neural dynamics to be measured without requiring an explicit behavioural response, but it meant that there was no trial-by-trial measure of attention, arousal or task performance during the MEG recording. Future work using active paradigms, or concurrent measures such as pupillometry, could test whether the occupancy of particular states predicts attentional performance directly.

## 6. Conclusion

A seven-state hidden Markov model was used to characterise transient whole-brain dynamics in MEG data recorded while children listened passively to an auditory oddball sequence. Children with higher externalising scores spent less time in, and made fewer transitions into, states defined by regionally specific patterns of activity, and spent more time in two states defined by a global shift in amplitude, one below and one above the average. Here, these differences were found to be specific to externalising behaviour, with no association for internalising difficulties or fluid reasoning. How children’s brain activity is distributed across particular whole-brain states, rather than how variable it is overall, may therefore be a candidate neural correlate of externalising difficulties.

---

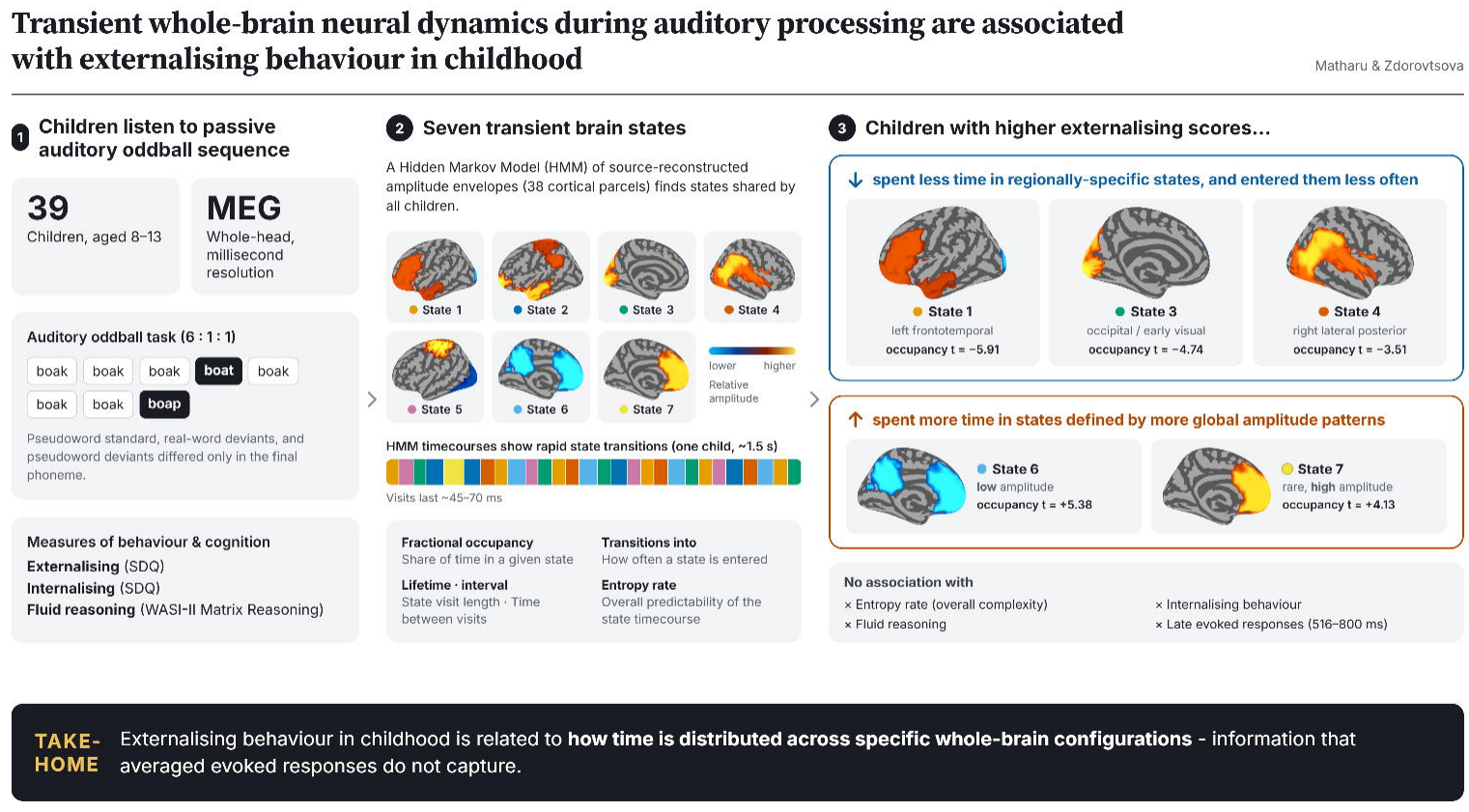

