## Supplementary Materials for "Transient whole-brain neural dynamics during auditory processing are associated with externalising behaviour in childhood"

#### S1. Analysis sample

Figure S1 shows how the 52 children who completed the MEG protocol became the analysis sample of 39.

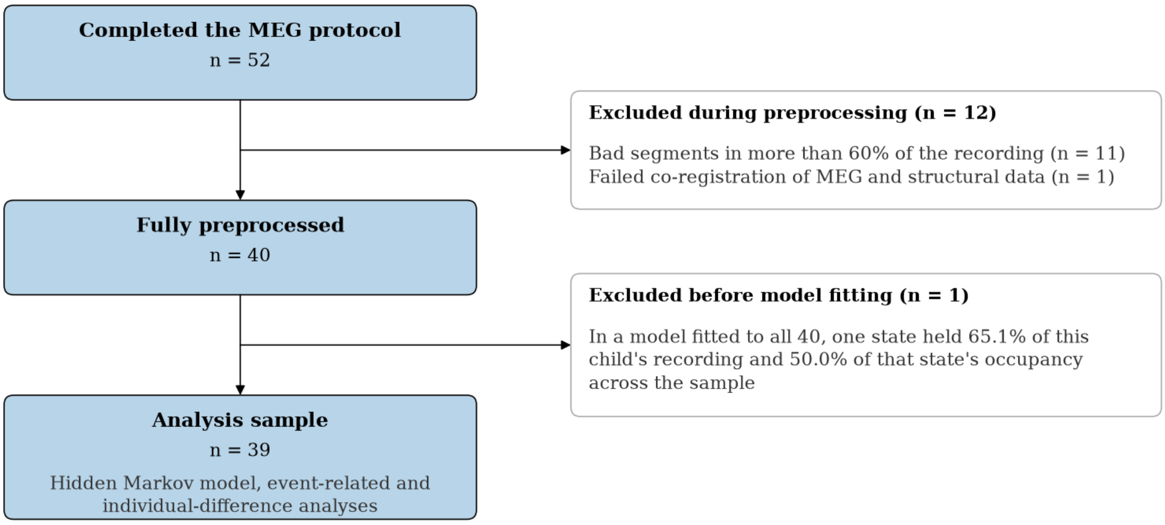


***Figure S1.* Sample flow.** Numbers of children at each stage, from completion of the MEG protocol to the analysis sample, with the number excluded at each step and the reason.

One further participant was excluded before the model reported here was fitted. In a preliminary hidden Markov model fitted to all 40 participants, this participant spent 65.1% of their time course in a single state whose group mean occupancy was 0.033, and contributed 50.0% of all occupancy of that state across the sample. They were also the most extreme of the 40 on all three subject-level measures: the lowest entropy rate ($z = -3.50$), the lowest switching rate ($z = -3.38$) and the highest maximum fractional occupancy (0.651, $z = +2.73$). Recording length and age were unremarkable. Because the states are inferred from the pooled data of all participants, a participant supplying half of one state's occupancy shapes the definition of that state, not only their own row in the analysis. We therefore fitted the model to the remaining 39 participants. Every descriptive statistic, model and figure, including the event-related analyses, derives from these 39.

In the 39-participant solution, the most extreme participant has a comparable position on the subject-level measures (maximum fractional occupancy 0.681, $z = +4.72$) but contributes

11.6% of their dominant state's occupancy rather than 50%. Section S5.2 reports a sensitivity analysis excluding this participant, specified before the results were examined.

### S2. Hidden Markov model

#### S2.1 Model specification

We fitted the model with the HMM-MAR toolbox (Vidaurre et al., 2016) to the amplitude envelopes of the 38 parcel time courses, sampled at 250 Hz; the toolbox standardised each participant's envelopes to zero mean and unit variance and fitted the model to them without further transformation. The data of the 39 participants were concatenated, giving 14,227,000 samples, so all participants share one set of states. Each state has a Gaussian observation model with its own mean amplitude envelope at every parcel and a full covariance matrix across parcels (an autoregressive order of zero). Inference was variational. The toolbox ran five initialisations of ten cycles each, kept the best, and trained it until the relative change in free energy fell below $10^{-4}$ or 500 cycles had elapsed. We ran six such inferences with random seeds 1 to 6 and analysed the one with the lowest free energy (run 5), a rule fixed before any fit was run (Alonso & Vidaurre, 2023).

#### S2.2 Number of states

We fitted the model with 4 to 14 states to the same 39 participants with identical options, one inference per solution, and recorded the free energy at convergence (Table S1). Free energy decreased with every added state, from $7.2626 \times 10^8$ with four states to $7.0926 \times 10^8$ with fourteen, and reached no minimum within this range. We used seven states, within the range used in previous amplitude-envelope models of MEG data (Baker et al., 2014; Brookes et al., 2018).

To test whether each state of the analysed solution recurred in the other solutions, we matched states one to one between solutions by the Hungarian algorithm (Kuhn, 1955), using the correlation across the 38 parcels of the relative amplitude envelopes defined in Section S2.4. Table S2 gives, for each state of the analysed solution, its best correlation with any state of each other solution. State 7 had a match with $r \geq 0.99$ in every solution, and State 6 with $r = 0.80–0.98$. State 2 was matched at $r \geq 0.84$ in seven of the nine solutions large enough to contain a partner for it, and State 3 at $r = 0.47–0.86$. State 1 had no partner with four or five states and was matched at $r = 0.54–0.86$ otherwise; State 5 had no partner with four to six states and was matched at $r = 0.51–0.83$ otherwise; State 4 was matched at $r = 0.26–0.65$. Figure S2 shows the state maps of each solution, with each state labelled by its match.

***Table S1*. Free energy for solutions with 4 to 14 states.** Lower values indicate a better balance of fit and complexity.

| $K$ | Free energy ($\times 10^8$) | Training cycles |
| --- | --- | --- |
| 4 | 7.2626 | 32 |
| 5 | 7.2270 | 27 |
| 6 | 7.2021 | 56 |
| 7 (analysed solution, run 5) | 7.1803 | 66 |
| 8 | 7.1624 | 55 |
| 9 | 7.1472 | 84 |
| 10 | 7.1339 | 77 |
| 11 | 7.1226 | 58 |
| 12 | 7.1105 | 71 |
| 13 | 7.1016 | 52 |
| 14 | 7.0926 | 50 |

***Table S2*. Recurrence of each state of the analysed solution across solutions.** Each entry is the correlation, across the 38 parcels, between the relative amplitude envelope of a state of the analysed solution and that of its one-to-one match in the given solution. A dash marks a state left without a partner because the solution has fewer than seven states.

| $K$ | State 1 | State 2 | State 3 | State 4 | State 5 | State 6 | State 7 |
| --- | --- | --- | --- | --- | --- | --- | --- |
| 4 | — | — | 0.86 | 0.38 | — | 0.80 | 0.99 |
| 5 | — | 0.90 | 0.74 | 0.41 | — | 0.98 | 1.00 |
| 6 | 0.54 | 0.95 | 0.47 | 0.27 | — | 0.98 | 1.00 |
| 8 | 0.83 | 0.55 | 0.68 | 0.30 | 0.71 | 0.93 | 1.00 |
| 9 | 0.82 | 0.91 | 0.84 | 0.65 | 0.81 | 0.87 | 1.00 |
| 10 | 0.79 | 0.78 | 0.79 | 0.59 | 0.83 | 0.88 | 1.00 |
| 11 | 0.55 | 0.91 | 0.66 | 0.26 | 0.64 | 0.90 | 1.00 |
| 12 | 0.86 | 0.96 | 0.60 | 0.61 | 0.55 | 0.95 | 1.00 |
| 13 | 0.54 | 0.84 | 0.61 | 0.42 | 0.51 | 0.94 | 1.00 |
| 14 | 0.54 | 0.87 | 0.59 | 0.60 | 0.52 | 0.93 | 0.99 |

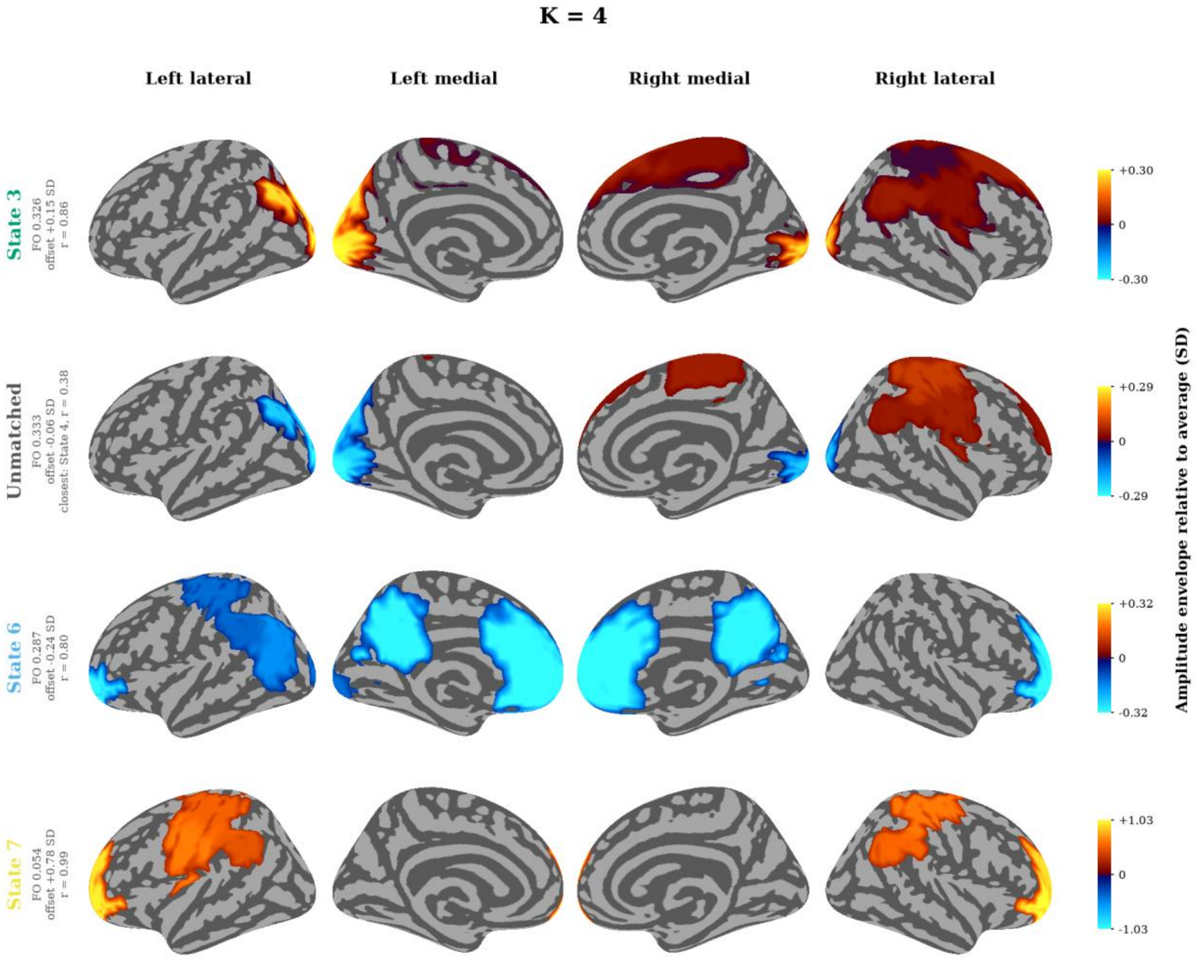
K = 4
Left lateral
Left medial
Right medial
Right lateral
State 3
FO 0.326
offset +0.15 SD
r = 0.86
+0.30
0
-0.30
Unmatched
FO 0.333
offset -0.06 SD
closest: State 4, r = 0.38
+0.29
0
-0.29
State 6
FO 0.287
offset -0.24 SD
r = 0.80
+0.32
0
-0.32
State 7
FO 0.054
offset +0.78 SD
r = 0.99
+1.03
0
-1.03
Amplitude envelope relative to average (SD)

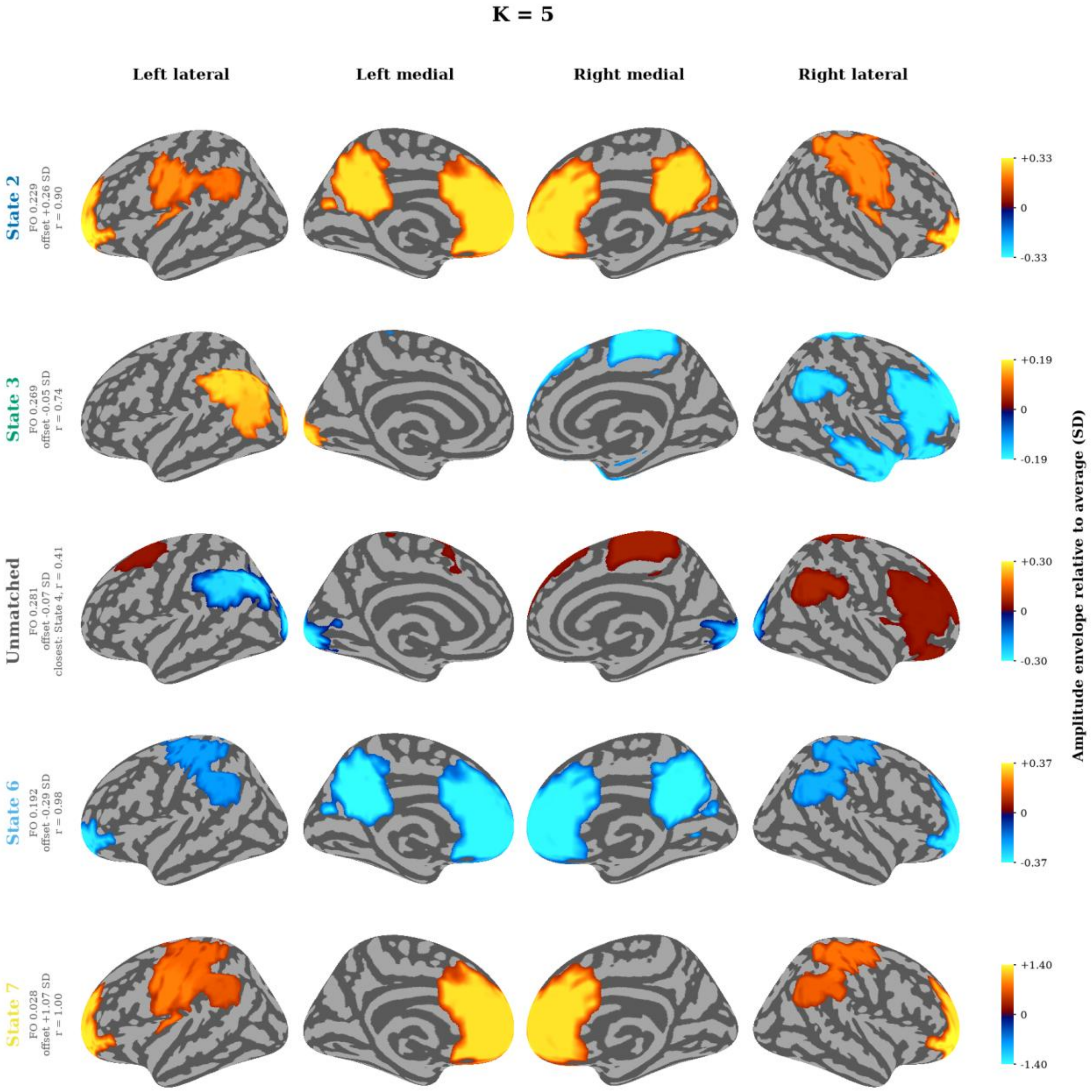
K = 5
Left lateral
Left medial
Right medial
Right lateral
State 2
FO 0.229
offset +0.26 SD
r = 0.90
+0.33
0
-0.33
State 3
FO 0.269
offset -0.05 SD
r = 0.74
+0.19
0
-0.19
Unmatched
FO 0.281
offset -0.07 SD
closest: State 4, r = 0.41
+0.30
0
-0.30
State 6
FO 0.192
offset -0.29 SD
r = 0.98
+0.37
0
-0.37
State 7
FO 0.028
offset +1.07 SD
r = 1.00
+1.40
0
-1.40
Amplitude envelope relative to average (SD)

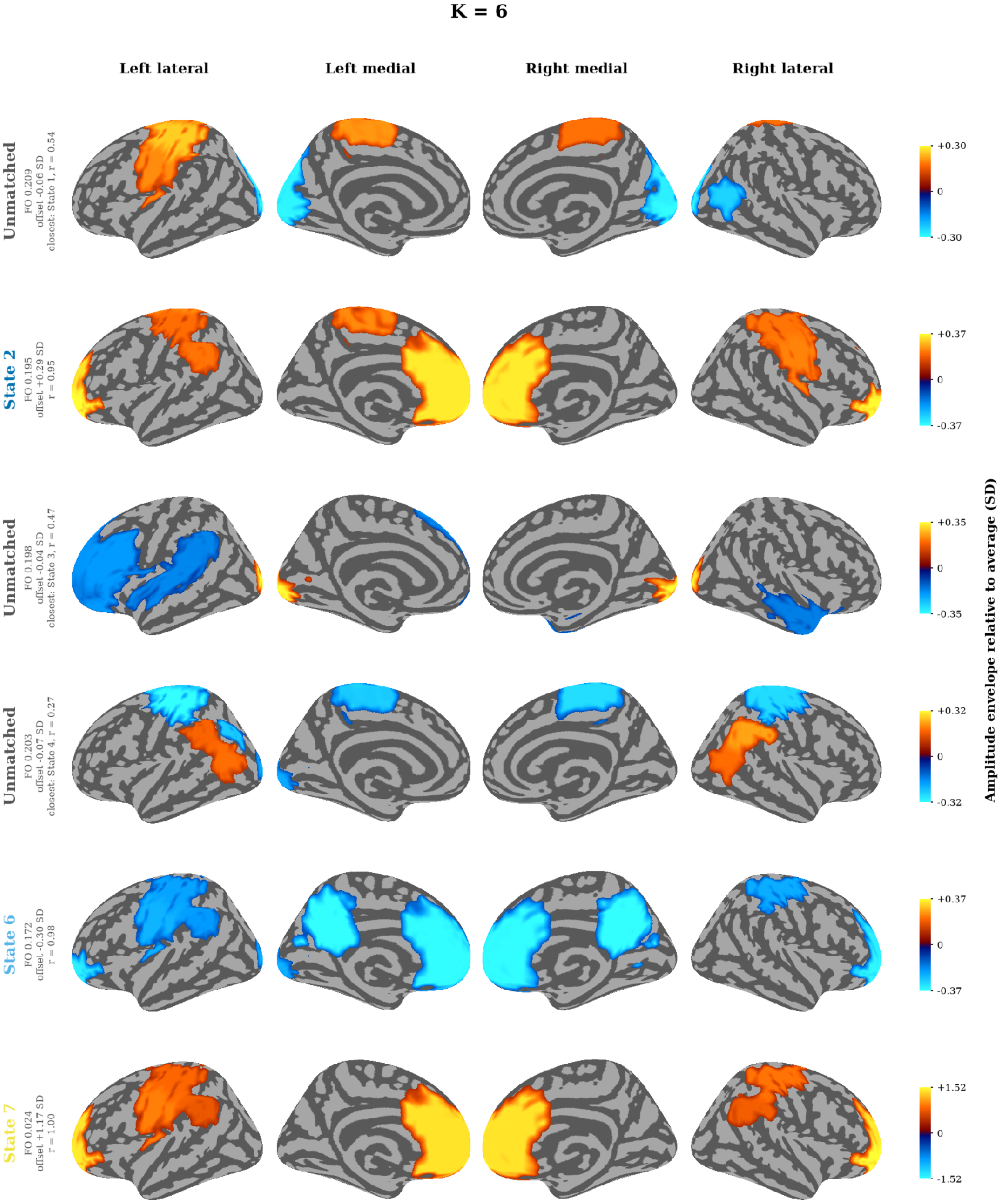

K = 6
Left lateral
Left medial
Right medial
Right lateral
Unmatched
FO 0.209
offset -0.06 SD
closest: State 1, r = 0.54
+0.30
0
-0.30
State 2
FO 0.195
offset +0.29 SD
r = 0.95
+0.37
0
-0.37
Unmatched
FO 0.198
offset -0.04 SD
closest: State 3, r = 0.47
+0.35
0
-0.35
Unmatched
FO 0.203
offset -0.07 SD
closest: State 4, r = 0.27
+0.32
0
-0.32
State 6
FO 0.172
offset -0.30 SD
r = 0.98
+0.37
0
-0.37
State 7
FO 0.024
offset +1.17 SD
r = 1.00
+1.52
0
-1.52
Amplitude envelope relative to average (SD)

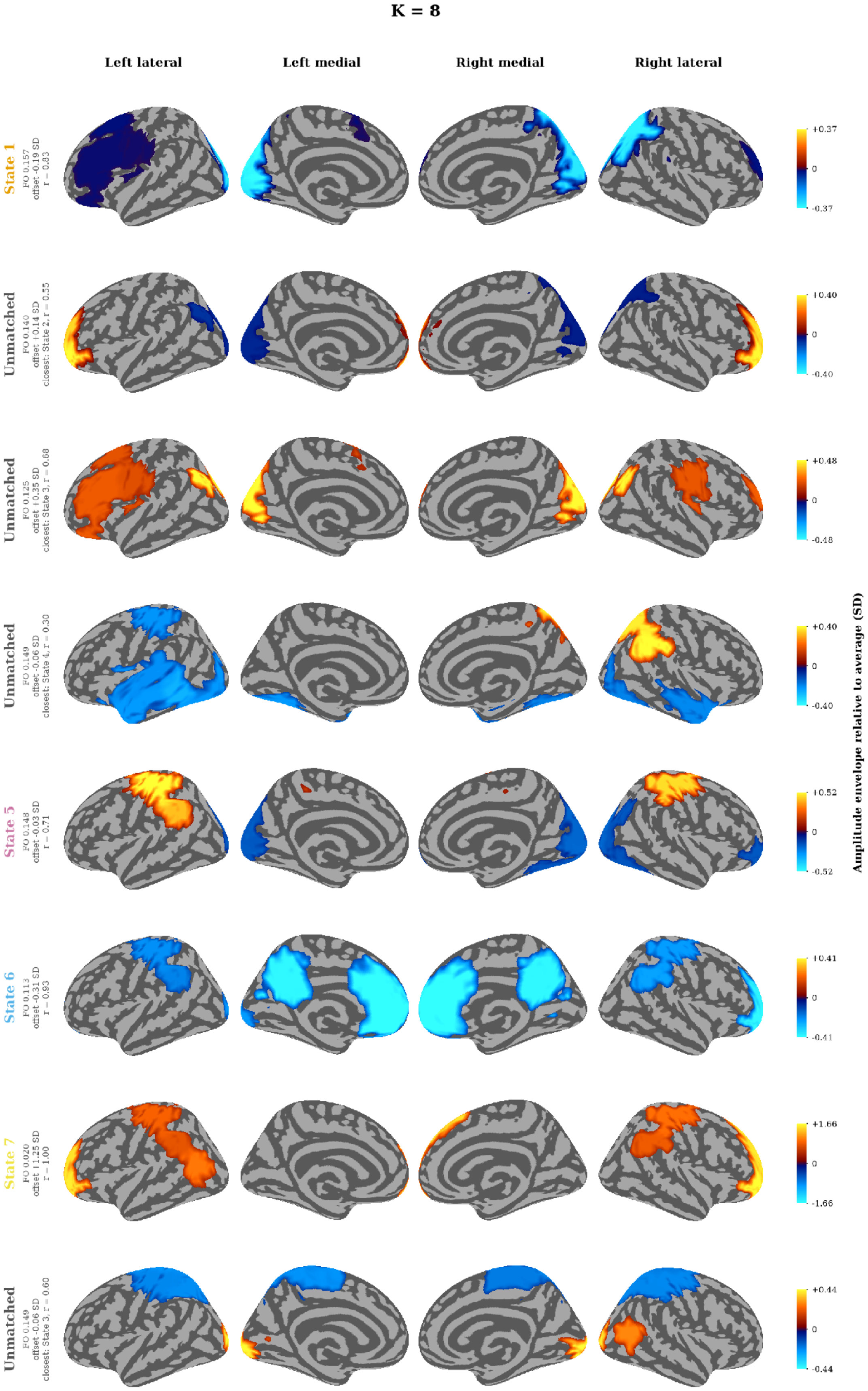

K = 8
Left lateral
Left medial
Right medial
Right lateral
State 1
FO 0.157
offset -0.19 SD
r = 0.83
+0.37
0
-0.37
Unmatched
FO 0.140
offset +0.14 SD
closest: State 2, r = 0.55
+0.40
0
-0.40
Unmatched
FO 0.125
offset +0.35 SD
closest: State 3, r = 0.68
+0.48
0
-0.48
Unmatched
FO 0.149
offset -0.06 SD
closest: State 4, r = 0.30
+0.40
0
-0.40
State 5
FO 0.148
offset -0.03 SD
r = 0.71
+0.52
0
-0.52
State 6
FO 0.113
offset -0.31 SD
r = 0.93
+0.41
0
-0.41
State 7
FO 0.020
offset +1.25 SD
r = 1.00
+1.66
0
-1.66
Unmatched
FO 0.149
offset -0.06 SD
closest: State 3, r = 0.60
+0.44
0
-0.44
Amplitude envelope relative to average (SD)

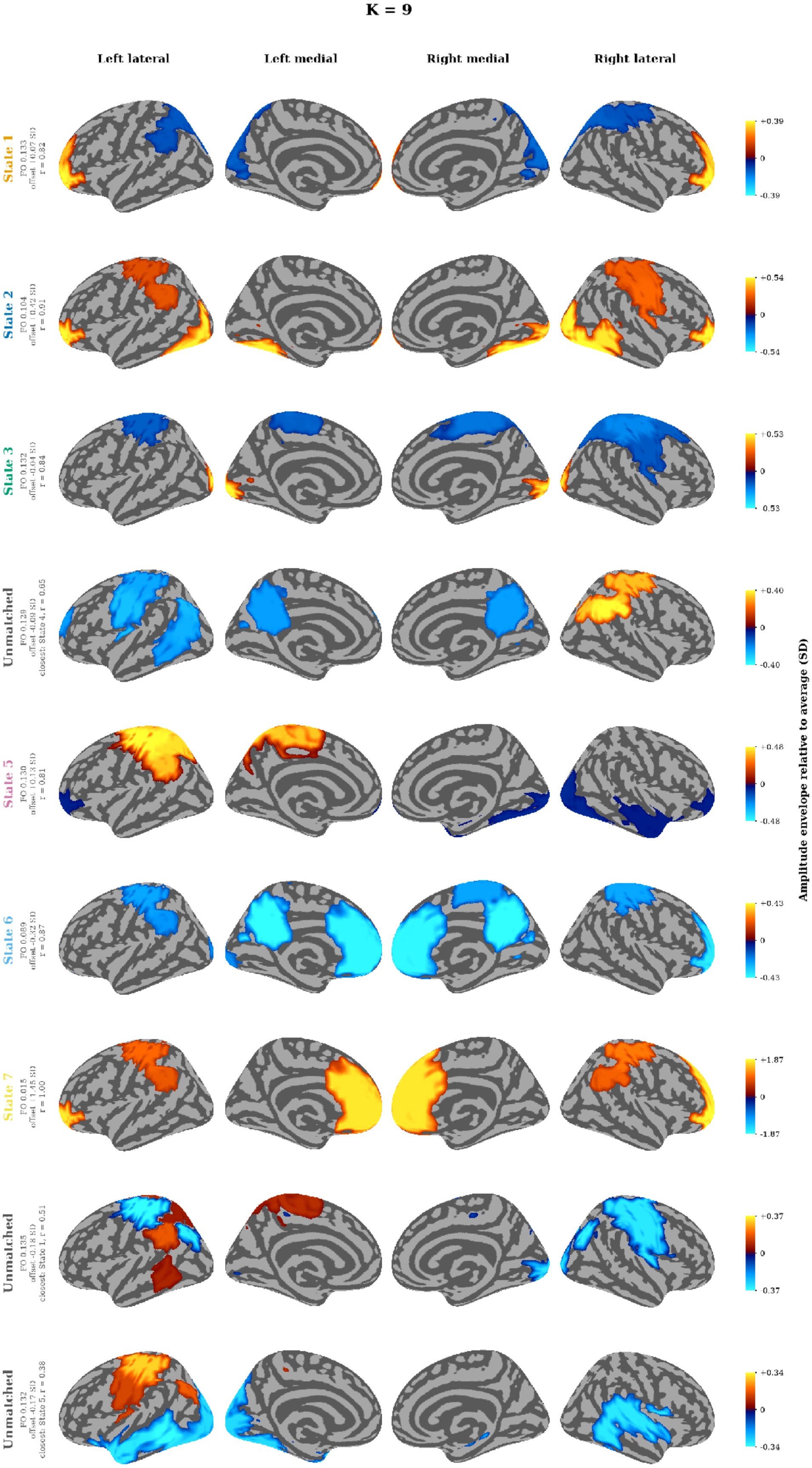
K = 9
Left lateral
Left medial
Right medial
Right lateral
State 1
FO 0.133
offset +0.07 SD
r = 0.82
+0.39
0
-0.39
State 2
FO 0.104
offset +0.42 SD
r = 0.91
+0.54
0
-0.54
State 3
FO 0.132
offset -0.04 SD
r = 0.84
+0.53
0
-0.53
Unmatched
FO 0.129
offset -0.09 SD
closest: State 4, r = 0.65
+0.40
0
-0.40
State 5
FO 0.130
offset +0.13 SD
r = 0.81
+0.48
0
-0.48
State 6
FO 0.089
offset -0.32 SD
r = 0.87
+0.43
0
-0.43
State 7
FO 0.015
offset +1.45 SD
r = 1.00
+1.87
0
-1.87
Unmatched
FO 0.135
offset -0.18 SD
closest: State 1, r = 0.51
+0.37
0
-0.37
Unmatched
FO 0.132
offset -0.17 SD
closest: State 5, r = 0.38
+0.34
0
-0.34
Amplitude envelope relative to average (SD)

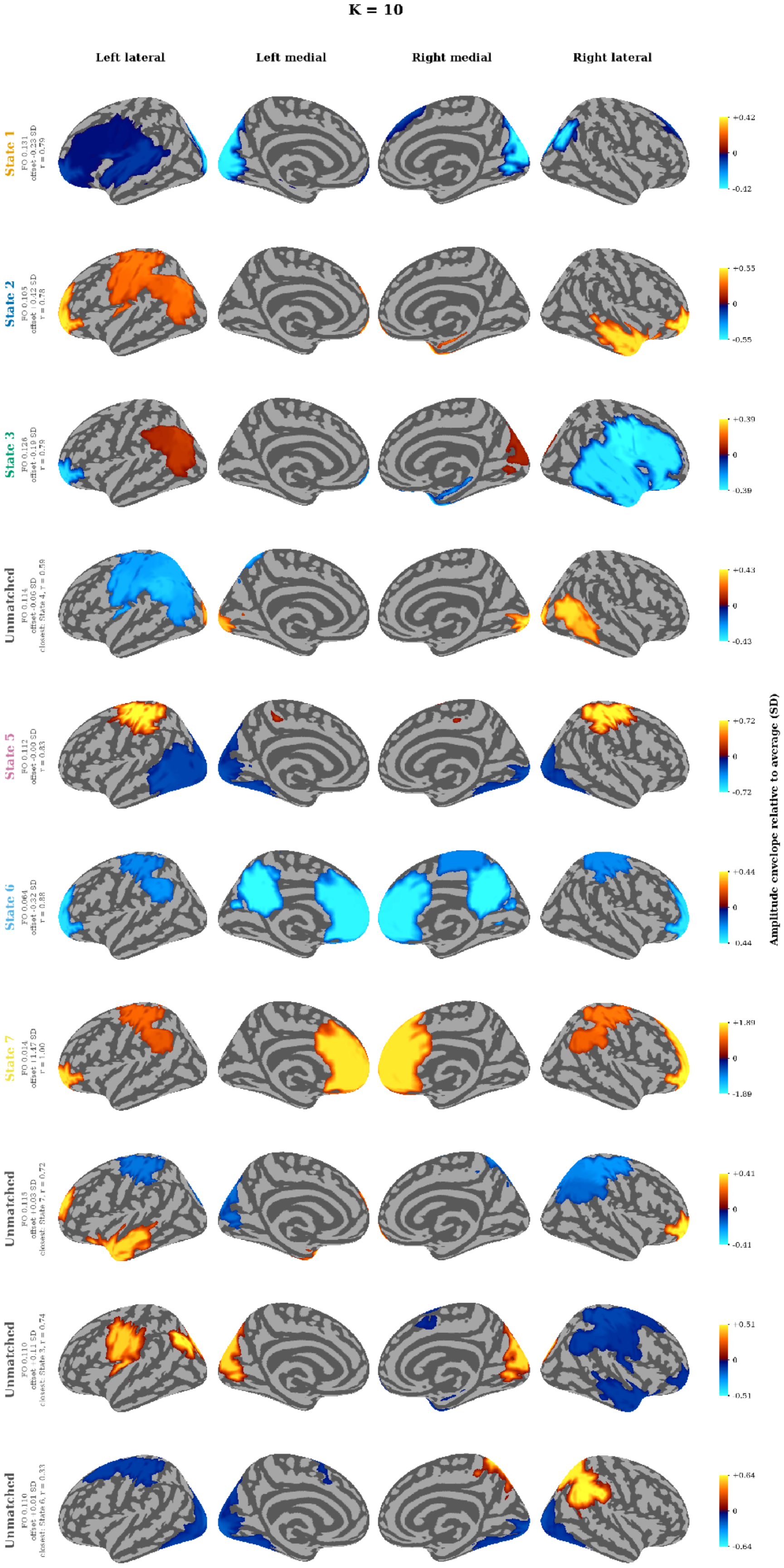
K = 10
Left lateral
Left medial
Right medial
Right lateral
State 1
FO 0.131
offset -0.23 SD
r = 0.79
+0.42
0
-0.42
State 2
FO 0.105
offset +0.42 SD
r = 0.78
+0.55
0
-0.55
State 3
FO 0.126
offset -0.19 SD
r = 0.79
+0.39
0
-0.39
Unmatched
FO 0.114
offset -0.06 SD
closest: State 4, r = 0.59
+0.43
0
-0.43
State 5
FO 0.112
offset -0.00 SD
r = 0.83
+0.72
0
-0.72
State 6
FO 0.064
offset -0.32 SD
r = 0.88
+0.44
0
-0.44
State 7
FO 0.014
offset +1.47 SD
r = 1.00
+1.89
0
-1.89
Unmatched
FO 0.115
offset +0.03 SD
closest: State 7, r = 0.72
+0.41
0
-0.41
Unmatched
FO 0.110
offset +0.11 SD
closest: State 3, r = 0.74
+0.51
0
-0.51
Unmatched
FO 0.110
offset +0.01 SD
closest: State 6, r = 0.33
+0.64
0
-0.64
Amplitude envelope relative to average (SD)

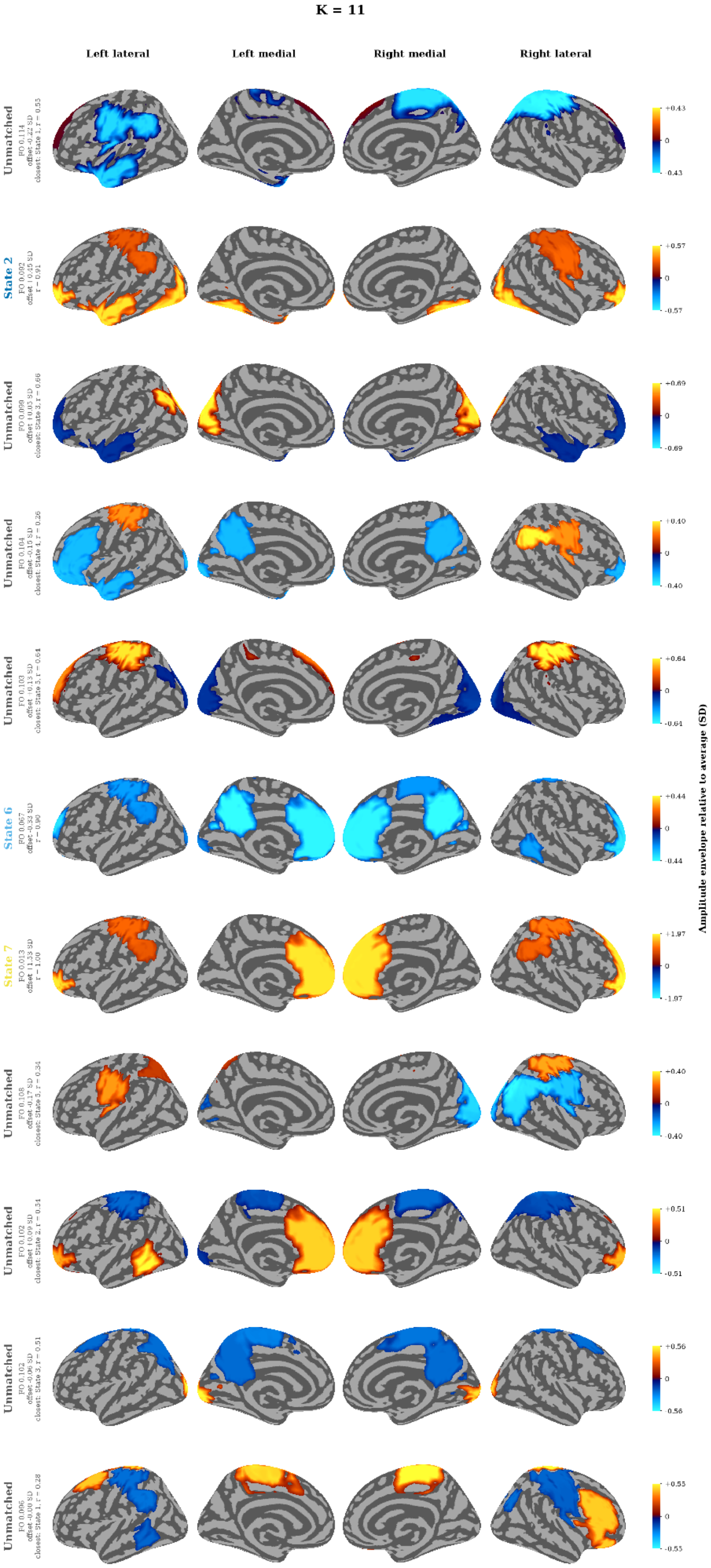

K = 11
Left lateral
Left medial
Right medial
Right lateral
Unmatched
FO 0.114
offset -0.22 SD
closest: State 1, r = 0.55
+0.43
0
-0.43
State 2
FO 0.092
offset +0.45 SD
r = 0.91
+0.57
0
-0.57
Unmatched
FO 0.099
offset +0.05 SD
closest: State 3, r = 0.66
+0.69
0
-0.69
Unmatched
FO 0.104
offset -0.15 SD
closest: State 4, r = 0.26
+0.40
0
-0.40
Unmatched
FO 0.103
offset +0.13 SD
closest: State 5, r = 0.64
+0.64
0
-0.64
State 6
FO 0.067
offset -0.33 SD
r = 0.90
+0.44
0
-0.44
State 7
FO 0.013
offset +1.53 SD
r = 1.00
+1.97
0
-1.97
Unmatched
FO 0.108
offset -0.17 SD
closest: State 5, r = 0.34
+0.40
0
-0.40
Unmatched
FO 0.102
offset +0.09 SD
closest: State 2, r = 0.54
+0.51
0
-0.51
Unmatched
FO 0.102
offset -0.06 SD
closest: State 3, r = 0.51
+0.56
0
-0.56
Unmatched
FO 0.096
offset -0.00 SD
closest: State 1, r = 0.28
+0.55
0
-0.55
Amplitude envelope relative to average (SD)

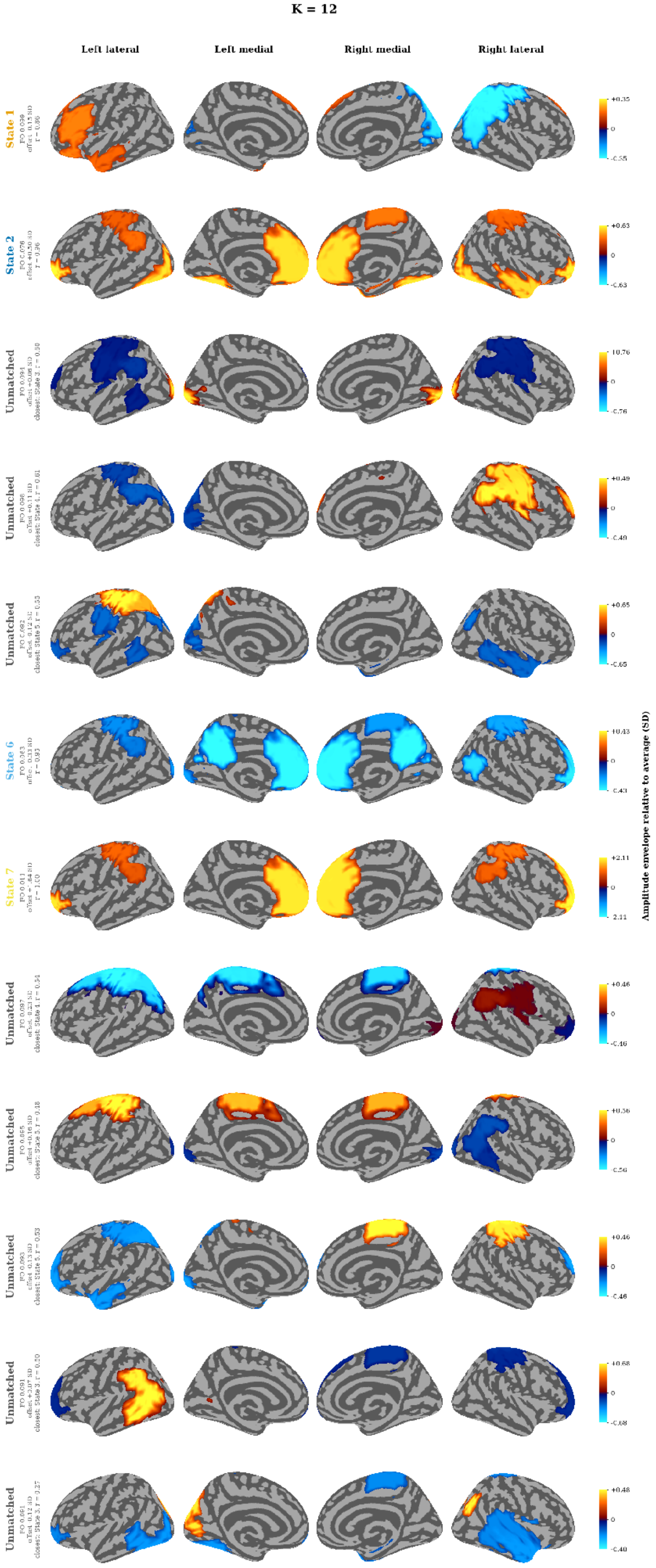


K = 12
Left lateral
Left medial
Right medial
Right lateral
State 1
FO 0.099
offset -0.15 SD
r = 0.86
+0.35
0
-0.35
State 2
FO 0.076
offset +0.50 SD
r = 0.96
+0.63
0
-0.63
Unmatched
FO 0.094
offset +0.06 SD
closest: State 3, r = 0.50
+0.76
0
-0.76
Unmatched
FO 0.098
offset +0.11 SD
closest: State 4, r = 0.61
+0.49
0
-0.49
Unmatched
FO 0.092
offset -0.12 SD
closest: State 5, r = 0.55
+0.65
0
-0.65
State 6
FO 0.063
offset -0.33 SD
r = 0.95
+0.43
0
-0.43
State 7
FO 0.011
offset +1.64 SD
r = 1.00
+2.11
0
-2.11
Unmatched
FO 0.097
offset -0.23 SD
closest: State 4, r = 0.54
+0.46
0
-0.46
Unmatched
FO 0.095
offset +0.16 SD
closest: State 5, r = 0.48
+0.56
0
-0.56
Unmatched
FO 0.093
offset -0.13 SD
closest: State 5, r = 0.53
+0.46
0
-0.46
Unmatched
FO 0.091
offset +0.07 SD
closest: State 3, r = 0.50
+0.68
0
-0.68
Unmatched
FO 0.091
offset -0.12 SD
closest: State 3, r = 0.27
+0.48
0
-0.48
Amplitude envelope relative to average (SD)

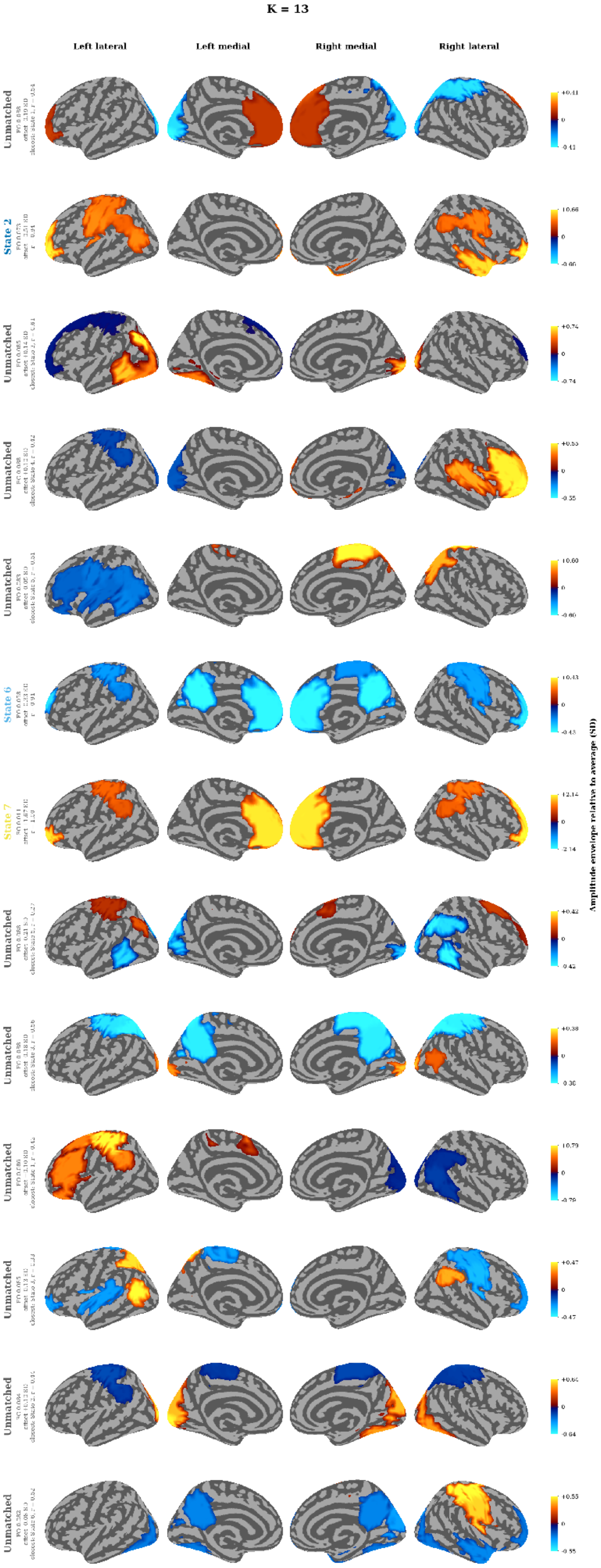

K = 13
Left lateral
Left medial
Right medial
Right lateral
Unmatched
FO 0.088
offset -0.19 SD
closest: State 1, r = 0.54
+0.41
0
-0.41
State 2
FO 0.073
offset +0.51 SD
r = 0.94
+0.66
0
-0.66
Unmatched
FO 0.085
offset +0.14 SD
closest: State 3, r = 0.61
+0.74
0
-0.74
Unmatched
FO 0.088
offset +0.10 SD
closest: State 4, r = 0.42
+0.55
0
-0.55
Unmatched
FO 0.083
offset -0.05 SD
closest: State 5, r = 0.51
+0.60
0
-0.60
State 6
FO 0.058
offset -0.33 SD
r = 0.91
+0.43
0
-0.43
State 7
FO 0.011
offset +1.67 SD
r = 1.00
+2.14
0
-2.14
Unmatched
FO 0.088
offset -0.21 SD
closest: State 5, r = 0.27
+0.42
0
-0.42
Unmatched
FO 0.088
offset -0.18 SD
closest: State 3, r = 0.56
+0.38
0
-0.38
Unmatched
FO 0.086
offset +0.10 SD
closest: State 1, r = 0.42
+0.79
0
-0.79
Unmatched
FO 0.085
offset -0.13 SD
closest: State 3, r = 0.33
+0.47
0
-0.47
Unmatched
FO 0.084
offset +0.10 SD
closest: State 2, r = 0.44
+0.64
0
-0.64
Unmatched
FO 0.082
offset -0.08 SD
closest: State 6, r = 0.52
+0.55
0
-0.55
Amplitude envelope relative to average (SD)

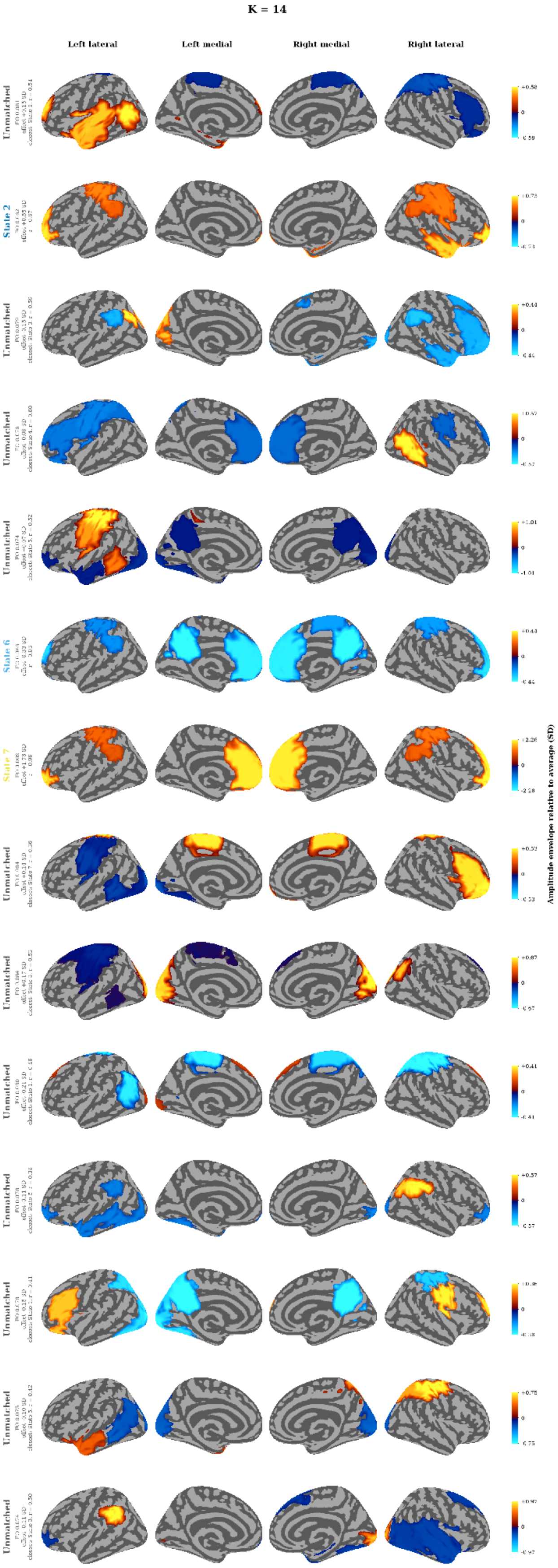


***Figure S2*. State maps for solutions with 4 to 14 states.** Each panel shows one solution, drawn as in Figure 2: for each state, the quarter of parcels with the highest and the quarter with the lowest spatial pattern, coloured by the relative envelope on a scale specific to the state and symmetric about zero. States are ordered by the state of the analysed solution they match one to one. A state matched at $r \geq 0.7$ is labelled and coloured as that state, with the correlation beneath its label; other states are labelled as unmatched, in grey, with their closest state of the analysed solution. FO, group-mean fractional occupancy; offset, mean of the relative envelope across parcels. The analysed seven-state solution appears in Figure 2.

#### S2.3 Stability of the seven-state solution across inferences

Variational inference of a hidden Markov model can reach different solutions from different starting points (Vidaurre et al., 2019; Alonso & Vidaurre, 2023). We therefore ran the seven-state inference six times on the same 39 participants with identical options, setting the random seed to 1–6 (runs 1–6), analysed the run with the lowest free energy (run 5), and compared the other five with it (Tables S3 and S4).

Free energy ranged from $7.18035 \times 10^8$ (run 5) to $7.18342 \times 10^8$ (run 4). State 7 had a matched state with $r = 1.00$ in four of the five other runs, and State 6 in all five ($r = 0.95–0.98$). State 2 was matched at $r = 0.84–0.95$ in four runs and State 3 at $r = 0.64–0.90$ in all five. States 1, 4 and 5 were matched less consistently (State 1, $r = 0.30–0.77$; State 4, $r = 0.10–0.45$; State 5, $r = 0.17–0.88$).

***Table S3.*** **Free energy of repeated seven-state inferences.**

| Inference | Free energy ($\times 10^8$) | Training cycles |
| --- | --- | --- |
| Run 1 | 7.180366 | 42 |
| Run 2 | 7.181543 | 29 |
| Run 3 | 7.180426 | 90 |
| Run 4 | 7.183424 | 39 |
| Run 5 (analysed) | 7.180348 | 66 |
| Run 6 | 7.182099 | 60 |

***Table S4.*** **Recurrence of each state across repeated seven-state inferences.** Entries are correlations with the one-to-one matched state, computed as in Table S2.

| State of the analysed solution | Run 1 | Run 2 | Run 3 | Run 4 | Run 6 |
| --- | --- | --- | --- | --- | --- |
| State 1 | 0.30 | 0.60 | 0.74 | 0.68 | 0.77 |
| State 2 | 0.84 | 0.95 | 0.95 | 0.89 | 0.47 |
| State 3 | 0.64 | 0.83 | 0.73 | 0.79 | 0.90 |
| State 4 | 0.17 | 0.10 | 0.45 | 0.42 | 0.34 |
| State 5 | 0.88 | 0.83 | 0.87 | 0.17 | 0.67 |
| State 6 | 0.95 | 0.98 | 0.98 | 0.97 | 0.98 |
| State 7 | 1.00 | 1.00 | 1.00 | 0.29 | 1.00 |

Spatial correlation is one test of correspondence; a second is whether two states occupy the same moments of the recording. For each state of the analysed solution, Table S5 gives the largest percentage of its samples that fall in any single state of a repeated inference, comparing the Viterbi paths of the two inferences sample by sample.

***Table S5.*** **Temporal overlap with repeated seven-state inferences.** Percentage of each state's samples assigned to its most overlapping state in the repeated inference.

| State of the analysed solution | Run 1 | Run 2 | Run 3 | Run 4 | Run 6 |
|---|---|---|---|---|---|
| State 1 | 49.5 | 53.5 | 61.1 | 60.9 | 66.4 |
| State 2 | 86.2 | 89.1 | 88.8 | 64.6 | 48.0 |
| State 3 | 51.0 | 64.7 | 58.7 | 36.5 | 44.2 |
| State 4 | 34.3 | 29.8 | 44.5 | 43.0 | 43.3 |
| State 5 | 65.9 | 64.5 | 67.7 | 29.9 | 47.3 |
| State 6 | 89.1 | 91.1 | 91.3 | 81.8 | 80.5 |
| State 7 | 98.2 | 98.9 | 98.5 | 98.2 | 99.4 |

In every other run, at least 98.2% of State 7's samples and at least 80.5% of State 6's samples fell in a single state. State 2 reached 86.2–89.1% in three runs (64.6% and 48.0% in runs 4 and 6); States 1, 3, 4 and 5 ranged from 29.8% to 67.7%.

#### S2.4 Spatial profiles of the seven states

For each state, the model estimates a mean amplitude envelope at each of the 38 parcels, in standard deviations (SD) of the standardised parcel time courses, together with a variance at each parcel. We obtained the relative amplitude envelope of a state by subtracting, at each parcel, the mean envelope of all seven states weighted by their group-mean fractional occupancy; a positive value thus indicates a higher envelope in that state than in the recording as a whole. We defined a state's offset as the mean of its relative envelope across the 38 parcels, and its spatial pattern as the relative envelope minus the offset. Figure 2 shows, for each state, the parcels where its pattern is highest and lowest, coloured by the relative envelope.

The relative envelope was positive at every parcel for States 2 (offset +0.31 SD) and 7 (+1.23 SD) and negative at every parcel for State 6 (-0.30 SD), whereas States 1, 3, 4 and 5 had offsets between -0.10 and +0.03 SD (Table S6). The patterns of States 2, 6 and 7 correlated strongly with one another ($|r|$ = 0.86 to 0.91), and the correlations among the patterns of States 1, 3, 4 and 5 ranged from -0.44 to -0.22 (Table S7). By construction, the occupancy-weighted sum of the seven patterns is zero at every parcel; negative correlations between patterns therefore arise in part from this constraint.

Table S8 gives every state's pattern at every parcel, with the region label, hemisphere and MNI coordinates of each parcel from the label table distributed with osl-dynamics for this parcellation (Colclough et al., 2015; Gohil et al., 2024). To confirm that the table matched the parcellation volume used here, we compared parcel centroids: each parcel's centroid lay within 9.8 mm of its listed coordinates (median 4.1 mm), and its own row was nearer than any other row by at least 13.6 mm.

***Table S6.*** **Spatial profile of each state.** Occupancy is the group-mean fractional occupancy. The offset and the relative envelope are in SD of the standardised parcel time courses; the spread is the SD of the spatial pattern across the 38 parcels. The variance is the observation-model variance in standardised units, summarised across parcels.

| State | Occupancy (%) | Offset (SD) | Relative envelope, min to max (SD) | Spread of pattern (SD) | Variance, mean | Variance, range |
| --- | --- | --- | --- | --- | --- | --- |
| 1 | 17.1 | -0.100 | -0.32 to +0.16 | 0.159 | 0.78 | 0.57–1.06 |
| 2 | 16.9 | +0.313 | +0.15 to +0.43 | 0.068 | 1.27 | 1.11–1.36 |
| 3 | 16.5 | -0.037 | -0.23 to +0.38 | 0.185 | 0.83 | 0.62–1.21 |
| 4 | 16.5 | -0.094 | -0.31 to +0.30 | 0.166 | 0.78 | 0.58–1.19 |
| 5 | 15.8 | +0.032 | -0.20 to +0.58 | 0.196 | 0.90 | 0.65–1.40 |
| 6 | 15.1 | -0.298 | -0.39 to -0.18 | 0.048 | 0.48 | 0.34–0.68 |
| 7 | 2.1 | +1.227 | +0.78 to +1.59 | 0.198 | 3.89 | 2.54–5.19 |

***Table S7*. Correlations between the spatial patterns of the seven states,** across the 38 parcels.

| | State 1 | State 2 | State 3 | State 4 | State 5 | State 6 | State 7 |
| --- | --- | --- | --- | --- | --- | --- | --- |
| State 1 | — | 0.45 | -0.39 | -0.44 | -0.24 | -0.44 | 0.51 |
| State 2 | 0.45 | — | -0.06 | 0.24 | -0.83 | -0.91 | 0.86 |
| State 3 | -0.39 | -0.06 | — | -0.31 | -0.37 | 0.27 | -0.30 |
| State 4 | -0.44 | 0.24 | -0.31 | — | -0.22 | -0.35 | 0.15 |
| State 5 | -0.24 | -0.83 | -0.37 | -0.22 | — | 0.65 | -0.53 |
| State 6 | -0.44 | -0.91 | 0.27 | -0.35 | 0.65 | — | -0.87 |
| State 7 | 0.51 | 0.86 | -0.30 | 0.15 | -0.53 | -0.87 | — |

***Table S8.*** **Spatial pattern of each state at each parcel,** in SD. Hemisphere: L, left; R, right; M, midline. Coordinates are MNI centroids in mm.

| Parcel | Region | Hemisphere | x | y | z | State 1 | State 2 | State 3 | State 4 | State 5 | State 6 | State 7 |
|---|---|---|---|---|---|---|---|---|---|---|---|---|
| 1 | Primary / Early Visual Cortex (dorsal) | L | -10 | -87 | 23 | -0.16 | -0.00 | +0.36 | -0.11 | -0.10 | +0.02 | -0.06 |
| 2 | Primary / Early Visual Cortex (dorsal) | R | 10 | -87 | 23 | -0.14 | -0.00 | +0.34 | -0.13 | -0.07 | -0.00 | -0.00 |
| 3 | Ventral Visual / Fusiform | L | -37 | -77 | -5 | +0.03 | +0.05 | +0.19 | -0.11 | -0.20 | -0.00 | +0.23 |
| 4 | Ventral Visual / Fusiform | R | 37 | -77 | -5 | -0.14 | +0.06 | -0.01 | +0.27 | -0.21 | -0.01 | +0.22 |
| 5 | Inferior Frontal Cortex (ventrolateral) | L | -53 | -10 | 29 | +0.23 | -0.06 | -0.04 | -0.20 | +0.06 | +0.04 | -0.22 |
| 6 | Inferior Frontal Cortex (ventrolateral) | R | 54 | -10 | 29 | -0.03 | -0.08 | -0.15 | +0.05 | +0.21 | +0.05 | -0.14 |
| 7 | Lateral / Inferior Temporal Cortex | L | -54 | -22 | 6 | +0.19 | -0.01 | +0.02 | -0.16 | -0.06 | +0.00 | +0.05 |
| 8 | Lateral / Inferior Temporal Cortex | R | 55 | -22 | 6 | -0.06 | +0.03 | -0.10 | +0.28 | -0.12 | -0.04 | +0.07 |
| 9 | Superior Parietal / Dorsal Parietal | L | -38 | -26 | 57 | -0.11 | -0.16 | -0.11 | -0.20 | +0.55 | +0.11 | -0.33 |
| 10 | Superior Parietal / Dorsal Parietal | R | 38 | -26 | 57 | -0.19 | -0.14 | -0.19 | +0.03 | +0.49 | +0.08 | -0.25 |
| 11 | Precuneus / Superior Medial Parietal | L | -23 | -61 | 54 | -0.14 | -0.05 | -0.01 | +0.08 | +0.15 | +0.02 | -0.12 |
| 12 | Precuneus / Superior Medial Parietal | R | 23 | -60 | 54 | -0.21 | -0.08 | -0.09 | +0.10 | +0.29 | +0.04 | -0.16 |
| 13 | Lateral Occipital Cortex | L | -47 | -67 | 9 | -0.02 | -0.02 | +0.33 | -0.15 | -0.14 | +0.04 | -0.22 |
| 14 | Lateral Occipital Cortex | R | 47 | -67 | 9 | -0.17 | +0.03 | -0.06 | +0.39 | -0.16 | -0.03 | -0.06 |
| 15 | Intraparietal / Temporal-Parieto-Occipital junction | L | -36 | -74 | 37 | -0.12 | -0.02 | +0.32 | -0.17 | -0.01 | +0.03 | -0.16 |
| 16 | Intraparietal / Temporal-Parieto-Occipital junction | R | 36 | -74 | 38 | -0.22 | -0.00 | +0.05 | +0.11 | +0.10 | -0.00 | -0.14 |
| 17 | Anterior Ventral Temporal / Temporal Pole | L | -51 | -6 | -17 | +0.23 | +0.07 | -0.06 | -0.13 | -0.12 | -0.02 | +0.09 |
| 18 | Anterior Ventral Temporal / Temporal Pole | R | 51 | -5 | -17 | +0.09 | +0.07 | -0.15 | +0.07 | -0.11 | -0.02 | +0.19 |
| 19 | Supplementary Motor Area / Medial Motor | L | -11 | -29 | 65 | -0.02 | -0.10 | -0.13 | -0.14 | +0.38 | +0.05 | -0.12 |
| 20 | Supplementary Motor Area / Medial Motor | R | 11 | -29 | 65 | -0.10 | -0.11 | -0.14 | -0.12 | +0.44 | +0.07 | -0.10 |
| 21 | Inferior Parietal (angular / supramarginal) | L | -56 | -47 | 34 | -0.07 | -0.11 | +0.27 | -0.22 | +0.09 | +0.10 | -0.45 |
| 22 | Inferior Parietal (angular / supramarginal) | R | 56 | -47 | 34 | -0.17 | -0.04 | -0.11 | +0.38 | -0.03 | +0.03 | -0.40 |

| Parcel | Region | Hemisphere | x | y | z | State 1 | State 2 | State 3 | State 4 | State 5 | State 6 | State 7 |
|---|---|---|---|---|---|---|---|---|---|---|---|---|
| 23 | Inferior Frontal / Ventrolateral PFC | L | -42 | 30 | 12 | +0.26 | +0.02 | -0.08 | -0.13 | -0.07 | -0.03 | +0.05 |
| 24 | Inferior Frontal / Ventrolateral PFC | R | 43 | 30 | 12 | -0.01 | +0.04 | -0.16 | +0.24 | -0.09 | -0.04 | +0.17 |
| 25 | Occipital pole / Primary Visual Cortex (ventral) | L | -20 | -94 | 6 | -0.18 | -0.00 | +0.41 | -0.03 | -0.22 | +0.04 | -0.11 |
| 26 | Occipital pole / Primary Visual Cortex (ventral) | R | 21 | -94 | 7 | -0.19 | +0.01 | +0.39 | +0.02 | -0.23 | -0.00 | -0.03 |
| 27 | Superior Frontal / Dorsomedial PFC | L | -23 | 10 | 56 | +0.18 | -0.04 | -0.12 | -0.11 | +0.08 | +0.01 | -0.05 |
| 28 | Superior Frontal / Dorsomedial PFC | R | 23 | 10 | 56 | +0.08 | -0.01 | -0.16 | +0.02 | +0.06 | -0.01 | +0.12 |
| 29 | Superior Dorsolateral Prefrontal Cortex | L | -15 | 37 | 47 | +0.22 | +0.04 | -0.12 | -0.09 | -0.05 | -0.02 | +0.08 |
| 30 | Superior Dorsolateral Prefrontal Cortex | R | 15 | 37 | 47 | +0.23 | +0.05 | -0.13 | -0.07 | -0.08 | -0.05 | +0.24 |
| 31 | Orbital / Polar Frontal Cortex | L | -32 | 52 | -5 | +0.25 | +0.12 | -0.12 | -0.11 | -0.13 | -0.06 | +0.27 |
| 32 | Orbital / Polar Frontal Cortex | R | 33 | 52 | -5 | +0.21 | +0.11 | -0.15 | -0.05 | -0.12 | -0.07 | +0.36 |
| 33 | Temporo-parietal junction / posterior STS | L | -58 | -48 | -1 | +0.16 | +0.03 | +0.14 | -0.19 | -0.14 | -0.01 | +0.01 |
| 34 | Temporo-parietal junction / posterior STS | R | 58 | -47 | -1 | -0.14 | +0.03 | +0.05 | +0.21 | -0.16 | +0.00 | +0.00 |
| 35 | Medial Prefrontal / Anterior Cingulate | L | -21 | 55 | 20 | +0.14 | +0.07 | -0.17 | +0.00 | -0.03 | -0.05 | +0.25 |
| 36 | Medial Prefrontal / Anterior Cingulate | R | 21 | 55 | 20 | +0.07 | +0.07 | -0.19 | +0.15 | -0.08 | -0.06 | +0.28 |
| 37 | Posterior Cingulate / Midline Precuneus | M | 0 | -60 | 34 | -0.14 | +0.05 | -0.02 | +0.20 | -0.04 | -0.09 | +0.20 |
| 38 | Anterior Cingulate / Medial Prefrontal (midline) | M | 0 | 45 | 10 | +0.15 | +0.09 | -0.13 | +0.02 | -0.10 | -0.08 | +0.24 |

#### S2.5 Temporal properties of the seven states

***Table S9.*** **Temporal properties of each state.** Values are means (SD) across the 39 participants. Lifetimes and intervals include every visit (Section S3). The variance is the observation-model variance averaged across parcels; it is a single estimate per state, so it has no SD. Fractional occupancy sums to one within each participant, and transitions into the seven states sum to seven, so the state-wise values of these two measures are not independent.

| State | Occupancy (%) | Lifetime (ms) | Interval (ms) | Visits | Transitions into | Variance |
|---|---|---|---|---|---|---|
| 1 | 17.1 (4.2) | 45.5 (3.9) | 252 (175) | 5,444 (1,219) | 1.014 (0.033) | 0.78 |
| 2 | 16.9 (3.8) | 60.0 (6.0) | 316 (105) | 4,131 (990) | 1.071 (0.040) | 1.27 |
| 3 | 16.5 (3.0) | 47.5 (3.7) | 255 (98) | 5,071 (973) | 1.006 (0.016) | 0.83 |
| 4 | 16.5 (3.5) | 45.2 (3.6) | 252 (129) | 5,279 (1,095) | 1.008 (0.026) | 0.78 |
| 5 | 15.8 (3.4) | 48.6 (4.9) | 278 (99) | 4,720 (1,005) | 0.999 (0.017) | 0.90 |
| 6 | 15.1 (13.8) | 61.9 (63.0) | 418 (184) | 3,368 (1,128) | 0.971 (0.072) | 0.48 |
| 7 | 2.1 (1.5) | 69.2 (36.6) | 4,672 (2,971) | 429 (239) | 0.932 (0.035) | 3.89 |

We tested differences between states within the externalising models, whose state intercepts are each state's mean at the sample's mean externalising score and age. The omnibus test is a participant-clustered Wald test that the seven intercepts are equal; pairwise contrasts use the same covariance and are corrected by Benjamini–Hochberg across the 21 pairs of each measure. Inference is by 10,000 permutations of each participant's seven values among states. All four measures differed between states (Table S10).

***Table S10.*** **Differences between states.** Pairs are listed as state–state.

| Measure | Wald $\chi^2(6)$ | Permutation $p$ | Pairs significant (BH) | Pairs not significant |
|---|---|---|---|---|
| Fractional occupancy | 18,734.5 | 0.0001 | 7 of 21 | 1–2, 1–3, 1–4, 1–6, 2–3, 2–4, 2–5, 2–6, 3–4, 3–5, 3–6, 4–5, 4–6, 5–6 |
| Transitions into a state | 488.6 | 0.0001 | 18 of 21 | 1–3, 1–4, 3–4 |
| Lifetime | 293.9 | 0.0001 | 12 of 21 | 1–4, 1–6, 2–6, 2–7, 3–5, 3–6, 4–6, 5–6, 6–7 |
| Interval | 151.4 | 0.0004 | 17 of 21 | 1–3, 1–4, 1–5, 3–4 |

#### S3. Definitions of the state measures

**Fractional occupancy.** We took each participant's fractional occupancy of a state from the stationary distribution of their transition probability matrix, which the toolbox estimates from the posterior probabilities of consecutive pairs of states. The seven occupancies sum to one within each participant.

**Lifetime and interval.** We computed both by run-length encoding each participant's Viterbi path, with no minimum duration. A lifetime is the duration of one continuous visit to a state; an interval is the time from the end of one visit to the start of the next visit to the same state, so the periods before a participant's first visit and after their last are not intervals. Each participant contributes the mean of their own lifetimes and of their own intervals for each state. Applying no minimum duration means that no free parameter enters the definition, at the cost of retaining very brief visits; mean lifetimes are correspondingly shorter than under any thresholded definition. Every participant visited every state, so no value is missing.

**Transitions into a state.** We collapsed each participant's transition probability matrix to its column sums, giving the total probability of entering each state from any state, itself included. This is one pre-planned measure over seven states rather than a test of each of the 49 transitions, which this sample cannot estimate jointly. The column sums total exactly seven for every participant, so in this model any covariate that does not interact with state, here the age and sex main effects, is unidentifiable and is not reported.

**Entropy rate and switching rate.** The entropy rate is the uncertainty about the next state given the current one, computed per sample from each participant's transition matrix and multiplied by 250 to give nats per second. The switching rate is the number of state changes per second. The two correlated almost perfectly across participants ($r = 0.996$), so we tested the entropy rate and report the switching rate as a consistency check only.

**Maximum fractional occupancy** is the largest of a participant's seven occupancies, a summary of how far one state dominates their time course. We report it alongside the entropy rate but outside every correction family (Table S16).

**Units.** One sample is 4 ms at 250 Hz; lifetimes and intervals are converted to milliseconds by this factor.

### S4. Statistical models

#### S4.1 Model specification

We modelled each state measure (fractional occupancy, transitions into the state, lifetime and interval) with one model in which state is a within-participant factor and each state has its own slope on the individual-difference measure:

```
metric ~ C(state) + C(state):center(measure)
        + center(age) + center(age):center(measure) + C(sex)
```

where center() denotes mean-centring and C() categorical coding. This parameterisation gives each state's own slope, which is the quantity of interest; it is algebraically equivalent to treatment coding against a reference state. We fitted the models by ordinary least squares with standard errors clustered by participant, which accounts for the seven correlated rows each participant contributes without estimating a variance component (Liang & Zeger, 1986; Cameron & Miller, 2015). The entropy rate was modelled per participant:

```
entropy_rate ~ center(measure) * center(age) + C(sex)
```

Age and the individual-difference measure are mean-centred before entering any interaction; without centring, a variable and its own product term are correlated by construction (Section S4.4).

#### S4.2 Inference and multiple comparisons

Model residuals depart substantially from normality (Table S12), so we based inference on permutation, with 10,000 permutations per term and a fixed random seed. Each term is tested by permuting, across participants, a variable that the term involves, keeping each participant's seven rows together; the statistic is the $t$ value. The smallest attainable $p$ is therefore 0.0001.

Each individual-difference question forms one correction family of 31 terms: the 28 state slopes (four measures by seven states) and the three entropy rate terms. Within each family we applied Benjamini–Hochberg false discovery rate control at 0.05 (Benjamini & Hochberg, 1995), and report Westfall–Young step-down adjusted values beside it (Westfall & Young, 1993), built from the maximum $|t|$ across the family in each permutation. Section S5.2 reports alternative family definitions.

#### S4.3 Compositional constraint

Fractional occupancy sums to one within each participant, so the seven occupancy slopes sum to zero and only six are free; the same holds for transitions into each state, whose column sums total seven. The seven slopes for these two measures are therefore a pattern across states rather than seven independent estimates.

#### S4.4 Diagnostics

**Variance inflation.** The four state-measure models share one design matrix, so their variance inflation factors are identical (Table S11). Uncentred, they reach 91.68 for the age by externalising interaction; centring removes this non-essential collinearity, leaving every factor at or below 1.23. Factors for the state indicators are omitted, since mutually exclusive indicators inflate one another by construction.

***Table S11.*** **Variance inflation factors,** externalising models.

| Term | State-measure models, uncentred | centred | Entropy rate model, uncentred | centred |
| --- | --- | --- | --- | --- |
| Externalising | 32.32 (within each state) | 1.03 | 82.39 | 1.23 |
| Age | 3.60 | 1.14 | 3.60 | 1.14 |
| Age × externalising | 91.68 | 1.12 | 91.68 | 1.12 |
| Sex | 1.13 | 1.13 | 1.13 | 1.13 |

**Residual normality.** Every model departs from normality, the duration models most severely (Table S12). Rank-based inverse-normal and logarithmic transformations of the outcome were trialled but not used, because the transformation chosen can change which states appear significant; permutation inference requires no distributional assumption.

***Table S12.*** **Residual normality,** externalising models.

| Model | Shapiro–Wilk $W$ | $p$ |
| --- | --- | --- |
| Fractional occupancy | 0.695 | $< 0.0001$ |
| Transitions into state | 0.925 | $< 0.0001$ |
| Interval | 0.562 | $< 0.0001$ |
| Lifetime | 0.455 | $< 0.0001$ |
| Entropy rate | 0.730 | $< 0.0001$ |

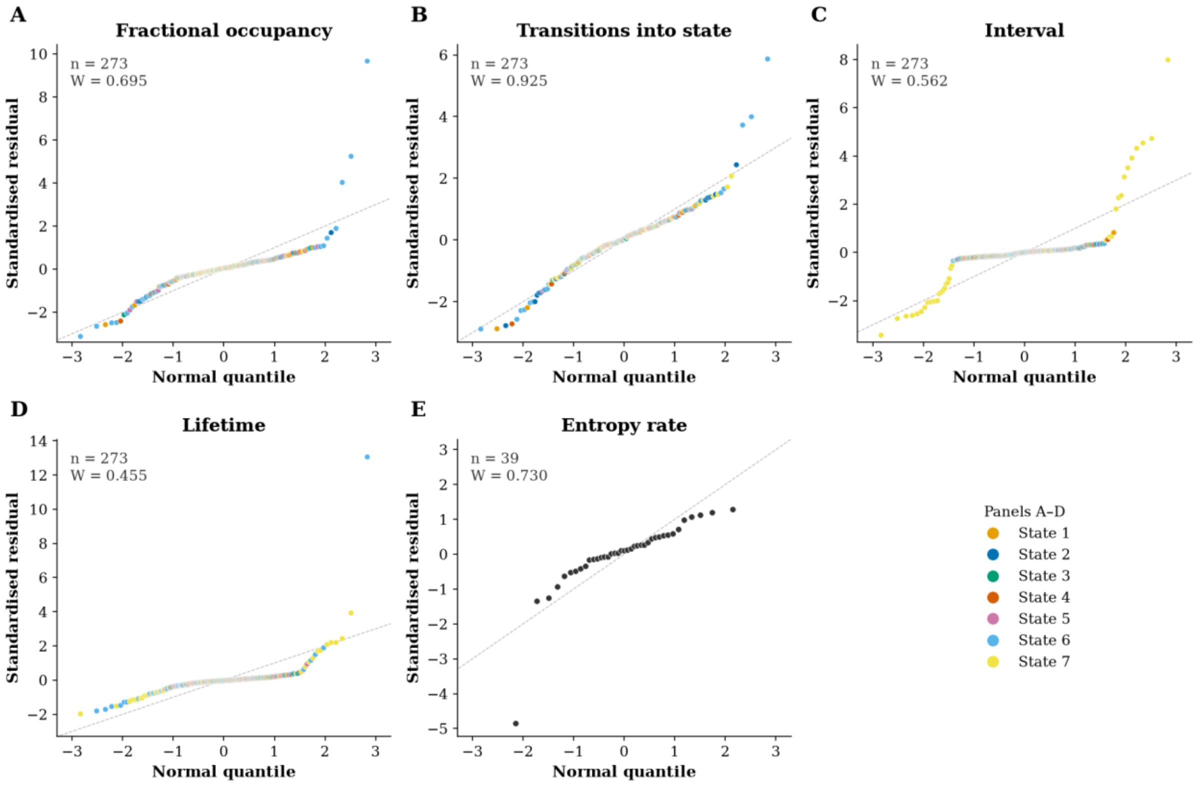


***Figure S3.*** **Residual quantile–quantile plots,** externalising models. Standardised residuals of each model against normal quantiles; the dashed line marks equality. Panels A–D pool the seven states of each state-measure model (273 residuals, coloured by state); panel E shows the entropy rate model (39 residuals). $W$, Shapiro–Wilk statistic (Table S12).

**Within-participant dependence.** Each participant contributes seven rows to a state-measure model. For fractional occupancy and transitions into a state, each participant's residuals sum to zero, so the between-participant variance is zero and a random intercept is inestimable, although individual rows remain correlated within participants (Table S13). Interval and lifetime show positive clustering. Clustered standard errors accommodate both patterns without requiring a random-effects structure that differs between the measures.

***Table S13.*** **Within-participant dependence of the residuals,** externalising models, from a direct decomposition of the residuals.

| Model | Between-participant variance | Within-participant variance | Ratio | Mean within-participant $r$ | Range of $r$ |
| --- | --- | --- | --- | --- | --- |
| Fractional occupancy | 0 | 0.00320 | 0.000 | -0.03 | -0.87 to +0.76 |
| Transitions into state | 0 | 0.00127 | 0.000 | -0.08 | -0.94 to +0.72 |
| Interval | 8,970 | 68,800 | 0.115 | +0.41 | -0.46 to +0.97 |
| Lifetime | 7.70 | 39.9 | 0.162 | +0.19 | -0.55 to +0.78 |

### S5. Individual differences: full results

In Tables S14, S18 and S20, each cell gives the uncorrected permutation $p$ with the Benjamini–Hochberg adjusted value in parentheses, adjusted across the 31 terms of the question. Values in bold survive correction.

#### S5.1 Externalising behaviour

***Table S14.* State measures and externalising behaviour.**

| Measure | State 1 | State 2 | State 3 | State 4 | State 5 | State 6 | State 7 |
|---|---|---|---|---|---|---|---|
| Fractional occupancy | **0.0001 (0.0005)** | 0.1615 (0.2503) | **0.0001 (0.0005)** | **0.0004 (0.0015)** | 0.0305 (0.0675) | **0.0001 (0.0005)** | **0.0009 (0.0031)** |
| Transitions into state | **0.0001 (0.0005)** | 0.1212 (0.2087) | **0.0002 (0.0009)** | **0.0012 (0.0037)** | 0.1516 (0.2473) | **0.0001 (0.0005)** | **0.0087 (0.0225)** |
| Interval | 0.5461 (0.6734) | 0.5865 (0.6734) | 0.6999 (0.7482) | 0.5775 (0.6734) | 0.6486 (0.7181) | **0.0029 (0.0082)** | **0.0113 (0.0269)** |
| Lifetime | 0.0503 (0.0974) | 0.2929 (0.4043) | 0.3130 (0.4043) | 0.2577 (0.3804) | 0.8924 (0.9222) | **0.0001 (0.0005)** | 0.1081 (0.1971) |

***Table S15.* Entropy rate and externalising behaviour.** The age term's null permutes age, so it has no Westfall–Young value.

| Term | $t$ | Uncorrected $p$ | Adjusted $p$ | Westfall–Young step-down $p$ |
|---|---|---|---|---|
| Entropy rate ~ externalising | -2.02 | 0.0490 | 0.0974 | 0.2893 |
| Entropy rate ~ age | 0.01 | 0.9925 | 0.9925 | not in family |
| Entropy rate ~ age × externalising | -1.03 | 0.3110 | 0.4043 | 0.8143 |

***Table S16.* Measures outside the correction family.** Uncorrected permutation $p$.

| Term | $t$ | Uncorrected $p$ |
|---|---|---|
| Maximum fractional occupancy ~ externalising | 1.07 | 0.2967 |
| Switching rate ~ externalising | -2.15 | 0.0367 |

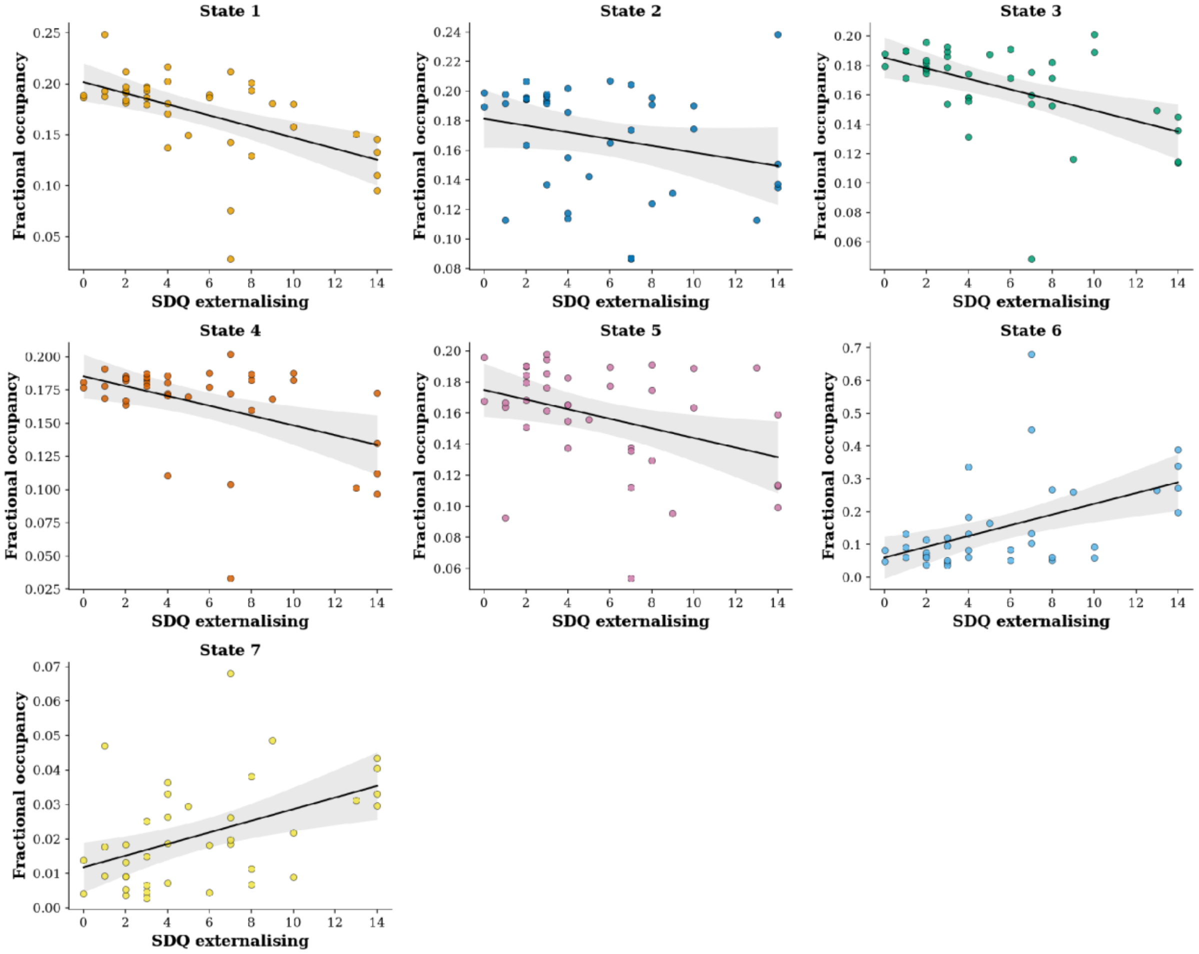


***Figure S4.*** **Fractional occupancy and externalising behaviour, all seven states.** Fractional occupancy of each state against the SDQ Externalising score. Each point is one participant. The line and shaded band show a least-squares fit and its 95% confidence interval, without adjustment for covariates.

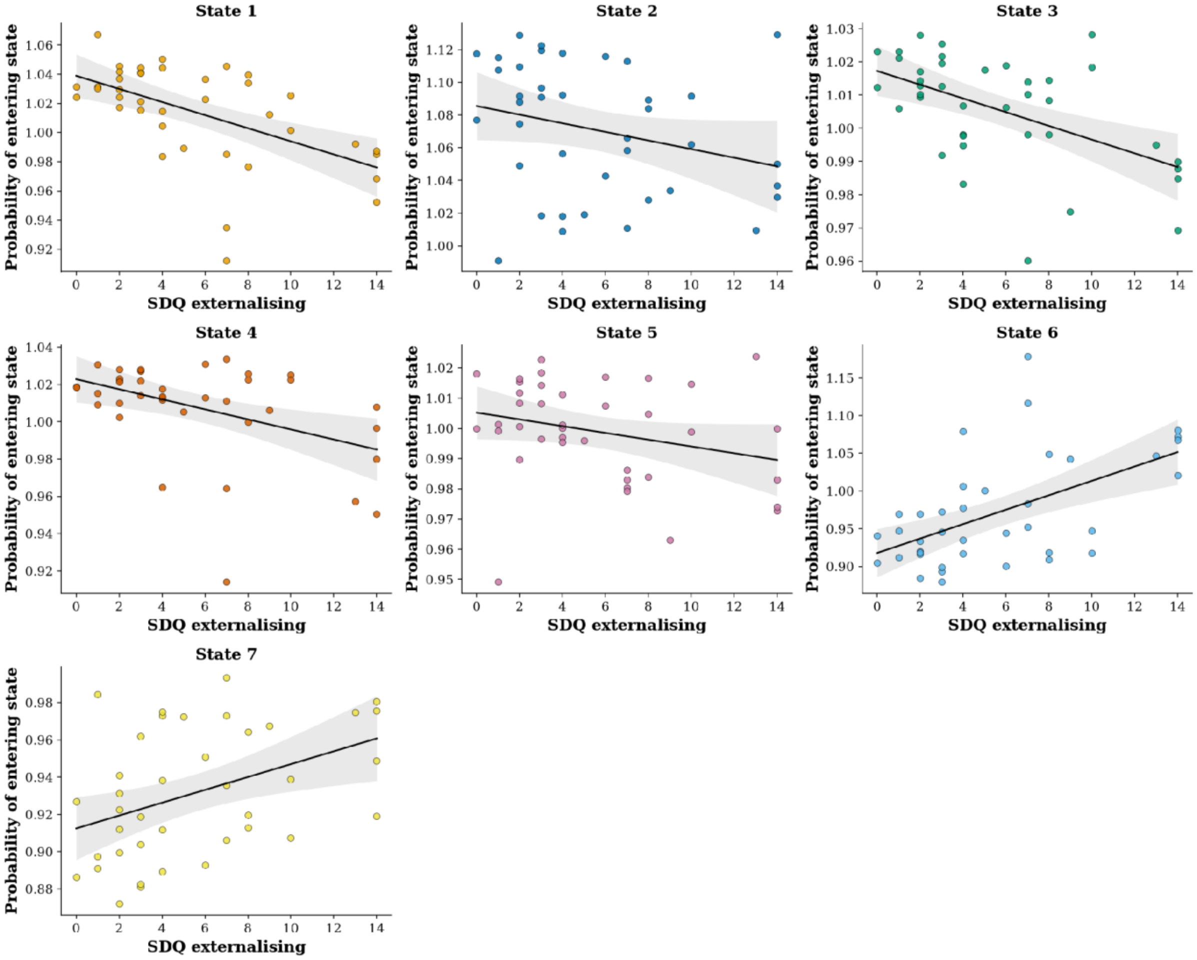


***Figure S5.*** **Transitions into each state and externalising behaviour, all seven states.** The probability of entering each state from any state, itself included (the column sum of the transition probability matrix), against the SDQ Externalising score. Each point is one participant. The line and shaded band show a least-squares fit and its 95% confidence interval, without adjustment for covariates.

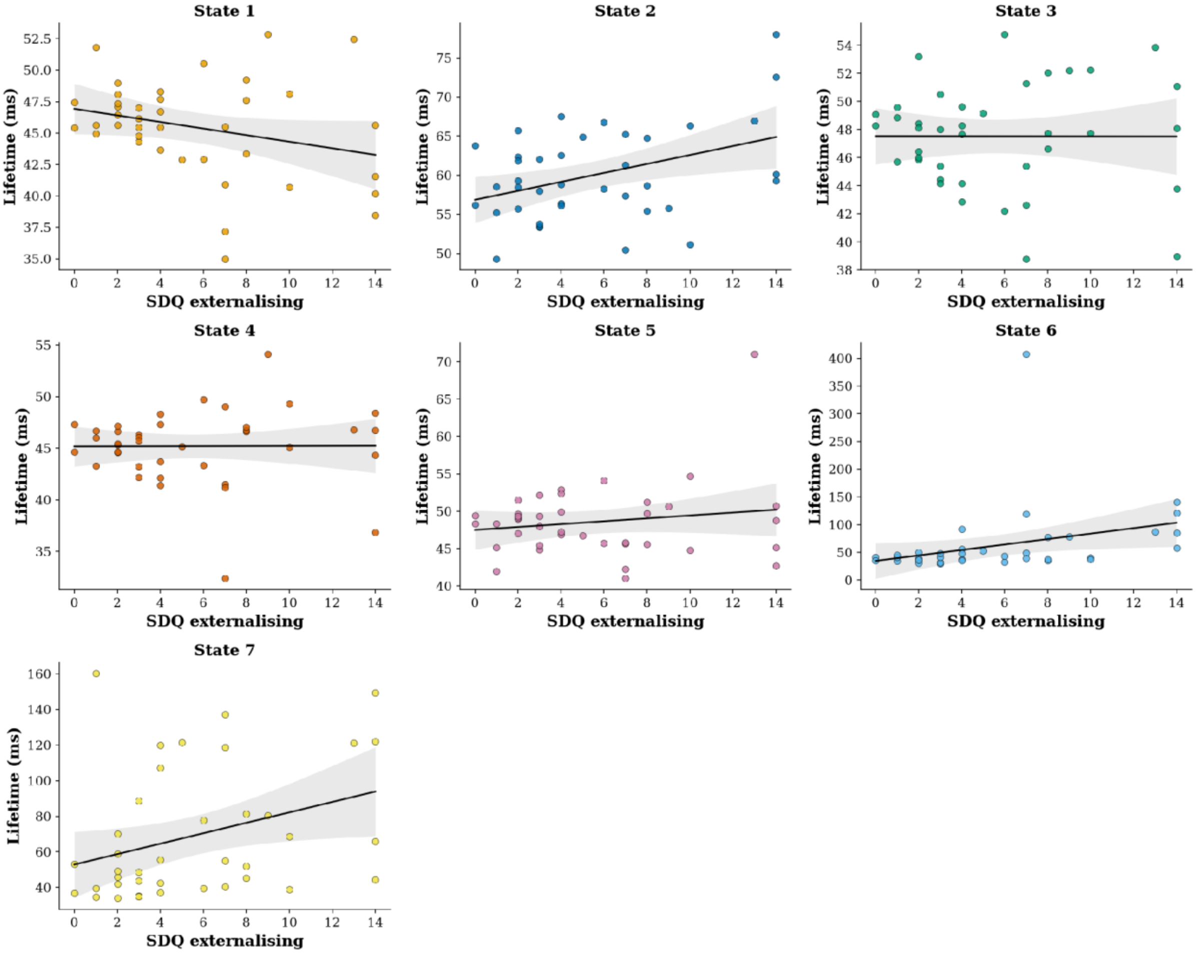


***Figure S6*. Mean lifetime and externalising behaviour, all seven states.** Mean lifetime of each state against the SDQ Externalising score. Lifetimes are in milliseconds. Each point is one participant. The line and shaded band show a least-squares fit and its 95% confidence interval, without adjustment for covariates.

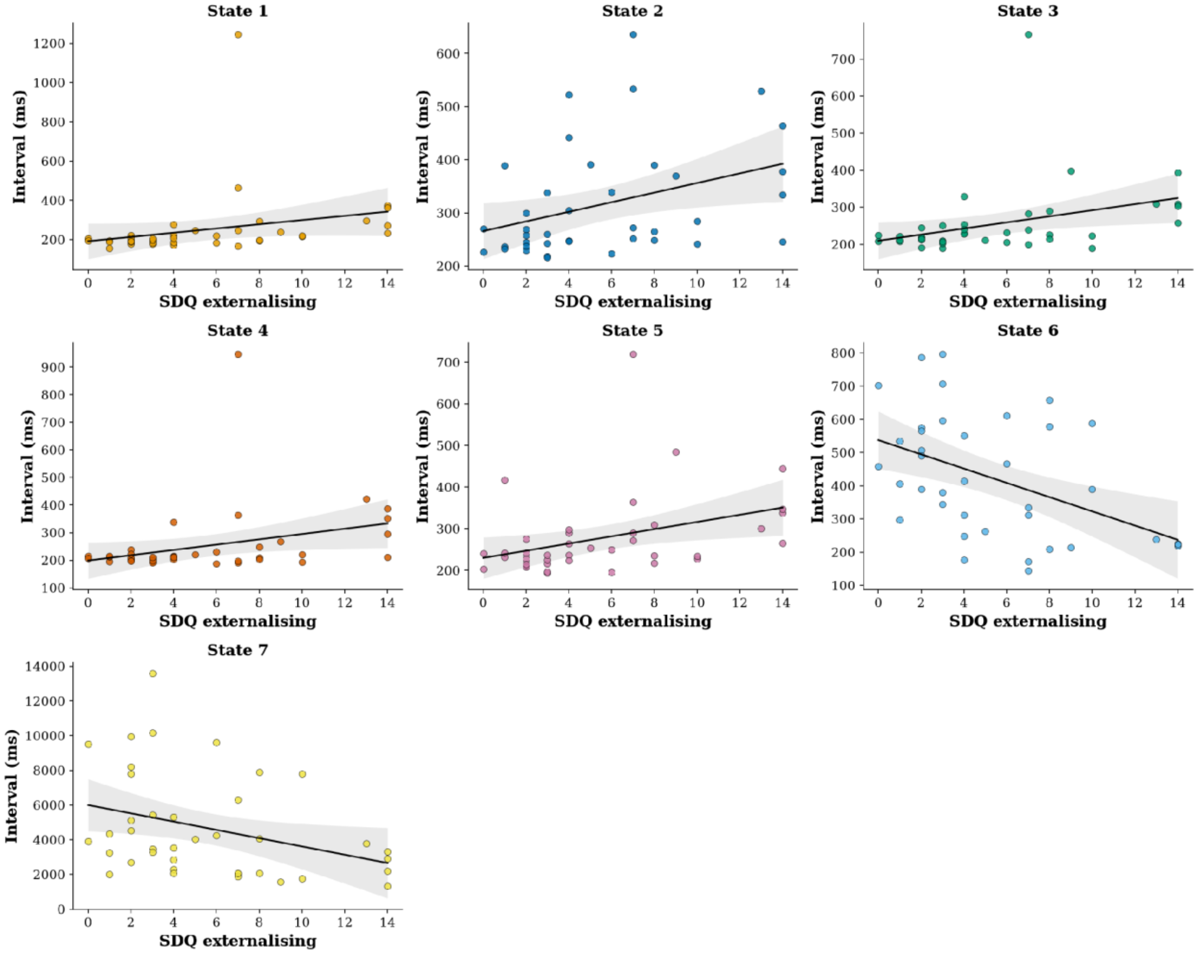


***Figure S7.*** **Mean interval and externalising behaviour, all seven states.** Mean interval of each state against the SDQ Externalising score. Intervals are in milliseconds. Each point is one participant. The line and shaded band show a least-squares fit and its 95% confidence interval, without adjustment for covariates.

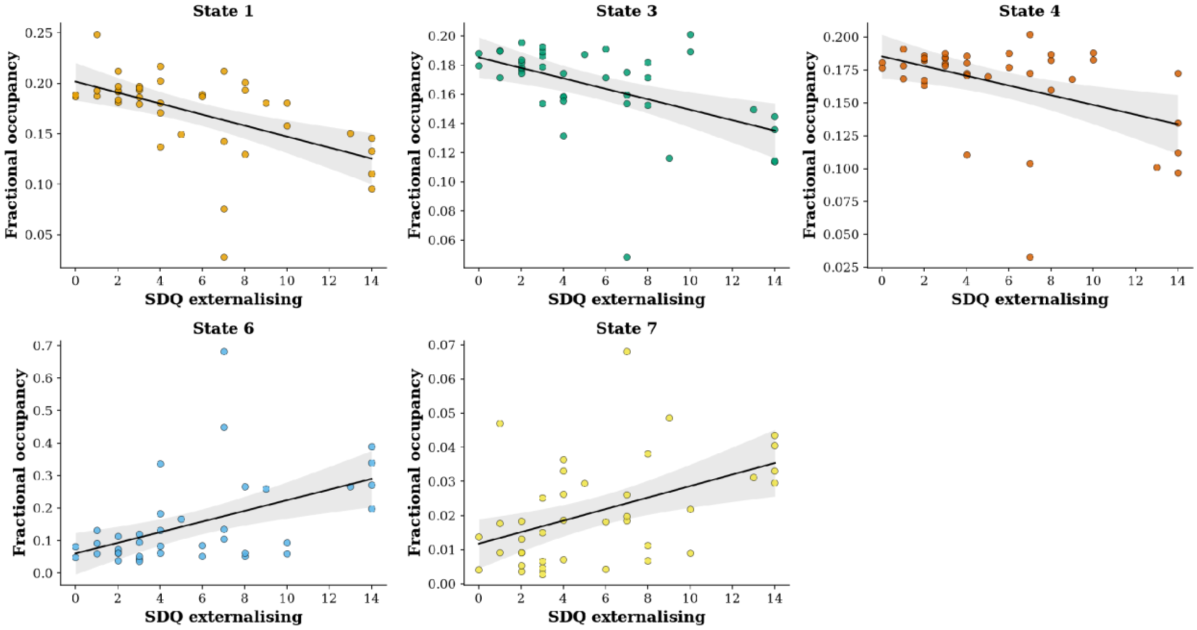


***Figure S8.*** **Fractional occupancy of the states associated with externalising behaviour.** The five states whose occupancy was associated with the SDQ Externalising score after Benjamini–

Hochberg correction across the 31 terms. Each point is one participant. The line and shaded band show a least-squares fit and its 95% confidence interval, without adjustment for covariates.

#### S5.2 Sensitivity analyses

**Correction family.** The reported analysis corrects across the 31 terms of each question. We repeated the correction within each measure separately (families of seven state terms, and three entropy rate terms), across all three questions pooled (93 terms), and by Westfall–Young step-down. For externalising behaviour, 13 terms were significant per question, 14 per measure, 11 in the pooled family and 12 under Westfall–Young (Table S17; Figure S9). Eleven terms were significant under all four: occupancy of States 1, 3, 4, 6 and 7, transitions into States 1, 3, 4 and 6, and the lifetime and interval of State 6. Internalising behaviour and fluid reasoning yielded no significant term under any definition.

**Most extreme participant.** Excluding the participant with the most extreme subject-level profile (Section S1), as specified before the results were examined, left 14 significant externalising terms: every term significant in the full sample kept its verdict, and the entropy rate became significant (adjusted $p = 0.0080$). Internalising behaviour and fluid reasoning remained without a significant term.

***Table S17.*** **Externalising behaviour under alternative corrections.** Adjusted $p$ under each scheme; bold, below 0.05. The last column is the per-question adjusted value with the most extreme participant excluded.

| Term | Uncorrected $p$ | Per question (31) | Per measure | All pooled (93) | Westfall–Young | Without most extreme participant |
| --- | --- | --- | --- | --- | --- | --- |
| Fractional occupancy, state 1 | 0.0001 | **0.0005** | **0.0002** | **0.0015** | **0.0001** | **0.0010** |
| Fractional occupancy, state 2 | 0.1615 | 0.2503 | 0.1615 | 0.3169 | 0.5563 | 0.2884 |
| Fractional occupancy, state 3 | 0.0001 | **0.0005** | **0.0002** | **0.0015** | **0.0007** | **0.0021** |
| Fractional occupancy, state 4 | 0.0004 | **0.0015** | **0.0007** | **0.0046** | **0.0176** | **0.0058** |
| Fractional occupancy, state 5 | 0.0305 | 0.0675 | **0.0356** | 0.1387 | 0.1297 | 0.0839 |
| Fractional occupancy, state 6 | 0.0001 | **0.0005** | **0.0002** | **0.0015** | **0.0001** | **0.0012** |
| Fractional occupancy, state 7 | 0.0009 | **0.0031** | **0.0013** | **0.0093** | **0.0036** | **0.0072** |
| Transitions into state, state 1 | 0.0001 | **0.0005** | **0.0003** | **0.0015** | **0.0001** | **0.0010** |
| Transitions into state, state 2 | 0.1212 | 0.2087 | 0.1414 | 0.2836 | 0.4845 | 0.2199 |
| Transitions into state, state 3 | 0.0002 | **0.0009** | **0.0005** | **0.0027** | **0.0017** | **0.0035** |
| Transitions into state, state 4 | 0.0012 | **0.0037** | **0.0021** | **0.0112** | **0.0277** | **0.0080** |
| Transitions into state, state 5 | 0.1516 | 0.2473 | 0.1516 | 0.3065 | 0.5563 | 0.2662 |
| Transitions into state, state 6 | 0.0001 | **0.0005** | **0.0003** | **0.0015** | **0.0001** | **0.0010** |

| Term | Uncorrected *p* | Per question (31) | Per measure | All pooled (93) | Westfall–Young | Without most extreme participant |
|---|---|---|---|---|---|---|
| Transitions into state, state 7 | 0.0087 | **0.0225** | **0.0122** | 0.0622 | **0.0375** | **0.0290** |
| Interval, state 1 | 0.5461 | 0.6734 | 0.6999 | 0.6641 | 0.8818 | 0.7586 |
| Interval, state 2 | 0.5865 | 0.6734 | 0.6999 | 0.6905 | 0.9228 | 0.7586 |
| Interval, state 3 | 0.6999 | 0.7482 | 0.6999 | 0.7749 | 0.9251 | 0.8491 |
| Interval, state 4 | 0.5775 | 0.6734 | 0.6999 | 0.6886 | 0.9171 | 0.7586 |
| Interval, state 5 | 0.6486 | 0.7181 | 0.6999 | 0.7356 | 0.9251 | 0.8096 |
| Interval, state 6 | 0.0029 | **0.0082** | **0.0203** | **0.0245** | **0.0288** | **0.0074** |
| Interval, state 7 | 0.0113 | **0.0269** | **0.0395** | 0.0751 | 0.0629 | **0.0290** |
| Lifetime, state 1 | 0.0503 | 0.0974 | 0.1760 | 0.1646 | 0.4845 | 0.2199 |
| Lifetime, state 2 | 0.2929 | 0.4043 | 0.3651 | 0.4514 | 0.8143 | 0.3431 |
| Lifetime, state 3 | 0.3130 | 0.4043 | 0.3651 | 0.4514 | 0.8143 | 0.7098 |
| Lifetime, state 4 | 0.2577 | 0.3804 | 0.3651 | 0.4279 | 0.8143 | 0.6912 |
| Lifetime, state 5 | 0.8924 | 0.9222 | 0.8924 | 0.9431 | 0.9251 | 0.9564 |
| Lifetime, state 6 | 0.0001 | **0.0005** | **0.0007** | **0.0015** | **0.0063** | **0.0012** |
| Lifetime, state 7 | 0.1081 | 0.1971 | 0.2522 | 0.2717 | 0.4126 | 0.2199 |
| Entropy rate, externalising | 0.0490 | 0.0974 | 0.1470 | 0.1646 | 0.2893 | **0.0080** |
| Entropy rate, age | 0.9925 | 0.9925 | 0.9925 | 0.9925 | n/a | 0.9053 |
| Entropy rate, age × externalising | 0.3110 | 0.4043 | 0.4665 | 0.4514 | 0.8143 | 0.2884 |

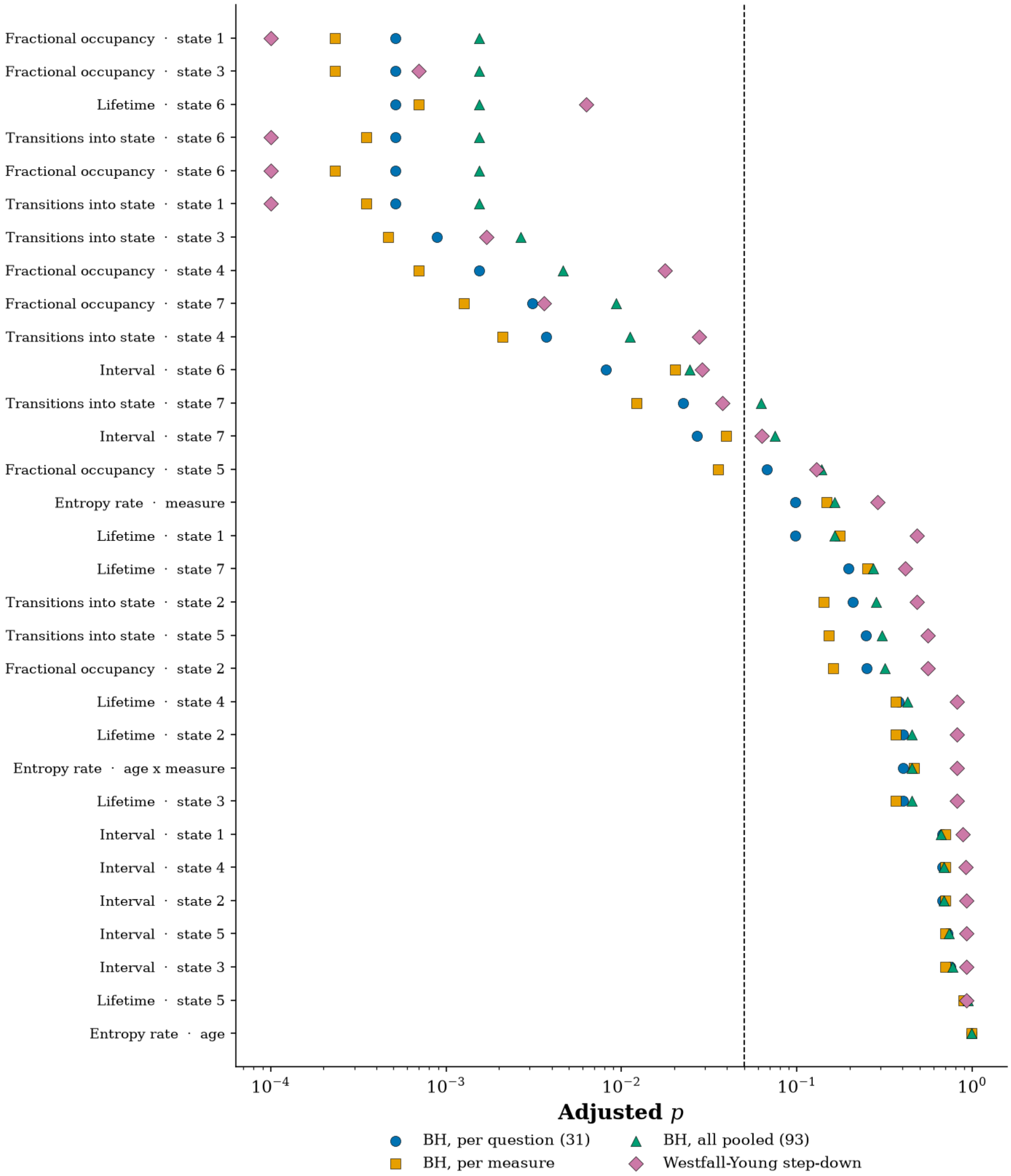


***Figure S9.* Sensitivity of the externalising results to the correction family.** Adjusted $p$ for each of the 31 terms under four schemes: Benjamini–Hochberg within the question (31 terms; the reported analysis), within each measure, and across the three questions pooled (93 terms), and Westfall–Young step-down. Terms are ordered by their adjusted $p$ in the reported analysis; the dashed line marks $p = .05$. The age term of the entropy rate model has no Westfall–Young value.

#### S5.3 Internalising behaviour

No term survived correction (smallest adjusted $p = 0.1917$).

***Table S18.* State measures and internalising behaviour.**

| Measure | State 1 | State 2 | State 3 | State 4 | State 5 | State 6 | State 7 |
| --- | --- | --- | --- | --- | --- | --- | --- |
| Fractional occupancy | 0.0330<br>(0.1917) | 0.5335<br>(0.7102) | 0.2762<br>(0.5351) | 0.4046<br>(0.6601) | 0.0531<br>(0.2057) | 0.1422<br>(0.3391) | 0.0323<br>(0.1917) |
| Transitions into state | 0.0419<br>(0.1917) | 0.5498<br>(0.7102) | 0.2652<br>(0.5351) | 0.5262<br>(0.7102) | 0.0343<br>(0.1917) | 0.1068<br>(0.2759) | 0.3256<br>(0.5607) |
| Interval | 0.9245<br>(0.9864) | 0.9781<br>(0.9864) | 0.9598<br>(0.9864) | 0.9864<br>(0.9864) | 0.6581<br>(0.8161) | 0.0433<br>(0.1917) | 0.0180<br>(0.1917) |
| Lifetime | 0.0251<br>(0.1917) | 0.3176<br>(0.5607) | 0.1011<br>(0.2759) | 0.1825<br>(0.4041) | 0.0777<br>(0.2408) | 0.5238<br>(0.7102) | 0.4429<br>(0.6864) |

***Table S19.* Entropy rate and internalising behaviour.**

| Term | $t$ | Uncorrected $p$ | Adjusted $p$ | Westfall–Young step-down $p$ |
| --- | --- | --- | --- | --- |
| Entropy rate ~ internalising | 0.18 | 0.8611 | 0.9864 | 0.9982 |
| Entropy rate ~ age | -0.28 | 0.7690 | 0.9169 | not in family |
| Entropy rate ~ age × internalising | -1.74 | 0.0713 | 0.2408 | 0.5272 |

#### S5.4 Fluid reasoning

No term survived correction (smallest adjusted $p = 0.1932$).

***Table S20.* State measures and fluid reasoning** (WASI-II Matrix Reasoning T-scores).

| Measure | State 1 | State 2 | State 3 | State 4 | State 5 | State 6 | State 7 |
| --- | --- | --- | --- | --- | --- | --- | --- |
| Fractional occupancy | 0.1266<br>(0.3214) | 0.4984<br>(0.5722) | 0.0569<br>(0.2259) | 0.3080<br>(0.3973) | 0.0583<br>(0.2259) | 0.1815<br>(0.3516) | 0.0080<br>(0.1932) |
| Transitions into state | 0.1223<br>(0.3214) | 0.4721<br>(0.5628) | 0.0187<br>(0.1932) | 0.3103<br>(0.3973) | 0.0265<br>(0.2054) | 0.1228<br>(0.3214) | 0.1516<br>(0.3357) |
| Interval | 0.2441<br>(0.3740) | 0.5337<br>(0.5909) | 0.2775<br>(0.3910) | 0.3204<br>(0.3973) | 0.2448<br>(0.3740) | 0.1636<br>(0.3381) | 0.0146<br>(0.1932) |
| Lifetime | 0.0369<br>(0.2259) | 0.6030<br>(0.6231) | 0.1281<br>(0.3214) | 0.2241<br>(0.3740) | 0.0531<br>(0.2259) | 0.1348<br>(0.3214) | 0.2223<br>(0.3740) |

***Table S21.* Entropy rate and fluid reasoning.**

| Term | $t$ | Uncorrected $p$ | Adjusted $p$ | Westfall–Young step-down $p$ |
| --- | --- | --- | --- | --- |
| Entropy rate ~ matrix reasoning | 1.18 | 0.2534 | 0.3740 | 0.8157 |
| Entropy rate ~ age | -0.50 | 0.6015 | 0.6231 | not in family |
| Entropy rate ~ age × matrix reasoning | 0.37 | 0.7227 | 0.7227 | 0.9306 |

### S6. Event-related fields

#### S6.1 Epochs and averages

Epochs ran from -200 to 800 ms around stimulus onset, band-pass filtered at 1–30 Hz, baseline corrected to -200–0 ms and sampled at 250 Hz. Condition labels came from the epoched files (Standard, Deviant 1, Deviant 2).

In five recordings the trigger channel logged 336 Deviant 2 events that were never presented. We identified them from the stimulus timing. Stimuli fell on a fixed lattice with a period of 1.2206 s, fitted to the Standard onsets of each recording. Each beat of the lattice carries one stimulus, and in the 35 unaffected recordings no two deviants fell fewer than three beats apart. Of the surplus epochs, 328 lay off the lattice or shared a beat with a Standard nearer to it, and the remaining eight fell fewer than three beats from another deviant. All 336 followed a Standard and carried the Deviant 2 code. After their removal, each of the five recordings had equal numbers of Deviant 1 and Deviant 2 epochs, as the design specifies. We also removed 52 epochs, one or two in each of 35 recordings, that did not sit on their beat: 17 were the first stimulus of a recording, 10–16 ms off the lattice; 33 lay 44–60 ms off it; and two shared a beat with an epoch nearer to it. We then re-averaged the remaining epochs for each participant and condition. Removing the surplus epochs changed the Deviant 2 averages of the five affected participants by 2.1 to 3.3 standard errors; the hidden Markov model does not use triggers and is unaffected.

#### S6.2 Physical units

During source reconstruction, each recording's sensor data had been scaled by a recording-specific normalisation factor, one per sensor type, which the downsampled files used for the event-related analysis inherited. We divided each recording's averages by its own factors, restoring femtotesla (magnetometers) and femtotesla per millimetre (gradiometers).

#### S6.3 Cluster tests

We formed three within-participant difference waves (Standard - Deviant 1, Standard - Deviant 2, Deviant 1 - Deviant 2) and tested each against zero, separately for magnetometers and gradiometers, by two-tailed cluster-based permutation (Maris & Oostenveld, 2007) in MNE-Python (Gramfort et al., 2013). The test ran from 0 to 800 ms with 10,000 sign-flip permutations, a cluster-forming threshold of $|t| \geq 2.0244$ ($p = 0.05$, two-tailed, df = 38), the standard Neuromag sensor adjacency and cluster mass as the statistic. We corrected the smallest cluster $p$ of the six tests by Benjamini–Hochberg, and defined a window from every cluster at $p < 0.05$ within a test that survived. All choices were fixed before any test ran. Four tests survived, defining five windows between 516 and 800 ms (Tables S22 and S23).

***Table S22*. Cluster tests on the event-related difference waves.**

| Sensors | Contrast | Smallest cluster $p$ | Adjusted $p$ (six tests) | Windows defined |
| --- | --- | --- | --- | --- |
| Magnetometers | Standard - Deviant 1 | 0.0137 | 0.0408 | 1 |
| Magnetometers | Standard - Deviant 2 | 0.0272 | 0.0408 | 1 |
| Magnetometers | Deviant 1 - Deviant 2 | 0.0230 | 0.0408 | 1 |
| Gradiometers | Standard - Deviant 1 | 0.0188 | 0.0408 | 2 |
| Gradiometers | Standard - Deviant 2 | 0.1158 | 0.1390 | 0 |
| Gradiometers | Deviant 1 - Deviant 2 | 0.2035 | 0.2035 | 0 |

***Table S23*. Event-related windows.** Each window is one surviving cluster; the time range and sensors are those of the cluster.

| Window | Sensors | Contrast | Time | Sign | Sensors in cluster | Peak $t$ | Cluster $p$ |
| --- | --- | --- | --- | --- | --- | --- | --- |
| A | Magnetometers | Standard - Deviant 1 | 540–672 ms | negative | 31 | -5.04 at 564 ms | 0.0137 |
| B | Magnetometers | Standard - Deviant 2 | 648–780 ms | negative | 29 | -4.64 at 736 ms | 0.0272 |
| C | Magnetometers | Deviant 1 - Deviant 2 | 628–800 ms | negative | 29 | -4.52 at 776 ms | 0.0230 |
| D | Gradiometers | Standard - Deviant 1 | 532–668 ms | positive | 18 | +4.44 at 632 ms | 0.0413 |
| E | Gradiometers | Standard - Deviant 1 | 516–708 ms | negative | 26 | -4.03 at 628 ms | 0.0188 |

#### S6.4 Participant-level amplitudes

Each participant's amplitude in a window is the mean of their difference wave over that cluster's own sensors and samples. All five distributions were within normal bounds (Shapiro–Wilk $p$ from 0.07 to 0.97; no value beyond 3 SD), and the five participants whose averages had held surplus epochs were not displaced as a group in any window (largest difference 0.32 SD).

#### S6.5 Association with the state measures

We entered each window's amplitude in place of the individual-difference measure in the 31 tests of Section S4, and corrected all 155 terms (five windows by 31) as one family, since the windows are measurements of one response and together answer one question (Luck & Gaspelin, 2017). No term survived (smallest adjusted $p = 0.0620$). Table S24 also gives, descriptively, the result of correcting each window separately.

***Table S24*. Event-related amplitudes and the state measures.**

| Window | Uncorrected $p < .05$ | Per window: significant | Per window: smallest adjusted $p$ | 155 terms: significant | 155 terms: smallest adjusted $p$ |
| --- | --- | --- | --- | --- | --- |
| A: magnetometers, Standard - Deviant 1, 540–672 ms | 12 | 6 | 0.0124 | 0 | 0.0620 |
| B: magnetometers, Standard - Deviant 2, 648–780 ms | 2 | 0 | 0.3565 | 0 | 0.1620 |
| C: magnetometers, Deviant 1 - Deviant 2, 628–800 ms | 0 | 0 | 0.7984 | 0 | 0.3361 |
| D: gradiometers, Standard - Deviant 1, 532–668 ms | 11 | 0 | 0.0527 | 0 | 0.1317 |
| E: gradiometers, Standard - Deviant 1, 516–708 ms | 0 | 0 | 0.3133 | 0 | 0.3361 |

Corrected per window at $n = 39$, window A had six significant terms: occupancy of States 6 and 7, transitions into States 1 and 6, the lifetime of State 6 and the interval of State 7. All six were also significant for externalising behaviour, and across the 31 terms window A's $t$ values correlated $r = -0.87$ with those for externalising behaviour.

#### S6.6 Additional checks

These checks were specified after the analyses above and before they were run.

**Head position and size.** Maxfilter had transformed every recording to a common head position, so the device-to-head transforms were identical across the 39 recordings and head position needed no adjustment. Head radius, from a sphere fitted to the digitised head shape (79.4–93.2 mm), was not associated with any window's amplitude (Table S25), and adjusting the amplitudes for it left five of window A's six per-window terms significant (Table S26).

**Externalising behaviour.** No window's amplitude was associated with externalising behaviour (Table S25). With externalising behaviour regressed out of the amplitudes, window A had no significant per-window term, whereas window D, which had none before adjustment, had six (Table S26). Residualising the amplitude approximates, and is not identical to, adding externalising behaviour to every model.

***Table S25.*** **Event-related amplitudes against head radius and externalising behaviour,** $n = 39$, adjusted across the five windows.

| Window | Head radius: $r$ | $p$ | adjusted $p$ | Externalising: $r$ | $p$ | adjusted $p$ |
| --- | --- | --- | --- | --- | --- | --- |
| A: magnetometers, Standard - Deviant 1, 540–672 ms | -0.06 | 0.6935 | 0.9103 | -0.23 | 0.1172 | 0.5859 |
| B: magnetometers, Standard - Deviant 2, 648–780 ms | -0.23 | 0.1440 | 0.7199 | +0.15 | 0.3481 | 0.7067 |
| C: magnetometers, Deviant 1 - Deviant 2, 628–800 ms | -0.19 | 0.7282 | 0.9103 | -0.03 | 0.8610 | 0.8610 |
| D: gradiometers, Standard - Deviant 1, 532–668 ms | +0.11 | 0.9584 | 0.9584 | -0.07 | 0.4455 | 0.7067 |
| E: gradiometers, Standard - Deviant 1, 516–708 ms | -0.25 | 0.3116 | 0.7789 | -0.13 | 0.5653 | 0.7067 |

***Table S26.*** **Event-related amplitudes and the state measures after adjustment,** corrected per window (31 terms). Pooled across the 155 terms, no term was significant under either adjustment.

| Window | Adjusted for head radius: significant | smallest adjusted $p$ | Adjusted for externalising: significant | smallest adjusted $p$ |
| --- | --- | --- | --- | --- |
| A: magnetometers, Standard - Deviant 1, 540–672 ms | 5 | 0.0124 | 0 | 0.2263 |
| B: magnetometers, Standard - Deviant 2, 648–780 ms | 0 | 0.1116 | 0 | 0.9633 |
| C: magnetometers, Deviant 1 - Deviant 2, 628–800 ms | 0 | 0.4665 | 0 | 0.7578 |
| D: gradiometers, Standard - Deviant 1, 532–668 ms | 0 | 0.1271 | 6 | 0.0227 |
| E: gradiometers, Standard - Deviant 1, 516–708 ms | 0 | 0.4196 | 0 | 0.4507 |

### S7. Exploratory analyses: socioeconomic measures and prosocial behaviour

We examined equivalised household income, subjective socioeconomic status and the SDQ Prosocial Behaviour scale with the same models, each as its own family of 31, and report them as exploratory. Of the 39 participants, 30 had an observed household income and 32 an observed subjective status; missing values had been replaced by the sample median. Single median substitution reduces a predictor's variance, attenuates its slope and propagates no imputation uncertainty (Little & Rubin, 2019), so each socioeconomic analysis is accompanied by a complete-case analysis. Prosocial behaviour was complete for all 39.

With median imputation, one term survived correction: the interval of State 7 was shorter in children with higher subjective socioeconomic status ($t = -3.73$, adjusted $p = 0.0434$). It did not survive in the complete-case analysis (smallest adjusted $p = 0.1581$). No term survived for household income (smallest adjusted $p$: 0.0527 with imputation, 0.3342 for complete cases) or prosocial behaviour (0.6618). Ten, eight and no terms respectively reached an uncorrected $p$ below .05; restricting the two socioeconomic analyses to complete cases reduced these counts to three and four.

With median imputation, the Westfall–Young step-down $p$ fell below .05 for three terms whose Benjamini–Hochberg value did not: the interval of State 6 and the occupancy of State 7 for income (0.0228, 0.0450), and the occupancy of State 7 for subjective status (0.0287). In the complete-case analysis of subjective status, the same held for the interval of State 7 (0.0317). The two procedures control different error rates, and with 31 strongly dependent statistics the Benjamini–Hochberg adjustment is conservative at low ranks relative to a maximum statistic built from the joint null. The reported correction is Benjamini–Hochberg.

***Table S27.*** **Equivalised household income** ($n = 39$, median-imputed).

| Measure | State 1 | State 2 | State 3 | State 4 | State 5 | State 6 | State 7 |
| --- | --- | --- | --- | --- | --- | --- | --- |
| Fractional occupancy | 0.3455<br>(0.4868) | 0.0229<br>(0.1107) | 0.1481<br>(0.2700) | 0.1461<br>(0.2700) | 0.0357<br>(0.1107) | 0.0278<br>(0.1107) | 0.0068<br>(0.1054) |
| Transitions into state | 0.2103<br>(0.3259) | 0.0335<br>(0.1107) | 0.1921<br>(0.3259) | 0.1209<br>(0.2649) | 0.1045<br>(0.2492) | 0.0289<br>(0.1107) | 0.0160<br>(0.1107) |
| Interval | 0.4725<br>(0.5858) | 0.4228<br>(0.5461) | 0.3039<br>(0.4486) | 0.3627<br>(0.4888) | 0.6046<br>(0.6694) | 0.0017<br>(0.0527) | 0.0714<br>(0.1844) |
| Lifetime | 0.7962<br>(0.8447) | 0.9450<br>(0.9450) | 0.5264<br>(0.6277) | 0.5564<br>(0.6389) | 0.8174<br>(0.8447) | 0.0339<br>(0.1107) | 0.0173<br>(0.1107) |

***Table S28.*** **Entropy rate and equivalised household income.**

| Term | $t$ | Uncorrected $p$ | Adjusted $p$ | Westfall–Young step-down $p$ |
| --- | --- | --- | --- | --- |
| Entropy rate ~ equivalised household income | 1.55 | 0.1282 | 0.2649 | 0.5232 |
| Entropy rate ~ age | -1.32 | 0.2029 | 0.3259 | not in family |
| Entropy rate ~ age × equivalised household income | 1.89 | 0.0501 | 0.1412 | 0.3754 |

***Table S29.*** **Equivalised household income, complete cases** ($n = 30$).

| Measure | State 1 | State 2 | State 3 | State 4 | State 5 | State 6 | State 7 |
| --- | --- | --- | --- | --- | --- | --- | --- |
| Fractional occupancy | 0.9468<br>(0.9784) | 0.0383<br>(0.3342) | 0.5557<br>(0.9007) | 0.4918<br>(0.8967) | 0.1043<br>(0.4619) | 0.1747<br>(0.5430) | 0.0322<br>(0.3342) |
| Transitions into state | 0.7519<br>(0.9324) | 0.0647<br>(0.3342) | 0.6396<br>(0.9007) | 0.4370<br>(0.8466) | 0.1923<br>(0.5430) | 0.1872<br>(0.5430) | 0.0565<br>(0.3342) |
| Interval | 0.6973<br>(0.9007) | 0.7955<br>(0.9485) | 0.6206<br>(0.9007) | 0.6335<br>(0.9007) | 0.9859<br>(0.9859) | 0.0196<br>(0.3342) | 0.2160<br>(0.5477) |
| Lifetime | 0.8292<br>(0.9520) | 0.1927<br>(0.5430) | 0.8912<br>(0.9527) | 0.8599<br>(0.9520) | 0.5259<br>(0.9007) | 0.2297<br>(0.5477) | 0.0601<br>(0.3342) |

***Table S30.*** **Subjective socioeconomic status** ($n = 39$, median-imputed).

| Measure | State 1 | State 2 | State 3 | State 4 | State 5 | State 6 | State 7 |
| --- | --- | --- | --- | --- | --- | --- | --- |
| Fractional occupancy | 0.1230<br>(0.2383) | 0.0180<br>(0.1240) | 0.3078<br>(0.5021) | 0.0700<br>(0.1550) | 0.0414<br>(0.1550) | 0.0280<br>(0.1240) | 0.0056<br>(0.0868) |
| Transitions into state | 0.0654<br>(0.1550) | 0.0670<br>(0.1550) | 0.3434<br>(0.5322) | 0.0649<br>(0.1550) | 0.0752<br>(0.1554) | 0.0267<br>(0.1240) | 0.0698<br>(0.1550) |
| Interval | 0.5315<br>(0.6866) | 0.8140<br>(0.8412) | 0.3893<br>(0.5746) | 0.5568<br>(0.6905) | 0.6627<br>(0.7609) | 0.0135<br>(0.1240) | **0.0014**<br>**(0.0434)** |
| Lifetime | 0.7753<br>(0.8314) | 0.7777<br>(0.8314) | 0.2391<br>(0.4117) | 0.6048<br>(0.7212) | 0.5140<br>(0.6866) | 0.0205<br>(0.1240) | 0.0680<br>(0.1550) |

***Table S31.*** **Entropy rate and subjective socioeconomic status.**

| Term | $t$ | Uncorrected $p$ | Adjusted $p$ | Westfall–Young step-down $p$ |
| --- | --- | --- | --- | --- |
| Entropy rate ~ subjective socioeconomic status | -1.34 | 0.1918 | 0.3497 | 0.6970 |
| Entropy rate ~ age | -0.79 | 0.4267 | 0.6012 | not in family |
| Entropy rate ~ age × subjective socioeconomic status | -0.17 | 0.8724 | 0.8724 | 0.9969 |

***Table S32.*** **Subjective socioeconomic status, complete cases** ($n = 32$).

| Measure | State 1 | State 2 | State 3 | State 4 | State 5 | State 6 | State 7 |
| --- | --- | --- | --- | --- | --- | --- | --- |
| Fractional occupancy | 0.4536<br>(0.7560) | 0.0298<br>(0.2464) | 0.7658<br>(0.8479) | 0.2006<br>(0.4441) | 0.1154<br>(0.3855) | 0.1026<br>(0.3855) | 0.0105<br>(0.1627) |
| Transitions into state | 0.2225<br>(0.4598) | 0.0885<br>(0.3855) | 0.7574<br>(0.8479) | 0.1368<br>(0.3855) | 0.1792<br>(0.4273) | 0.0771<br>(0.3855) | 0.1256<br>(0.3855) |
| Interval | 0.4634<br>(0.7560) | 0.9914<br>(0.9914) | 0.3448<br>(0.6287) | 0.5561<br>(0.7931) | 0.6418<br>(0.8290) | 0.0318<br>(0.2464) | 0.0051<br>(0.1581) |
| Lifetime | 0.7990<br>(0.8541) | 0.7245<br>(0.8479) | 0.3075<br>(0.5957) | 0.9334<br>(0.9645) | 0.6356<br>(0.8290) | 0.1635<br>(0.4223) | 0.1215<br>(0.3855) |

***Table S33*. SDQ Prosocial Behaviour** ($n$ = 39).

| Measure | State 1 | State 2 | State 3 | State 4 | State 5 | State 6 | State 7 |
|---|---|---|---|---|---|---|---|
| Fractional occupancy | 0.1155<br>(0.6618) | 0.4370<br>(0.8426) | 0.1863<br>(0.6618) | 0.2249<br>(0.6618) | 0.5563<br>(0.9581) | 0.2989<br>(0.6618) | 0.6480<br>(0.9786) |
| Transitions into state | 0.1509<br>(0.6618) | 0.8986<br>(0.9848) | 0.1627<br>(0.6618) | 0.2842<br>(0.6618) | 0.6804<br>(0.9786) | 0.2512<br>(0.6618) | 0.2593<br>(0.6618) |
| Interval | 0.8865<br>(0.9848) | 0.7576<br>(0.9786) | 0.9646<br>(0.9848) | 0.9848<br>(0.9848) | 0.8658<br>(0.9848) | 0.4621<br>(0.8426) | 0.9234<br>(0.9848) |
| Lifetime | 0.0665<br>(0.6618) | 0.5963<br>(0.9730) | 0.1398<br>(0.6618) | 0.1395<br>(0.6618) | 0.2327<br>(0.6618) | 0.7281<br>(0.9786) | 0.7430<br>(0.9786) |

***Table S34*. Entropy rate and prosocial behaviour.**

| Term | $t$ | Uncorrected $p$ | Adjusted $p$ | Westfall–Young step-down $p$ |
|---|---|---|---|---|
| Entropy rate ~ prosocial behaviour | -0.20 | 0.8439 | 0.9848 | 0.9997 |
| Entropy rate ~ age | -0.98 | 0.3297 | 0.6813 | not in family |
| Entropy rate ~ age × prosocial behaviour | 1.46 | 0.1406 | 0.6618 | 0.8089 |

#### S8. Software and reproducibility

All hidden Markov models were fitted in MATLAB R2023b with the HMM-MAR toolbox. Statistical analyses used Python 3.11 with statsmodels, scipy, pandas and numpy; the event-related cluster tests used MNE-Python 1.13.2; figures used matplotlib and nilearn (Abraham et al., 2014), with state maps projected onto the fsaverage surface (Fischl et al., 1999). Permutation analyses use fixed random seeds and reproduce exactly. The per-participant transition matrices were validated by recomputing, from the posterior joint state probabilities, those of an earlier 40-participant fit for which an independent export existed (maximum absolute difference $5.0 \times 10^{-6}$); switching rates computed from the Viterbi path reproduced an independent implementation to $5.0 \times 10^{-7}$.

The analysis code is available at https://github.com/jai-matharu/HMM-Oddball-Dynamics/
